# Evolutionary diversity of mutually exclusive coding architectures in animal genomes

**DOI:** 10.64898/2026.12.04.771524

**Authors:** Kevin M. Moran, Ashton J. Pooley, Michael D. Valentine, Jeffrey H. Skevington, Christoph Mayer, Robert F. Mitchell, Duane D. McKenna

## Abstract

Mutually exclusive coding architectures allow a single locus to diversify one region of a protein while conserving the rest^1,2^. Their evolution across animals is poorly understood because genome annotations and exon-level methods do not fully reconstruct arrays of alternative coding modules^3–9^. Here we introduce SAPPHYRE, which places genome sequence in reference protein coordinates before inferring gene structure, recognizing modules by the protein region they encode, not their exon boundaries, without transcript data. Across 450 beetle, 306 arthropod and 122 vertebrate genomes, SAPPHYRE recovered the known arrays of *Dscam1*^1^, Na^+^/K^+^-ATPase α^10^ and the clustered protocadherins^2^ and found candidate modules in every genome, in arrays of up to 191 modules. In at least 4–20% of loci with modules, modules for the same protein region differed in exon number, which methods assuming single-exon alternatives cannot represent; *Dscam1* alone carried 66 multi-exon modules in 32 arthropod genomes, with RNA support in six springtails and four insects. In Na^+^/K^+^-ATPase α, a previously undescribed transcript-supported module pair is absent from Holometabola, coinciding with the loss of both flanking introns. Arrays in clustered protocadherins, beetle chemoreceptors and arthropod Dscam-family genes arose independently, with more than 200 origins inferred for beetle gustatory receptor arrays alone, yet exhibited similar patterns of evolution: orthologous arrays kept anchoring modules at the same ends, recent duplicates were neighbors three to nine times more often than expected, and anchors were almost never recently duplicated. δ-like anchoring exons point to three ancestral clustered protocadherin subclusters rather than seven^11,12^. Mutually exclusive coding modules can change exon structure while keeping their protein position, and conserved anchors bound local duplication and loss.

---

In a mutually exclusive coding architecture, one locus contains one or more arrays of alternative coding modules, each module being the exon or exons that encode one version of a protein region, and each transcript joins one module from each array to the constitutive exons shared by all transcripts (Fig. 1a). In *Drosophila melanogaster*, the axon-guidance receptor *Dscam1* uses four internal arrays to generate tens of thousands of potential protein isoforms through mutually exclusive splicing^1^. The clustered protocadherins of jawed vertebrates use a related arrangement at the 5′ end of the locus, in which promoter choice determines which of a series of variable first exons is spliced to the constitutive exons shared within the α and γ subclusters^2,13^. Outside a few model genes, it is largely unknown how these architectures are organized and how they have been gained, lost and restructured across animals.

**Fig. 1.**
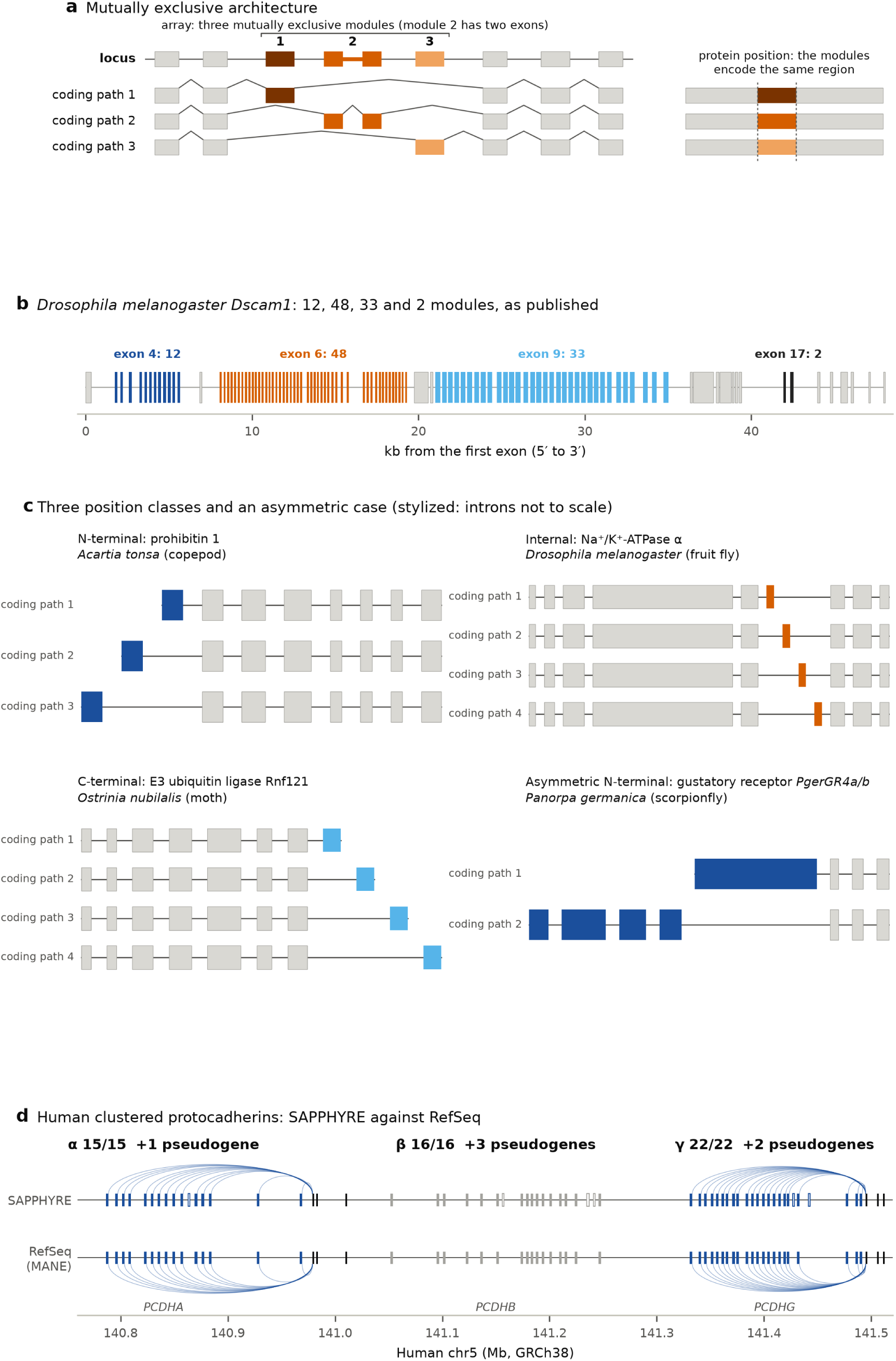
Reconstruction of mutually exclusive coding architectures. **a**, A schematic locus with an array of three modules at one internal position. Modules 1 and 3 each comprise one exon; module 2 comprises two. Each illustrated coding path uses one module, and the modules encode the same protein region, that is, they occupy the same protein position. Pale gray marks constitutive exons. **b**, *Drosophila melanogaster Dscam1*, with 12, 48, 33 and 2 modules in the exon 4, 6, 9 and 17 arrays, respectively^1^. Colors distinguish the four arrays; pale gray marks other exons. Coordinates run in transcriptional orientation from the first exon. **c**, Representative loci illustrating three position classes and an asymmetric architecture: N-terminal, prohibitin 1 in *Acartia tonsa*; internal, Na^+^/K^+^-ATPase α in *Drosophila melanogaster*, drawn over the span shared by all coding paths; C-terminal, Rnf121 in *Ostrinia nubilalis*; and asymmetric N-terminal, the gustatory receptor locus *PgerGR4* in *Panorpa germanica*, where one N-terminal module (*GR4a*) is a single exon and the other (*GR4b*) comprises four exons. Rectangles represent exons and connecting lines represent introns; intron lengths are not to scale. Dark blue, vermilion and light blue mark N-terminal, internal and C-terminal modules, respectively. Pale gray marks the remaining exons in each reconstructed coding path. **d**, Human clustered protocadherin loci reconstructed by SAPPHYRE and annotated by RefSeq MANE Select on GRCh38. SAPPHYRE recovers 15/15 α variable first exons, 16/16 standalone β genes and 22/22 γ variable first exons. Blue marks α and γ variable exons, which are spliced to the shared constitutive exons (black); arcs join each variable exon to the first constitutive exon, above the track for SAPPHYRE and below it for RefSeq; gray marks the standalone β genes. Open bars mark additional units classified as pseudogenic by SAPPHYRE, with counts above each subcluster.

The obstacle is not a lack of genomes but the way they are annotated. Gene predictors combine sequence features, protein homology and expression evidence to infer exon–intron structures^3,5,6^, and they represent each locus as one or a few transcript models. When a predictor represents a locus with a single coding sequence, it may select only one module or join alternatives into a coding sequence that cannot arise through mutually exclusive splicing, and in tandem gene families such as insect chemoreceptors (odorant and gustatory receptors) it can merge neighboring copies or miss them. Neural predictors such as Helixer, Tiberius, ANNEVO and Carbon-A now annotate genomes at scale, but each reconstructs a single gene model per locus^4,7,14,15^. Protein-to-genome aligners map individual protein queries onto genome sequence but do not resolve whether overlapping matches are alternative modules of one gene or separate genes^16,17^. Transcript annotations may represent only a subset of possible coding-module combinations. Assembled genome sequences can preserve modules whose transcripts have not been observed. Methods designed for mutually exclusive exons have enabled comparative surveys^8,9,18,19^, but they generally assume that alternatives are single exons of similar length, an assumption that does not hold for the human transcription factor *CUX1*, in which one alternative spans two exons and the other contains its own cluster of mutually exclusive exons^19^.

SAPPHYRE organizes homologous sequence in protein coordinates before inferring gene structure. It first aligns sequence from assembled genomes to reference protein families and places all of it in the coordinates of a reference protein alignment, so that exons encoding the same protein region overlap even when they differ in genomic location or exon structure. Only then does it separate neighboring gene copies and assemble the constitutive exons and module arrays of each, using genomic order, shared constitutive exons and whether exons can be spliced together in frame. No transcripts or complete genome annotations are needed. Because the modules are predicted from genome sequence, they are candidates whose exclusive use can be tested where transcript evidence is available. We evaluated SAPPHYRE against established architectures, NCBI RefSeq annotations and Carbon-A predictions, and then used it to compare the positions, exon structures and taxonomic distributions of mutually exclusive coding modules in 450 beetle genomes, 306 genomes sampled across arthropods (25 of them beetles) and 122 vertebrate genomes.

We examined three kinds of loci. Loci with well-characterized mutually exclusive coding architectures (*Dscam1*, Na^+^/K^+^-ATPase α and the clustered protocadherins) were used to test whether SAPPHYRE reconstructs known arrays correctly and then to follow how these arrays have changed during evolution. Large tandem gene families, namely odorant and gustatory receptors in beetles and cytochrome P450s in beetles and across arthropods, combine many neighboring copies with arrays of alternative N-terminal or C-terminal modules and are among the most difficult genes to annotate. Conserved single-copy orthologs from OrthoDB provided a uniform background for estimating how common these architectures are in 306 arthropod and 122 vertebrate genomes. Turnover within single arrays has been described for *Dscam1*^20^, chelicerate sDscam genes^21^ and the clustered protocadherins^22^, but whether independently evolved arrays share rules of growth and loss has not been tested. Arrays in the clustered protocadherins, beetle chemoreceptors and Dscam-family genes arose independently, so comparing them allows such a test.

## SAPPHYRE recovers known architectures and separates tandem copies

We first tested SAPPHYRE on the best-characterized mutually exclusive loci, where any error in assigning exons to modules would be evident. In *D. melanogaster*, using the genome assembly and a *Dscam1* reference protein panel alone, SAPPHYRE reconstructed *Dscam1* as a single gene copy with arrays of 12, 48, 33 and 2 modules at exons 4, 6, 9 and 17, as annotated^1^ (Fig. 1b). It recovered all four modules of the internal array of Na^+^/K^+^-ATPase α (exons 6a–6d^10^; Fig. 1c), whose homologous sequences are recognizable across arthropods^23^, and identified the array in 282 of 305 arthropod genomes; in the other 23, including six mites and six copepods, the gene had a single exon at this position. In the human genome, SAPPHYRE recovered 15 α and 22 γ variable first exons and 16 standalone β genes of the clustered protocadherins, matching the annotated numbers (Fig. 1d).

We compared SAPPHYRE with Carbon-A^7^ in 216 beetle genomes for odorant and gustatory receptors, whose expansions underlie much of insect chemical ecology^24^, and for cytochrome P450s. Counting only copies that SAPPHYRE classified as intact, without frameshifts or premature stop codons, Carbon-A models overlapped 99.3% of 28,050 P450 copies, 61.8% of 30,942 odorant receptor copies and 21.3% of 31,342 gustatory receptor copies, and matched the complete coding sequence for 55.8%, 12.9% and 5.9%, respectively (Fig. 2a). Carbon-A overlapped a smaller share of gustatory than of odorant receptor copies in every beetle family with at least three genomes (Extended Data Fig. 1). It predicted only 278 odorant receptor and 194 gustatory receptor models where SAPPHYRE found no copy, equivalent to 0.9% and 0.6% of the SAPPHYRE totals. By contrast, 38.2% of odorant receptor and 78.7% of gustatory receptor copies found by SAPPHYRE had no overlapping Carbon-A model.

**Fig. 2.**
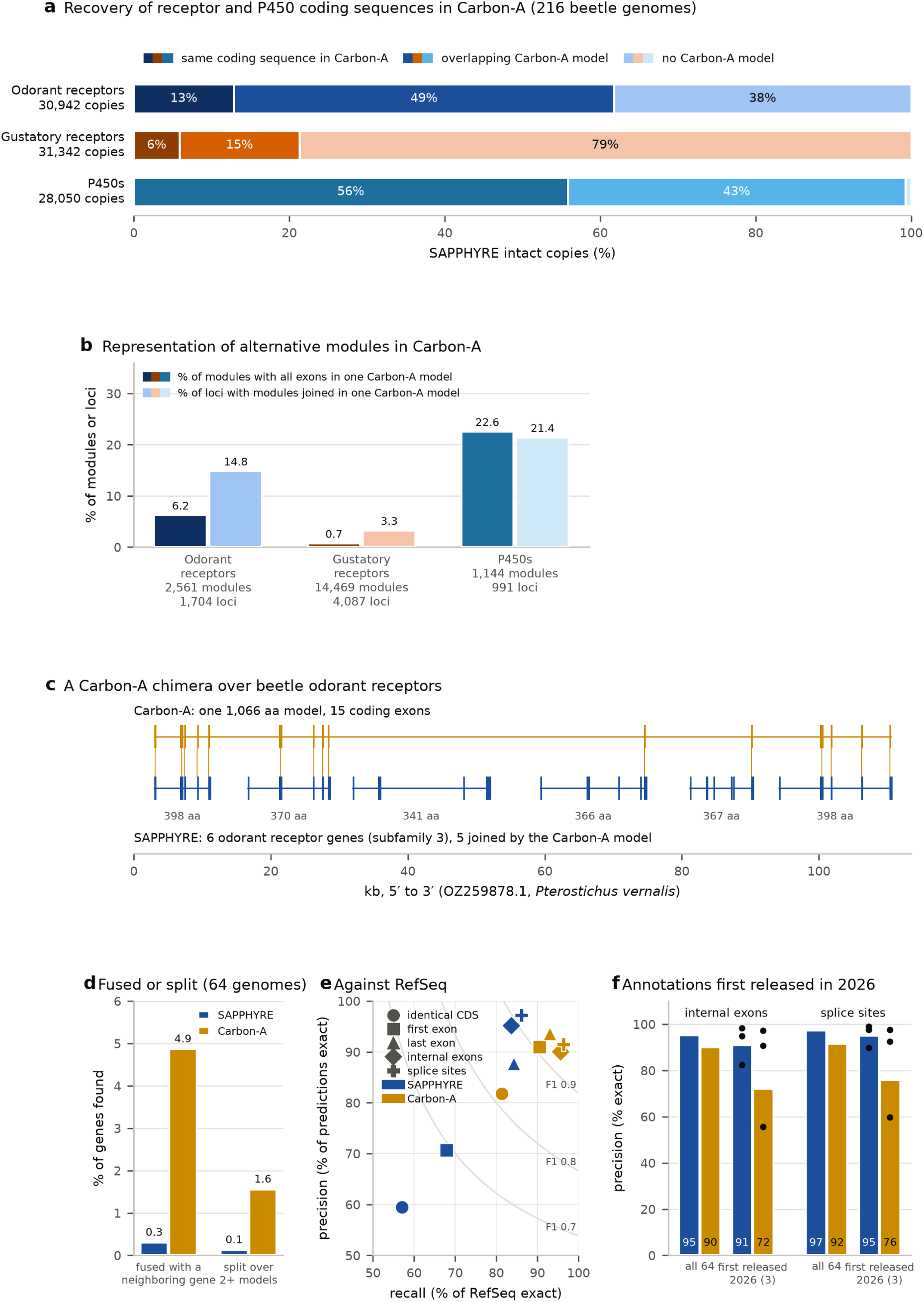
Gene recovery, representation of modules and exon accuracy. **a**, Intact copies predicted by SAPPHYRE in 216 beetle genomes, classified by their representation in Carbon-A: identical coding sequence, an overlapping model with a different coding sequence, or no overlapping model. Percentages use the SAPPHYRE copy counts shown beside each family. **b**, Dark bars show the percentage of modules whose exons are all exact in one Carbon-A model; light bars show the percentage of loci with modules at which one Carbon-A model joins mutually exclusive modules. Denominators: odorant receptors, 2,561 modules and 1,704 loci; gustatory receptors, 14,469 modules and 4,087 loci; P450s, 1,144 modules and 991 loci. **c**, A Carbon-A model spanning five of six SAPPHYRE odorant receptor genes in *Pterostichus vernalis*. Amber lines connect the 15 coding exons of the 1,066-amino-acid Carbon-A model to overlapping SAPPHYRE exons. Coordinates are shown in transcriptional orientation on OZ259878.1. **d**, Percentage of recovered conserved single-copy orthologs fused with a neighboring RefSeq gene or split across at least two models, in 64 arthropod genomes. **e**, Precision and recall against RefSeq for identical coding sequences, first exons, last exons, internal exons and splice sites in the same 64 genomes. Exons are exact only when both coding boundaries match; curves show constant F1 scores. **f**, Internal-exon and splice-site precision across all 64 genomes and the subset of three whose RefSeq annotations were first released in 2026. Bars show pooled precision; black points show individual-genome values for the three-genome subset. Blue denotes SAPPHYRE and ochre Carbon-A in panels d, e and f.

Where Carbon-A modeled these copies, two recurrent discrepancies were apparent relative to SAPPHYRE’s reconstructed gene structures. Mutually exclusive modules were joined into a single coding sequence, and neighboring copies were fused into a single model. Of the loci at which SAPPHYRE found candidate modules, Carbon-A joined two or more modules into one coding sequence at 14.8% of odorant receptor, 3.3% of gustatory receptor and 21.4% of P450 loci (Fig. 2b). These loci include those that Carbon-A did not model, which partly explains the low gustatory receptor value. For 16.7% of odorant receptor copies, the Carbon-A model also spanned at least one neighboring copy, compared with 0.6–2.4% of P450 copies across the four P450 clans; one 1,066-amino-acid model spanned five of six adjacent odorant receptor genes in the ground beetle *Pterostichus vernalis* (Fig. 2c).

Because SAPPHYRE reports frameshifts and premature stop codons as they occur in the assembly, it identifies pseudogenic copies, which in most genomes were more frequent in gene families than in conserved single-copy orthologs (Extended Data Fig. 2a,b; Supplementary Note 1). In 204 genomes with RefSeq annotations, 72% of the 14,318 copies it called pseudogenic coincided with a RefSeq pseudogene or with a RefSeq model whose protein had been modified to remove a frameshift or premature stop codon, compared with 0.8% of intact copies (Extended Data Fig. 2c,d). Because each coding path is assessed separately, a single module can be disabled within an otherwise intact gene; this occurred in 66% of protocadherin arrays, 14% of beetle gustatory receptor arrays and 7% of arrays in Dscam-family genes (*Dscam1* and its paralogs), compared with under 1% of conserved single-copy ortholog loci with modules (Extended Data Fig. 2e–g).

Because these families lack complete reference annotations in most genomes, we measured accuracy on conserved single-copy orthologs (arthropoda_odb12^25^) against RefSeq. In 80 chromosome-level, RefSeq-annotated arthropod genomes excluded from parameter tuning, 97.1% of predicted splice sites matched RefSeq exactly, and 95.1% of predicted internal coding exons matched RefSeq at both boundaries (per-genome median 95.7%). Accuracy was lower at gene termini: 80.3% of first and last exons matched RefSeq exactly, and 58.9% of reconstructed coding sequences matched from start to stop. Most mismatches arose because the terminal exon was not recovered, reflecting the lower sensitivity of profile alignment near the ends of the protein model and the shorter, more variable length of terminal exons (Supplementary Note 2). Splice-site and internal-exon accuracy differed little between species that contributed proteins to the reference panel and species that did not. First and last exons and complete coding sequences matched RefSeq less often when neither the species nor its genus was represented (Extended Data Fig. 3). In 64 genomes with Carbon-A predictions (109,705 orthologs), SAPPHYRE had higher precision than Carbon-A, meaning that a larger share of its predictions matched RefSeq, at internal exons (95.2% versus 90.0%) and splice sites (97.2% versus 91.5%), and joined or split far fewer genes (0.3% and 0.1% versus 4.9% and 1.6%). Carbon-A had higher recall, recovering more genes (99.4% versus 96.0%) and more RefSeq internal exons (95.6% versus 83.4%), and was more accurate at first exons and complete coding sequences by F1, the harmonic mean of precision and recall (90.8% versus 69.2% and 81.6% versus 58.2%; Fig. 2d–f). Carbon-A was trained on a RefSeq snapshot that excluded genomes added from 2026 onward^7^. Sixty-one of the 64 benchmark sets predate 2026 and may have been in that snapshot; in the three first released in 2026, internal-exon precision was 91.0% for SAPPHYRE and 72.0% for Carbon-A (Fig. 2f). The two methods have complementary strengths.

## Modules at one protein position can differ in exon number

Methods designed to detect mutually exclusive exons assume that each alternative is a single exon of similar length^8,9^. Because SAPPHYRE matches modules by the protein region they encode rather than by their exon boundaries, it can test this assumption. At the gustatory receptor locus *PgerGR4* of the scorpionfly *Panorpa germanica*^24^, one module (*GR4a*) consists of a single 987-bp exon, and the other (*GR4b*) contains four exons that encode the same protein region (Fig. 1c). SAPPHYRE classifies an array as asymmetric when its modules encode the same protein region with different numbers of exons. Counting intact modules only, and gaps of at least 40 nt as introns, asymmetric arrays occurred in 20% of gustatory receptor loci with candidate modules (1,484 of 7,564), 14% of Dscam-family loci (222 of 1,607), 10% of arthropod and 14% of vertebrate conserved single-copy ortholog loci (551 of 5,639 and 800 of 5,656), and 4% of Na^+^/K^+^-ATPase α loci (14 of 313; Fig. 3a). With a 50-nt minimum, 19% of gustatory receptor loci were asymmetric, and the other shares were unchanged (Methods). These shares are conservative and likely underestimates. They leave out paths with a frameshift or premature stop codon, and many such frameshifts are likely sequencing or assembly errors: RefSeq had repaired the frameshift in 63% of conserved single-copy ortholog copies whose only lesion SAPPHYRE recorded was a frameshift (5,776 of 9,192 in 204 genomes; Methods). Counting all paths, 29% of gustatory receptor and 18% of Dscam-family loci were asymmetric. When modules were assigned to gene copies more strictly, excluding exons that could belong to a neighboring paralog (Methods), 10% of arthropod and 15% of vertebrate conserved single-copy ortholog loci, 17% of gustatory receptor loci and 14% of Dscam-family loci remained asymmetric.

**Fig. 3.**
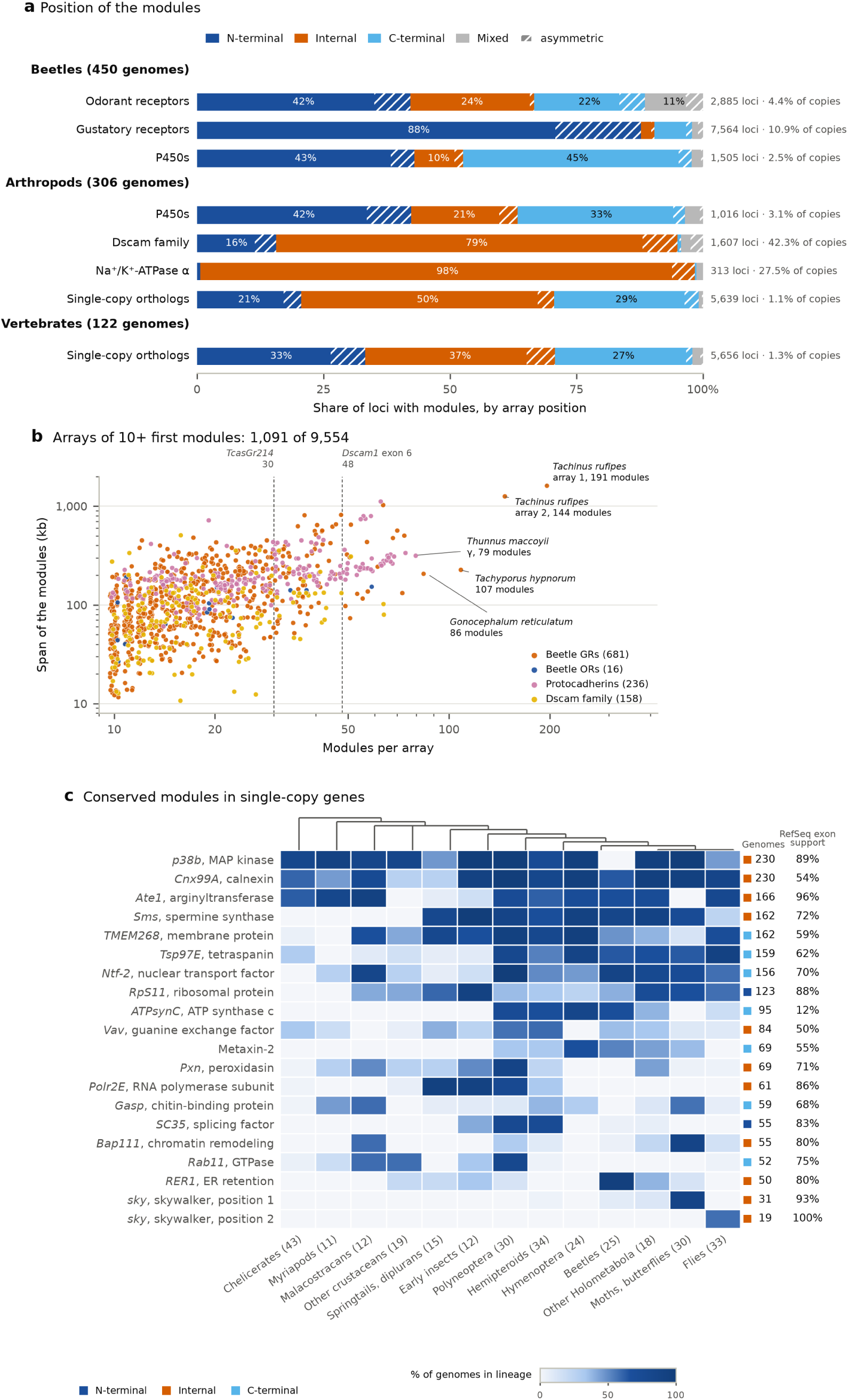
Diversity, scale and conservation of mutually exclusive coding architecture. **a**, Position of the modules by family in 450 beetle, 306 arthropod and 122 vertebrate genomes; colors indicate position classes; hatching marks asymmetric loci, whose intact modules differ in exon number (introns of at least 40 nt). Each bar is normalized to the number of loci with modules in that family and dataset. Labels at right give the number of such loci and their percentage of all gene copies. **b**, Of the 9,554 arrays of alternative N-terminal modules in 759 of the 853 genomes, the 1,091 with at least 10 modules: genomic span of the modules against their number, with both axes on logarithmic scales. Each point represents an array; colors identify gene families and legend counts give the numbers plotted. Dashed lines, reference sizes: *TcasGr214* of *Tribolium castaneum* as published (30 alternative 5′ exons, six pseudogenic)^43^ and the internal exon 6 array of *Drosophila melanogaster Dscam1* (48 modules)^1^. Labeled arrays: *Tachinus rufipes* GCA_963932245.1, scaffold OZ010744.1, array 1 at 14.4–16.0 Mb and array 2 at 4.9–6.1 Mb; *Tachyporus hypnorum* GCA_965783885.1; *Gonocephalum reticulatum* GCA_059058725.2; *Thunnus maccoyii* GCF_910596095.1, protocadherin γ. **c**, Families were selected for candidate modules in at least 50 of 306 genomes across all positions, and are named from their best *Drosophila* RefSeq match, or the *Apis* match for TMEM268, which has no *Drosophila* member. Each row shows the most frequent alignment position within a family; skywalker has two rows representing distinct positions. Cells, percentage of each lineage’s genomes with modules at that position, with genome counts in parentheses; squares, position class of the commonest module; Genomes, genomes with modules at that position; RefSeq exon support, percentage of those genomes with a RefSeq annotation in which at least two modules at that position are coding exons of the copy’s RefSeq gene, each exon at least 80% covered by its coding sequence. The cladogram shows relationships among lineages, not to scale.

The protein position of the modules also differed among gene families (Fig. 3a). Internal modules were the most common class in Dscam-family genes (79% of loci with modules), Na^+^/K^+^-ATPase α (98%) and conserved single-copy orthologs (50% in arthropods and 37% in vertebrates), and N-terminal modules in beetle gustatory receptors (88%). In P450s, N-terminal and C-terminal modules were both common (43% and 45% of loci with modules in beetles, 42% and 33% across arthropods).

## *Dscam1* arrays vary in size and exon structure across Pancrustacea

*Dscam1* is the best-known example of mutually exclusive splicing, and its arrays are usually described from *Drosophila*. SAPPHYRE reconstructed a *Dscam1* locus in 251 of 306 arthropod genomes (Methods), all of them pancrustaceans; the only pancrustacean genome without one was the scaffold-level assembly of the dipluran *Campodea plusiochaeta*. No corresponding arrays were recovered from the 54 chelicerate and myriapod genomes, consistent with an origin of hypervariable *Dscam1* in Pancrustacea^26^ (Fig. 4a). The arrays occupied conserved protein positions but differed considerably in size: the exon 6 array contained 81 modules in the shrimp *Penaeus chinensis*, 28 in the beetle *Tribolium castaneum* and 19 in the springtail *Folsomia candida* (Fig. 4b), within the range of 12 to 102 reported across 178 pancrustaceans^27^. In 75 genomes with RefSeq annotations of the locus, SAPPHYRE recovered 87–95% of the annotated variable exons in each array and identified two to four times as many modules as RefSeq at exons 4, 6 and 9.

**Fig. 4.**
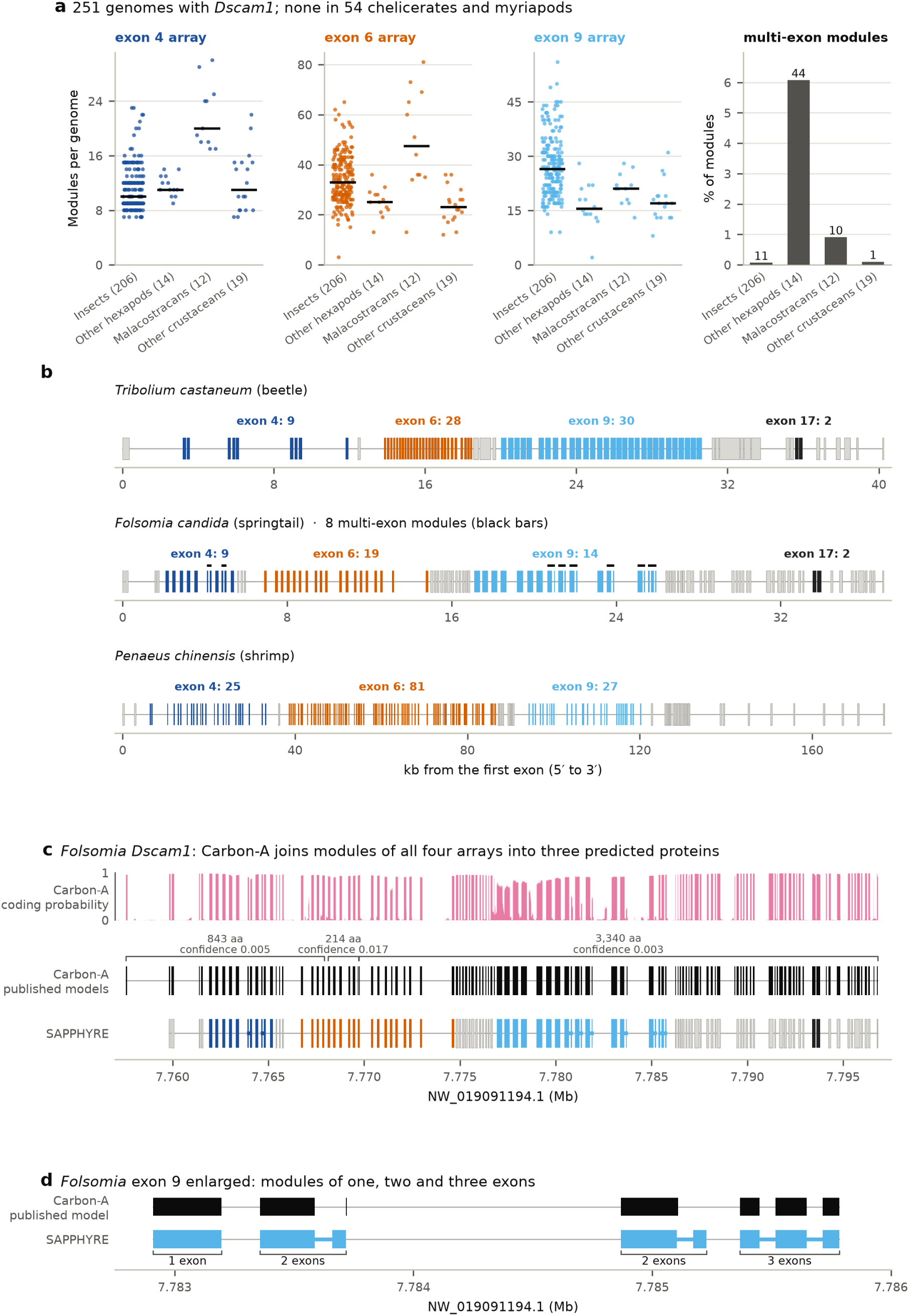
*Dscam1* array composition and multi-exon modules across Pancrustacea. **a**, Numbers of modules per genome in the exon 4, 6 and 9 arrays, grouped by lineage. Each point represents a genome; horizontal black lines mark medians and parentheses give genome counts. The right-hand plot shows the percentage of modules comprising multiple exons within each lineage; numbers above bars give counts, totaling 66. Multi-exon modules are SAPPHYRE candidates. **b**, Locus structures in *Tribolium castaneum*, *Folsomia candida* and *Penaeus chinensis*, plotted at genomic scale in the 5′ to 3′ direction. Colors distinguish the four arrays; pale gray marks other exons. Black bars group exons belonging to one multi-exon module, with internal introns of at least 40 nt. *Folsomia* has eight such modules: seven with two exons and one with three. **c**, *Folsomia Dscam1*: Carbon-A coding probabilities from a local run, three published Carbon-A models and the SAPPHYRE reconstruction. Brackets mark the Carbon-A models, of 843, 214 and 3,340 amino acids, with confidence scores of 0.005, 0.017 and 0.003, respectively. **d**, Enlargement of part of the exon 9 array beneath the 3,340-amino-acid Carbon-A model. Brackets below the SAPPHYRE track delimit individual modules comprising one, two, two and three exons. Panels c and d use genomic coordinates on NW_019091194.1.

Although module positions were conserved, the exon organization of individual modules varied among lineages. Each module in the four *D. melanogaster* arrays is a single exon, but SAPPHYRE identified 66 multi-exon modules in 32 arthropod genomes, all in arrays that also contained single-exon modules, making these arrays asymmetric (Fig. 4a). Fifty-three lay at the position corresponding to exon 9, and 44 occurred in springtails. Their internal introns were short (median 102 bp; Extended Data Fig. 4a), within the size range usually spliced by intron definition^28^. The introns flanking the arrays spanned several kilobases. These multi-exon modules are SAPPHYRE candidates. RNA-seq reads spanned every internal intron of 21 of the 30 multi-exon modules in the eight springtail species with available reads, in all three sampled springtail orders and at both exon 9 and exon 4 (Extended Data Fig. 4b,c; Supplementary Table 1). In nine insects, uniquely mapped reads spanned the internal intron of 4 of 10 multi-exon modules, in three flies and a moth, by one or two reads each; in the sand fly *Lutzomyia longipalpis*, a single long read covered the module from the upstream to the downstream constitutive exon (Extended Data Fig. 4b; Supplementary Table 1). Judged by intron length, multi-exon modules in mutually exclusive arrays may use either splicing mode, and a single array may combine both: RNA-supported internal introns of 796 nt in *Lutzomyia* and 1,284 nt in *Bibio marci* are long enough to be expected to splice by exon definition^28,29^, and the *Ceratophysella* exon 4 array holds a 405-nt internal intron alongside others of 70–136 nt. RNA data neither supported nor excluded the internal introns of malacostracan multi-exon modules (Supplementary Table 1).

In *Folsomia candida*, SAPPHYRE reconstructed *Dscam1* as a single gene copy with 9, 19, 14 and 2 modules at the four positions, eight of them multi-exon (Fig. 4b). RNA-seq supported all eight: short reads spanned each of their internal introns, and single Nanopore reads covered each module from its entry to its exit splice junction. Of all 44 modules, 43 had short-read support at every junction or a full-length Nanopore read (Supplementary Table 1). The RefSeq annotation (LOC110843338, annotated as “Dscam2-like”), which was informed by RNA-seq, matched 36 modules exactly at every exon boundary and contained coding segments for seven of the eight multi-exon modules; the eighth was recovered only by SAPPHYRE. SAPPHYRE matched all other RefSeq array exons except at two exon boundaries, but did not recover seven short constitutive exons (9–79 nt) outside the arrays. The 50 RefSeq transcript models represent a small fraction of the 4,788 possible combinations of these arrays. Modules at homologous positions in *Dscam1* can differ in the number and arrangement of their exons, and this variation is not apparent from comparisons restricted to single-exon modules. We found no published description of collembolan *Dscam1* arrays or of multi-exon *Dscam1* modules^26,27^.

The same locus shows how difficult it is to represent such coding architectures with gene predictions that report a single coding sequence. Carbon-A divided *Folsomia Dscam1* among three predicted genes. These contained 29 of the 44 modules exactly and partly overlapped 12 of the remaining 15, so most of the coding sequence was detected, but they joined consecutive modules of the same array into single coding sequences, which mutually exclusive splicing cannot produce (Fig. 4c,d). All three models fell below the confidence threshold that Carbon-A’s authors recommend for filtering^7^. Chelicerates, which lack hypervariable *Dscam1*, instead carry shortened Dscam genes (sDscam) with arrays of alternative 5′ modules^21,30^. SAPPHYRE recovered these arrays in 37 of 39 arachnid genomes and in both sampled horseshoe crabs (examples in Extended Data Fig. 5), but in the examples examined it did not recover the short leader exons reported for some sDscam modules, so those modules remained incomplete. Neither sea spider genome (Pycnogonida) carried such arrays, although both have many mDscam-type genes^21^, so the arrays may have arisen after sea spiders, the sister group of the other chelicerates^31^, diverged. Centipedes carry a second kind of shortened Dscam gene, for which we found no previous description. In *Lithobius variegatus*, *L. stygius*, *Scolopendra cretica* and *Dicellophilus carniolensis*, 53 Dscam-family copies lacked the first four immunoglobulin domains and began at Ig5, and 51 of them carried an array of four or five modules at Ig7. Ig7 is also where the other myriapod Dscam-family genes carry their modules (379 of 386 loci with modules), as in the centipede *Strigamia maritima*^32^. For 41 of the 53, no exon resembling Ig1–4 lay within 150 kb. One group of 24 such copies contains both *Lithobius* species, so this class predates their divergence.

## A previously undescribed alternative in Na^+^/K^+^-ATPase α

Na^+^/K^+^-ATPase α is the catalytic subunit of a highly conserved ion pump whose structure and function have been studied for decades. Besides the established M6–M7 array (exons 6a–6d in *D. melanogaster*), SAPPHYRE recovered a second candidate mutually exclusive array, which we designate site A and for which we found no previous description: two 114-bp modules encoding residues 123–160 of mature pig (*Sus scrofa*) α1 (Fig. 5). The pair occurred in 50 of 76 genomes of insects without complete metamorphosis (non-holometabolan insects), in centipedes, both scored diplurans, the proturan *Sinentomon* sp. and about half of the malacostracan genomes. It was absent from all 130 genomes of Holometabola, the insects with complete metamorphosis, and from the sampled chelicerates, millipedes, springtails, branchiopods, copepods, barnacles, ostracods and pentastomids. RefSeq annotations already contain the pair, as unlabeled isoforms of the gene. In eight of the ten genomes with a RefSeq model of the gene, separate transcripts carry one module or the other, and none carries both; in five, RefSeq records RNA-seq support for transcripts with either module, with reads spanning every intron in two hemipterans, a damselfly and a mantis shrimp, and long reads in a crayfish (Supplementary Table 1).

**Fig. 5.**
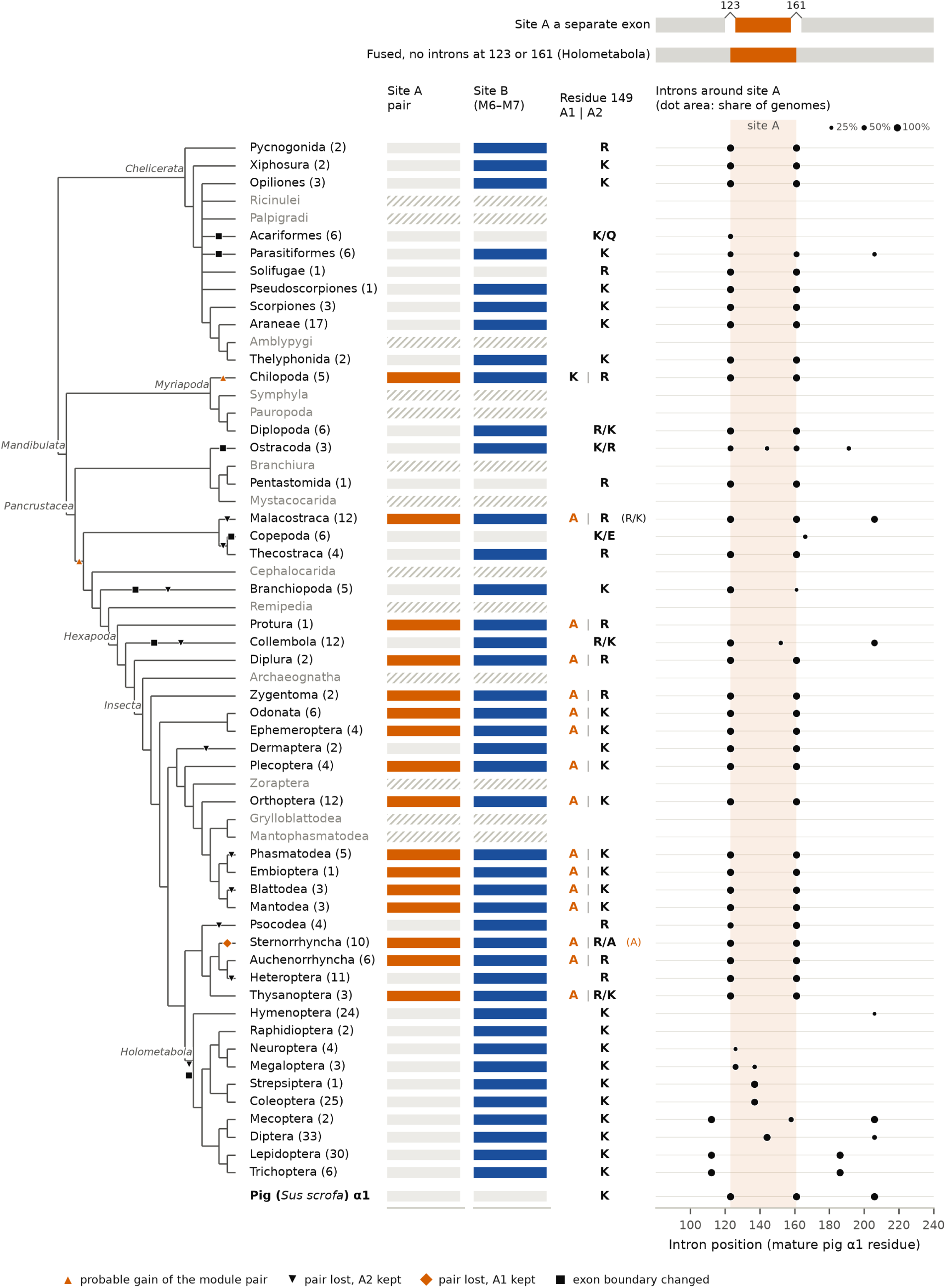
Distribution and exon structure of the Na^+^/K^+^-ATPase α site A pair. Cladogram of 306 arthropod genomes (305 of the arthropod set and the proturan *Sinentomon* sp.; Methods) grouped into 46 sampled lineages; parentheses give genome counts. Filled vermilion and dark blue rectangles indicate the site A module pair and the site B (M6–M7) array, respectively, in at least one genome of a lineage. Pale gray indicates none detected; hatching indicates that no genome was sampled. The residue column reports residue 149 of mature pig (*Sus scrofa*) α1; positions are on pig α1, shown in the bottom row. A1 and A2 denote the two site A modules in transcriptional order, separated by a vertical bar. A slash separates the two most common residues when neither reaches 75%; parentheses give residues in genomes lacking the pair within a lineage that contains it. Alanine is vermilion. Dots show intron positions on mature pig α1 for each genome’s main gene model; dot area represents the fraction of sampled genomes in the lineage with an intron at that position. Shading marks site A. Symbols on the cladogram indicate probable gains of the module pair (vermilion triangles), loss of A1 with A2 retained (downward triangles), loss of A2 with A1 retained (vermilion diamonds), and changes in exon boundaries (black squares). The schematic above illustrates site A bounded by introns before residues 123 and 161 and its fusion with flanking sequence in Holometabola. Protura: modules recovered by SAPPHYRE, gene split across several contigs of a fragmented assembly.

The flanking introns show how this region evolved. In chelicerates other than mites and ticks, millipedes, centipedes, malacostracans, barnacles and all sampled orders of non-holometabolan insects, site A was a discrete exon bounded by introns before residues 123 and 161, whether or not a module pair was present. The exon predates the diversification of arthropods. Paired modules were detected only within Mandibulata (myriapods, crustaceans and hexapods). In most lineages with both modules, the upstream module (A1) carried alanine at residue 149 and the downstream module (A2) lysine or arginine; in two genomes of Sternorrhyncha (aphids and their relatives) A2 also carried alanine, and the centipede pair lacks alanine at this residue. One plausible reconstruction has the pair arising in the common ancestor of malacostracans and hexapods, which share the alanine-bearing module, followed by losses in several descendant lineages, and arising independently in centipedes. The two modules are approximately 84% identical and group by lineage rather than by module in a maximum-likelihood tree, which leaves the number and timing of origins unresolved.

In Holometabola, none of the 130 genomes retained either flanking intron, and introns within the corresponding coding region lay at positions that differed among orders (Fig. 5). This is consistent with fusion of the ancestral site A exon with adjacent coding sequence near the origin of Holometabola, which leaves no splice boundaries at which site A could be exchanged as a module. Other lineages lacked the pair but retained the ancestral exon boundaries, indicating that loss of the module pair and fusion of the exon are distinct evolutionary changes. Genomes with a single site A exon, including all 130 holometabolan genomes, predominantly carried lysine or arginine at residue 149, which suggests that A2 is closer to the ancestral state.

## SAPPHYRE traces protocadherin subcluster evolution across jawed vertebrates

To test whether the approach extends beyond arthropods, we reconstructed the clustered protocadherins in the 119 jawed vertebrates among the 122 vertebrate genomes (Fig. 6a); SAPPHYRE found none in the three jawless fishes, which lack them^33^. Lobe-finned fishes and tetrapods carry the α, β and γ subclusters and, except in mammals, the δ subcluster; cartilaginous fishes carry δ, ε, μ and ν; and ray-finned fishes carry α and γ, with δ in teleosts^11^. In the α and γ subclusters, each variable first exon has its own promoter, and promoter choice determines which variable exon is spliced to the constitutive exons shared by all transcripts of the subcluster^13^; the β subcluster consists of single-exon genes^2,34^. In 71 of the 73 genomes of lobe-finned fishes and tetrapods (the axolotl, whose α array SAPPHYRE did not join to its constitutive exons, and a corvid whose α and γ constitutive exons lay on different scaffolds were not scored), SAPPHYRE assigned 99.5% of 4,061 variable exons to the subcluster expected from their position in the cluster. The cluster was duplicated in teleosts and in sturgeons and paddlefish, salmon carried four clusters, and *Xenopus laevis* carried the whole set twice.

**Fig. 6.**
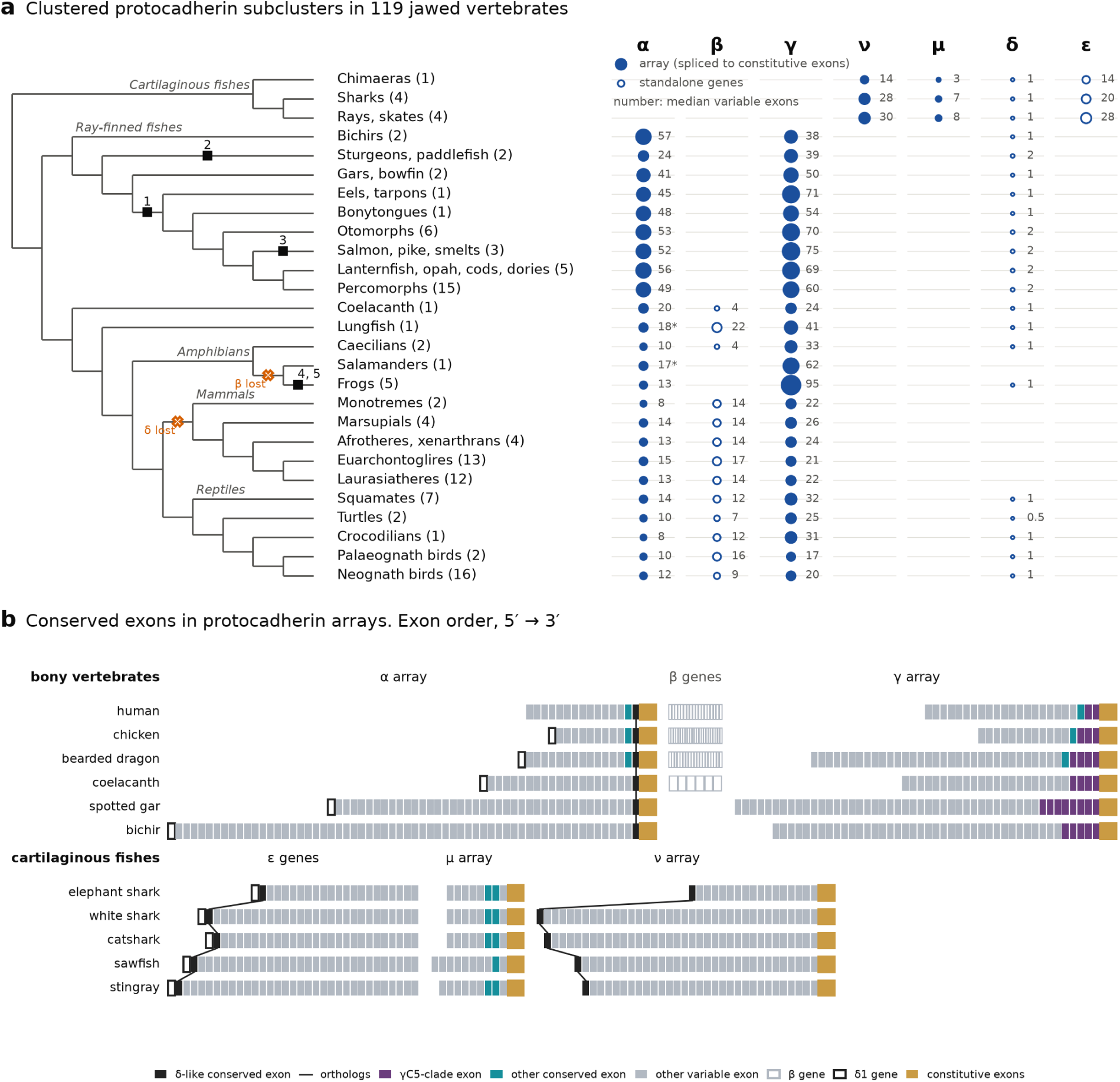
Clustered protocadherin evolution across 119 jawed vertebrates. **a**, Cladogram of the sampled lineages. For each subcluster, dot area is the median number of intact variable exons per genome, filled where at least half of the lineage’s genomes carry an array (variable exons spliced to shared constitutive exons) and open for standalone genes (β, δ and ε); numbers, medians; asterisks, α arrays joined to their constitutive exons by hand. Squares, cluster duplications: 1, teleosts; 2, sturgeons and paddlefish; 3, *Salmo*; 4, frogs (two γ arrays); 5, *Xenopus laevis* (whole set doubled). Crosses, losses of δ before living mammals diverged and of β before frogs and salamanders diverged. **b**, Exon order, 5′ to 3′, in six bony and five cartilaginous genomes, each array aligned on its constitutive exons (gold) and the ε genes on the μ array. Black, δ-like conserved exons (αC2, ε1 and ν1), joined across genomes by orthology; dark plum, γC5-clade exons at the constitutive-exon end of the γ array (two to eight in these genomes); teal, other conserved exons; gray, other variable exons; open boxes, β genes and δ1. The elephant shark is drawn from its published cluster proteins^11^, because its assembly carries frameshifts in six exons. αC2, ε1 and ν1 carry the δ cytoplasmic motif Y[CY]Y[KR] and match δ profiles; γC5 resembles δ only weakly, in its promoter element (Supplementary Note 5).

The δ subcluster was absent from all 35 mammal genomes, including the two monotremes, but present in 34 of the other 36 scored genomes of lobe-finned fishes and tetrapods, so its loss, previously dated to after mammals diverged from reptiles^11,12^, occurred before the living mammalian lineages diverged. The β subcluster was present in coelacanth^35^, lungfish and both caecilians, which places its origin before lobe-finned fishes diversified, but absent from the salamander and all five sampled frogs, as reported for *Xenopus tropicalis*^34^, consistent with its loss before frogs and salamanders diverged, a timing that rests on one salamander genome. The frogs also carried two γ arrays, compared with one in the salamander and the caecilians, consistent with duplication of γ on the frog lineage (Fig. 6a). Because SAPPHYRE records frameshifts and premature stop codons rather than repairing them, its copy counts may differ from published totals that include corrected or disabled copies.

Whole arrays also allow variable exons to be compared by their position relative to the constitutive exons. In mammals, the variable exons nearest the constitutive exons, termed C-type exons (αC1, αC2 and γC3–γC5), are regulated differently from the others^36^ and have distinct functions: αC2 is required for the tiling of serotonergic axons^37,38^, and γC4 for neuronal survival^39,40^. Several have one-to-one orthologs in the anole lizard or coelacanth^12^, and αC2 also in *X. tropicalis*^34^; in the elephant shark, δ1, ε1 and ν1 were proposed to play a similar role^11^. We identified conserved exons from a phylogenetic tree of all variable exons in the 119 genomes (Methods). An exon retained since the major vertebrate lineages diverged groups with its counterparts in other species, one from each cluster. Exons that multiplied within one lineage group with each other. Exons in well-supported groups of the first kind, spanning at least three of five bony vertebrate lineages or all three cartilaginous lineages, were classified as conserved, and all others as non-conserved. A more thorough analysis (IQ-TREE) of 798 exons gave the same classification for 784; the other 14 fell in the same groups but with support below the threshold in VeryFastTree (Supplementary Note 3).

The ortholog of mammalian αC2, the α exon nearest the constitutive exons, formed a single well-supported group of 141 exons from 108 of the 110 bony vertebrate genomes, from teleosts to mammals (Supplementary Note 3), and the ortholog of αC1, second from the constitutive exons, was conserved in amniotes. The γ exons corresponding to γC5 and γC3 formed one-to-one groups across mammals, birds, squamates, turtles and crocodilians, although outside mammals they lay third to fifth from the constitutive exons; γC4 had no one-to-one ortholog outside mammals. In cartilaginous fishes, the second and third μ exons from the constitutive exons were conserved in every genome that carried them. In ν and ε, the conserved exons were ν1 and ε1, the exons farthest from the constitutive exons. δ1, ε1 and ν1 each formed a group of orthologs across chimaeras, sharks and rays. The δ1 and ε1 groups fell together with δ, as described in the elephant shark^11^, and ν1 did not group with them in the tree.

Conserved exons and the other variable exons also differed in homogenization among paralogs, the pattern expected from gene conversion, in which sequence copied from one exon into another makes paralogous exons more similar to each other than to their orthologs. In 11 arrays from five pairs of related species, no 30-column alignment window of a conserved exon was more similar to another exon of the same genome than to its best match in the other species (0 of 7,074 windows). In the other variable exons, 1.01% of windows showed this excess paralog similarity, most often in the EC4–EC6 repeats (Extended Data Fig. 6), from none in the bird γ array and almost none in the shark μ array to 8% in the human α array. These windows were patches in exons that otherwise grouped with their orthologs, at most a fifth of an exon’s windows, and only 2 of the 73 exons with such windows were recent duplicates in the tree, so they reflect conversion rather than whole exons copied after the species split. Because a recently converted exon would no longer group with its orthologs, this test is not independent of the classification. Such a difference has been suggested for the mammalian C-type exons^22^; here it holds for conserved exons at positions that differ between bony and cartilaginous vertebrates (Supplementary Note 4).

The 28-bp block that starts at the CGCT box of the promoter element described upstream of elephant shark ε and μ exons^11^ extended across both subclusters and along the ν arrays in all nine cartilaginous fishes (Supplementary Note 5). The 10 bp before the box were found before most ε and μ exons but only the first ν exons (25 of 43 among the first five in each cluster, 2 of 152 beyond the tenth; Supplementary Note 5). Its CGCT box, which bony vertebrate arrays retained (Extended Data Fig. 7a)^11^, is the core of the mammalian conserved sequence element^22,41^, consistent with an origin of the element before cartilaginous and bony vertebrates diverged. The CGCT box was less frequent upstream of the conserved exons nearest the constitutive exons. In bony vertebrates, its core lay within 600 bp upstream of 35% of αC2, 3% of γC3 (whose box reads CCGCTG; Extended Data Fig. 7a) and none of γC5 orthologs, compared with 51% and 23% of the other α and γ exons, and in cartilaginous fishes it occurred before none of the ε1 and ν1 exons, compared with 80% of other ε exons, 94% of μ exons and 14% of other ν exons (Supplementary Note 5). In mammals, a shorter form of the box preceded 16 of 28 αC1 and 14 of 35 αC2 orthologs; the conserved sequence element itself has been reported upstream of αC1 but not αC2^42^ (Supplementary Note 5).

Some conserved exons are δ-like, and the two lineages place them at opposite ends of their arrays. In bony vertebrates, the δ-like exon is αC2, the α exon nearest the constitutive exons (Fig. 6b). All 74 αC2 orthologs in genomes without a cluster duplication, from bichirs to mammals, carried the cytoplasmic motif Y[CY]Y[KR], which occurs at the same position in 5 of 8 δ reference proteins but in no αC1, γC3 or γC5 exon and in fewer than 1% of other variable exons (18 of 4,069). In profile comparisons, all 74 scored best against references from clustered δ genes. αC1 orthologs scored best against α references (55 of 56). The lungfish exon at the αC2 position, in an α array that SAPPHYRE did not join automatically, also carries the motif. Because the αC2 exons form one orthologous group from teleosts to mammals, a δ-like exon has occupied the constitutive-exon end of the α array since the common ancestor of bony vertebrates. The γ array has no comparable single exon: γC5, which resembles δ only weakly, lies within a block of γC5-clade exons at the constitutive-exon end, two in mammals and three or four in reptiles and birds that are conserved across species, but four to twenty in coelacanth, gars, amphibians and lungfish, most of them lineage-specific. The αC2 exon is distinct from the δ gene at the 5′ end of the cluster (δ1 in Fig. 6b), to which Yu et al. reassigned the coelacanth and teleost exons beyond the α array^11^. In cartilaginous fishes, the δ-like exons are ε1 and ν1. The motif occurred in all nine ε1 and nine ν1 exons and in 4 of 9 δ1 exons, and ε1 and ν1 lie farthest from the constitutive exons (Fig. 6b). Because each forms a group of orthologs across chimaeras, sharks and rays, this arrangement dates to the common ancestor of cartilaginous fishes. Overall sequence similarity does not identify the δ-like exons, because every conserved exon was closer to δ than the other variable exons of its array were, as expected for slowly evolving exons.

The promoter element points the same way. The 28 bp from its CGCT box to an ATG about 150–400 bp upstream of the coding start occur in two forms, which differ at four positions: one before the catshark (*Scyliorhinus*) δ1 exon and one before cartilaginous array exons. Seventeen of these 28 bp are shared with the 27-bp element. In array exons the element is longer. Other ε and μ exons also carry the 10 bp before the CGCT box and a 13-bp motif (GTGCAGTTATTGG) 27–30 bp before it, and the δ form carries neither (Extended Data Fig. 7a). The motif preceded 116 of 214 other ε exons but none of the nine ε1 exons (Fisher’s exact *P* = 0.001), and 58 of 373 other γ exons in bony vertebrates but none of the 63 γC5 and 38 δ-gene exons (*P* = 8 × 10^−5^ for γC5). It does not distinguish αC2, because other α exons lack it as well (0 of 74 αC2 and 0 of 429 other α exons). In cartilaginous fishes, a recognizable block, at most eight mismatches from either form over all 28 bp, preceded 86% of other ε, 99% of μ and 50% of ν exons, mostly in the array form. Counting only the 24 positions the two forms share, at the element’s position, it preceded 86% of other ε, 97% of μ and 81% of ν exons with a called start codon (Extended Data Fig. 7b). The δ form, defined from the catshark δ1 exon, preceded only 3 of 9 cartilaginous δ1 exons but all nine ε1 exons (Supplementary Note 5). In bony vertebrates the block survived before few exons, but before αC2 more often than before other α exons (17 of 74, compared with 1 of 56 αC1 and none of the 439 remaining α exons, 429 of them with a called start codon). Every surviving αC2 block was closer to the δ form than to the array form, as were 16 of 18 surviving blocks of bony δ genes. The two forms are defined from cartilaginous sequences; scored instead against each genome’s own δ-gene block, αC2 blocks were no closer than shuffled sequence (3 of 18 genomes; Supplementary Note 5). Including weaker copies, αC2 carried a copy of the element at the same position, about 350 bp upstream of its coding start, in 60 of 74 αC2 exons, compared with 11 of 429 remaining α exons with a called start codon, and these copies were more δ-like than those of other γ exons in the same genomes (38 genomes, Wilcoxon signed-rank *P* = 5 × 10^−7^; 8 of 8 lineages, sign test *P* = 0.008) and, in the seven genomes where other α exons carried a copy, than those of other α exons (Wilcoxon *P* = 0.08; 4 of 4 lineages), mainly at two of the four differing positions (Extended Data Fig. 7a,b). Other γ exons were the main comparison because 38 genomes had copies before both αC2 and other γ exons, against seven for other α exons. The element’s conserved position upstream of αC2, from bichirs to mammals, is consistent with inheritance from the common ancestor of bony vertebrates, and, like the αC2 cytoplasmic motif, the retained element is closer to δ than are those of the neighboring variable exons. Surviving blocks before γC5, which lacks the motif, were also δ-like (6 of 7), though weakly once weaker copies were included. Conserved μ exons carried the array form and the 13-bp motif (17 of 17 each). γC3 exons carried neither form. The block lay within eight mismatches on the 24 shared positions before 20 of 62 (Extended Data Fig. 7b), but with letters matching neither form at two of the four positions where the forms differ, and 55 of 62 carried the array-type 5′ part with the motif (Extended Data Fig. 7a; Supplementary Note 5).

Turnover inside the arrays was local and spared the conserved end. Exons whose closest relative in the tree was another exon of the same genome, a pattern consistent with recent duplication or gene conversion, made up 37% of the other variable exons. Within an array, such pairs were neighbors in 35% of cases, against 7% for random pairs of exons (Fig. 7a). Of 268 exons disabled by frameshifts or premature stop codons in 147 α, γ and ν arrays of 83 genomes, none lay beyond the last intact exon at the anchored end (next to the constitutive exons in α and γ, at the 5′ end in ν), against 15 expected if they were placed at random among the intact exons, and 32 lay beyond the other end (Fig. 7a).

**Fig. 7.**
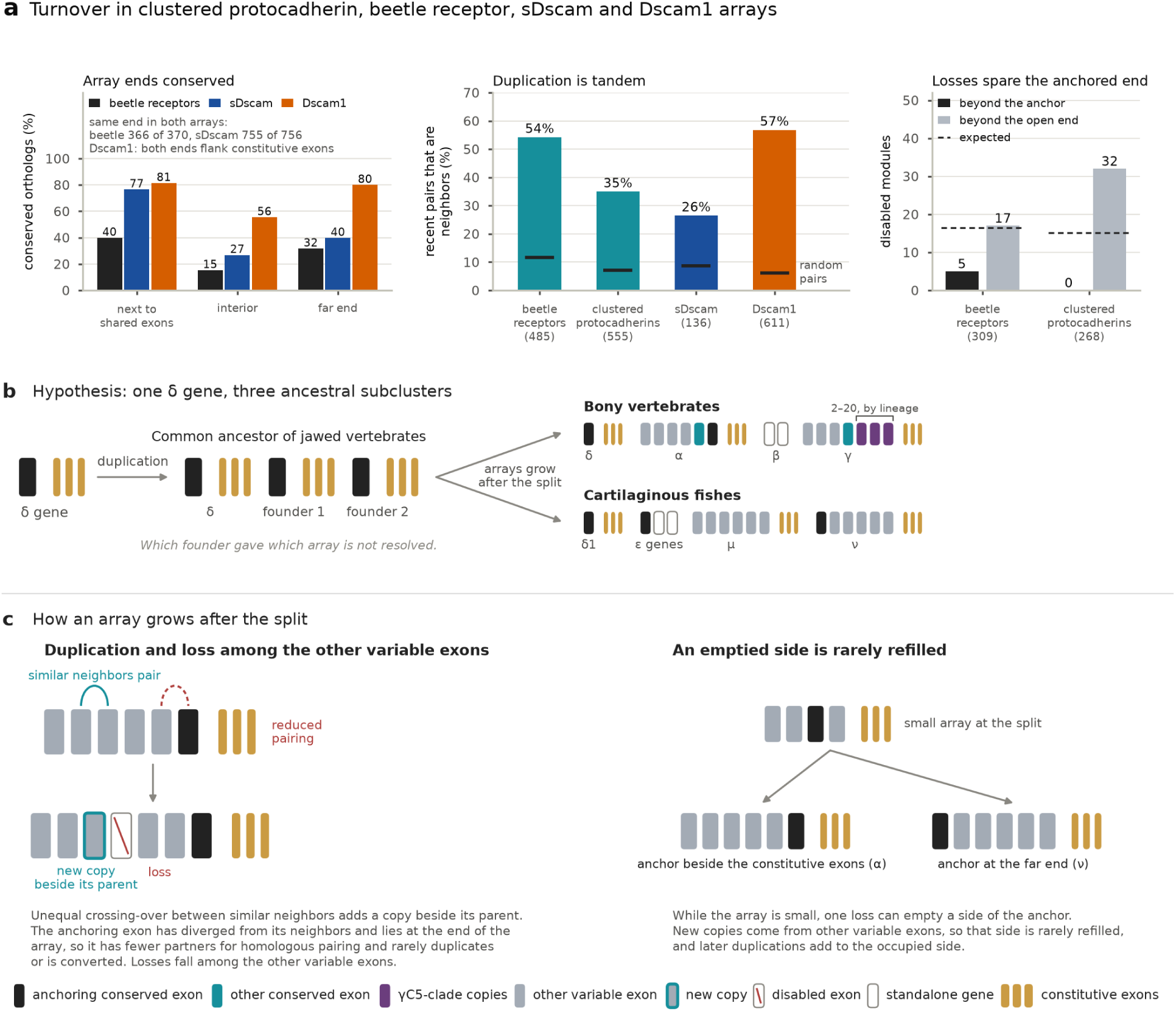
Anchored array growth. **a**, Turnover in protocadherin, beetle odorant and gustatory receptor, chelicerate sDscam and *Dscam1* arrays, which arose independently. Left, share of modules that are conserved orthologs (mutual best cross-species matches, closer than any paralog in either array), by position, in beetle odorant and gustatory receptor arrays (1,167 orthologous array pairs), sDscam arrays (724 pairs from seven orders) and *Dscam1* exon 4, 6 and 9 arrays (1,337 pairs from 31 orders), whose two ends both flank constitutive exons; where two orthologous arrays shared a conserved end module, it lay at the same end in both (beetles, 366 of 370 arrays; sDscam, 755 of 756 comparisons). Middle, recent duplicate pairs that are neighbors (beetles, sDscam and *Dscam1*, mutual best paralogs at least 80% identical; clustered protocadherins, within-genome sister exons in the tree); black lines, the share expected for random pairs in the same arrays; pairs in parentheses. Right, disabled modules (frameshift or premature stop codon) beyond the anchor (the conserved end module) and beyond the open end of the array; dashed lines, the number expected at random (1/(n + 1) per end for n intact modules); disabled modules in parentheses; sDscam and Dscam1 arrays had too few disabled modules to show (none of 71 beyond an anchor, against 3.2 expected). Protocadherin values exclude genomes descended from a cluster duplication (Methods). **b**, Hypothesis: a δ gene duplicated before the common ancestor of jawed vertebrates, leaving δ and the founders of two arrays. Each lineage now carries δ and two arrays: α and γ in bony vertebrates, with standalone β genes in lobe-finned fishes, and μ and ν in cartilaginous fishes, with standalone ε genes. Which founder gave which array is not resolved. In γ, the constitutive-exon end holds a block of γC5-clade exons (dark plum), two to twenty depending on lineage. **c**, Growth of one array. Left, unequal crossing-over between similar neighboring exons adds a copy beside its parent^46^. The anchoring exon has diverged from its neighbors and lies at the end of the array, so it has fewer partners for homologous pairing and rarely duplicates or is converted; losses fall among the other variable exons. Right, while the array is small, one loss can empty a side of the anchor, and that side is then rarely refilled. In b and c, exons are drawn 5′ to 3′ with the constitutive exons on the right. The schematic is not to scale.

## Conserved end modules bound turnover in independently evolved arrays

Beetle gustatory receptor arrays arose independently of the clustered protocadherins and, within beetles, many times. In a gene tree of 10,813 intact gustatory receptor copies from one genome in each of 56 beetle families, parsimony reconstruction inferred more than 200 separate gains of arrays among the 714 copies that carried them, even with gains weighted three times as heavily as losses (Methods). Nearly 90% of these gains were confined to a single family; a few array lineages were older, the largest spanning 42 families. In 1,167 pairs of orthologous odorant and gustatory receptor arrays from related beetles, modules that had kept a one-to-one ortholog since the species diverged lay at one end of each array (40% of modules next to the constitutive exons and 32% at the far end, against 15% in the interior), and where two orthologous arrays shared such an end module, it lay at the same end in both (366 of 370 arrays). When each array’s anchored end was taken from all its comparisons, the two arrays of an orthologous pair were anchored at different ends in 164 of the 647 pairs in which both were anchored, more often when the arrays were large; most of these (113) share no end module, so the two counts do not conflict. Recent duplicates were neighbors in 54% of pairs, against 12% of random pairs, and an anchoring module belonged to a recent duplicate pair in 4 of 291 arrays, against 14 expected from interior modules that were also conserved orthologs (*P* = 0.003). Disabled modules lay beyond the anchor 5 times, against 16 expected (Fig. 7a); in the 150 arrays whose anchor call was unanimous and that were in no discordant pair, 3 lay beyond the anchor, against 8.0 expected (*P* = 0.069).

Dscam-family arrays followed the same rules in two configurations. Like protocadherin and beetle chemoreceptor arrays, the 5′ arrays of chelicerate sDscam genes join alternative N-terminal modules to constitutive exons, and they were anchored at one end. In 724 pairs of orthologous arrays from seven orders, 77% of the modules next to the constitutive exons were conserved orthologs, compared with 27% of interior modules and 40% at the far end, and where both arrays of a pair had a conserved end module, it lay at the same end in 755 of 756 cases. Recent duplicates were neighbors in 26% of pairs, against 9% of random pairs, as reported in spider sDscam genes^21^, and no anchoring module belonged to a recent duplicate pair, against 3.6 expected from conserved interior modules (*P* = 0.03). The exon 4, 6 and 9 arrays of *Dscam1*, which lie between constitutive exons, were conserved at both ends. In 1,337 pairs of orthologous arrays from 31 orders, 81% and 80% of the modules at the two ends were conserved orthologs, compared with 56% of interior modules, and anchoring modules belonged to 2 recent duplicate pairs, against 17 expected from conserved interior modules (*P* = 7 × 10^−6^). Recent duplicates were neighbors in 57% of pairs, against 6% of random pairs, extending to 31 orders the pattern of few duplications at the ends of insect exon 6 and 9 clusters and adjacent recent duplicates^20^. Exon 4 arrays showed little turnover, with 82% of interior modules conserved. In arrays anchored at one end, the other end was conserved more often than the interior in only 52 of 105 sDscam arrays and 169 of 344 *Dscam1* arrays, so end position alone does not account for the conserved ends. Too few modules were disabled in either Dscam-family array to test where they lay (none of 71 lay beyond an anchor, against 3.2 expected), and P450 arrays were too small to test (7 with at least six modules).

## Mutually exclusive coding architecture varies among gene families and lineages

Candidate modules occurred in at least one conserved single-copy ortholog in 305 of 306 arthropod genomes (the house dust mite *Dermatophagoides farinae* carried them only in Dscam-family genes) and in all 122 vertebrate genomes, and in 1.1% and 1.3% of all copies of these genes (5,639 of 515,148 and 5,656 of 438,970; Supplementary Tables 2 and 3). They were more frequent in tandem gene families: in 450 beetle genomes, all of which carried candidate modules, they occurred in 4.4% of odorant receptor, 10.9% of gustatory receptor and 2.5% of P450 copies, and across 306 arthropod genomes in 3.1% of P450 and 42.3% of Dscam-family copies (Fig. 3a). Because each module replaces one region of a protein, modules added little coding sequence to most genes: in conserved single-copy orthologs, coding sequence outside one coding path per locus amounted to 0.16% of the total in arthropods and 0.17% in vertebrates. In beetle gustatory receptors and Dscam-family genes, copies with modules held 32% and 58% of the family’s total coding sequence, and 23% and 25% of that total lay outside one coding path per locus (pooled across genomes; Methods). The firebrat *Thermobia domestica* (Zygentoma) is a more extreme case: 48 of its 112 gustatory receptor genes (42.9%) carry arrays of alternative N-terminal modules, against 10.9% of gustatory receptor copies in beetles, and these genes encode 173 of its 237 gustatory receptor proteins (73.0%)^24^. In 759 of the 853 genomes analyzed, SAPPHYRE reconstructed 9,554 arrays of alternative N-terminal modules, 1,091 of them with at least 10 modules (Fig. 3b; Extended Data Fig. 8). The largest contained 191 modules in a beetle gustatory receptor, 79 in a protocadherin cluster and 64 in a Dscam-family gene. The 191-module array, in the rove beetle *Tachinus rufipes*, spans approximately 1.6 Mb, and all of its modules join the same C-terminal exon; a six-frame scan for the gustatory receptor C-terminal motif found terminal exons in the separate Bitter3 genes on either side, but within the array only the constitutive exon scored like a terminal exon (Extended Data Fig. 9; Supplementary Note 6). Whether the locus is transcribed as a single 1.6-Mb unit remains to be tested. RNA supports this organization in other beetle gustatory receptor arrays. In the firefly *Pygoluciola qingyu*, two full-length PacBio reads each joined one module of a 32-module array to the three shared C-terminal exons, one of them across a 115.6-kb intron, and neither joined two modules. In *Tribolium castaneum*, uniquely mapped short reads from antenna, leg, mandible, head and body joined 13 of the 25 intact modules that SAPPHYRE reconstructed in *TcasGr214*^43^ to the first shared exon under the stricter rule used for *Folsomia candida* (15 counting all uniquely mapped reads), and none spliced an upstream exon into a module (Supplementary Table 1).

In conserved single-copy orthologs, modules often had sharply lineage-restricted distributions (Fig. 3c). Of 1,267 conserved single-copy orthologs with candidate modules, 19 carried them in at least 50 genomes, and in 18 of these the modules lay at the same protein position in at least 90% of the genomes that had them, as expected for arrays inherited from a common ancestor. They include calnexin (230 genomes), p38 MAP kinase (230), arginyltransferase Ate1 (166), whose mammalian ortholog has a known mutually exclusive pair^44^, spermine synthase (162) and nuclear transport factor 2 (156). In 18 of the 19, RefSeq independently annotated at least two of the modules as coding exons of the same gene in at least half of the annotated genomes that carried them, and in 17 it placed them in separate transcripts. Previous surveys documented the conservation of mutually exclusive exons across arthropods^18^. Our denser sampling revealed contrasting distributions. Spermine synthase modules occurred in 162 of 221 hexapod genomes but in none of the 85 other arthropod genomes, and p38 MAP kinase modules occurred across arthropods but in none of the 25 beetle genomes; in both cases the other genomes had a single exon at the same protein position. Skywalker carried modules near the C terminus in 31 genomes, 26 of them moths and butterflies, and in the N-terminal third in 19 genomes, all of them flies.

## Discussion

By placing homologous genome sequence in the coordinates of a reference protein alignment before building gene models, SAPPHYRE recovers mutually exclusive coding architectures directly from assembled genomes and makes them comparable across hundreds of species. Such architectures are often incompletely represented in conventional genome annotations, which do not necessarily identify the corresponding arrays of alternative modules within a locus. In beetles, relative to SAPPHYRE’s reconstructions, Carbon-A had no overlapping model for most gustatory receptor copies, fused neighboring odorant receptors into chimeric models and joined candidate mutually exclusive modules into single coding sequences.

Comparing modules rather than exons changes what can be seen. Modules at the same protein position differ in exon number in at least 4–20% of loci with modules, depending on the gene family, and RNA-seq supports multi-exon *Dscam1* modules in six springtails and four insects, including all eight in *Folsomia candida*; methods that assume single-exon alternatives miss such architectures. Site A in Na^+^/K^+^-ATPase α distinguishes two kinds of evolutionary change: in several arthropod lineages the module pair was lost while the ancestral exon and its flanking introns remained, and in Holometabola its absence coincides with loss of both flanking introns. Together, these findings suggest that the protein positions occupied by alternative coding modules can remain conserved even as the number, arrangement and exon–intron structure of the modules change. Candidate modules in conserved single-copy orthologs likewise show lineage-restricted distributions, such as spermine synthase in hexapods and p38 MAP kinase in beetles, which can now be targeted with transcript and functional studies.

Across 119 jawed vertebrates, SAPPHYRE recovers protocadherin subclusters and their losses, including the β subcluster in frogs and salamanders and the δ subcluster in mammals. Within the arrays, a few exons retain orthology across lineages, show little sign of the paralog homogenization that affects the rest and mostly lack the CGCT core of the shared promoter element, although αC2 keeps a diverged copy of the element. The clustered protocadherins have been explained by differential loss from an ancestral complement of seven subclusters^11,12^. Several conserved exons, however, resemble δ genes in their cytoplasmic motif, promoter element or profile scores, and they lie at opposite ends of the arrays in the two lineages. Because the exons at the ends of protocadherin arrays resist duplication while those inside turn over^12,45^ through duplication, conversion and loss (a disabled module lay beside intact ones in 66% of protocadherin arrays, the most of any family; Extended Data Fig. 2e), the conserved end of an array can retain evidence of its early expansion. Each lineage carries the δ subcluster and two arrays, α and γ in bony vertebrates and μ and ν in cartilaginous fishes, besides standalone β or ε genes. This fits a δ gene that duplicated before the common ancestor of jawed vertebrates, leaving that ancestor with three subclusters, δ and the founders of two arrays, rather than seven subclusters followed by the loss of three in each lineage^11,12^. Although this model does not exclude a larger ancestral repertoire followed by differential loss, it provides an alternative explanation for the contrasting organization of extant protocadherin arrays. The δ-like anchoring exons of α, ε and ν would be founding copies, which kept the cytoplasmic motif of δ genes as the interior exons diverged. β arose from within γ: its genes form one group nested among γ exons in the exon tree, as in coelacanth^45^. The origin of ε is not resolved. Array growth after the split would then reinforce itself (Fig. 7). Clustered protocadherin genes duplicate by unequal crossing-over between neighboring genes^46^, which requires similar sequences, so a diverged anchoring exon would bound duplication, and new exons would arise among the other variable exons. While an array is small, a single loss can empty one side of its anchoring exon. An emptied side is then rarely refilled, and each later duplication adds substrate on the occupied side. Similar patterns occur in beetle chemoreceptor arrays, which arose independently many times and have no δ gene, and in Dscam-family arrays, which are anchored at one end in sDscam and at both ends in *Dscam1*. Together, these patterns suggest that alternative coding modules undergo a form of birth-and-death evolution within individual genes^47^, paralleling the duplication, divergence and loss of conventional gene copies but constrained by their organization within a shared locus.

An anchor needs only to have diverged from its neighbors, not to descend from δ. Anchoring modules shared long identical stretches with their neighbors no more often than did other conserved modules, which have alternative modules on both sides. An anchor is no more diverged than other conserved modules; it bounds the array because it has diverged and also lies at the end (Extended Data Fig. 10a), as proposed for *Dscam1* exon clusters, whose end exons have fewer partners for staggered homologous recombination^20^. How strongly an end exon resists duplication may depend on how far it has diverged from its neighbors. The variable size of the γC5 block beside a weakly δ-like anchor is consistent with occasional duplication followed by loss of the extra copies, while losses still spared the constitutive-exon end (0 of 154 disabled exons beyond it). Anchors were not permanent: in large arrays with much turnover, orthologous arrays of related beetles were often anchored at different ends (Extended Data Fig. 10b). The δ-like exons lie at the constitutive-exon end of α and at the far end of ν. Whichever bony array shares a founder with ν, at least one founder came to grow on opposite sides of its anchor in the two lineages, likely through small differences early in its expansion rather than through the reversal of an established array.

SAPPHYRE depends on reference protein coverage and assembly continuity. Modules must lie on the same scaffold as their constitutive exons, and short, divergent or distant exons can prevent complete reconstruction. Protocadherin α variable exons could not be linked automatically to their constitutive exons in three genomes, for different reasons: in lungfish the constitutive exons lie 2.2 Mb from the variable exons, in axolotl the αC2 ortholog scored best against δ and the array was not linked across it, and in gecko the constitutive exons were only partly recovered (Supplementary Note 3). The lungfish and axolotl arrays were joined manually for Fig. 6a. First and last exons are reconstructed less reliably than internal exons. Assembly quality, reference representation and uneven taxonomic sampling affect estimates of prevalence and apparent absence. The reconstructed architectures are genomic predictions. Transcript evidence is needed to establish which modules are expressed and used exclusively, and functional studies to determine their consequences. Such evidence is hard to obtain for chemoreceptors, which are expressed at low levels^48^: tissue-specific transcriptomes of *Tribolium castaneum* verified the complete open reading frames of only 58 of 207 annotated gustatory receptors and covered 129 incompletely or not at all^49^.

SAPPHYRE complements genome-wide annotation rather than replacing it. In conserved single-copy orthologs of chromosome-level arthropod genomes, it is more precise at internal exons and splice sites and more often keeps neighboring copies apart. Carbon-A recovers more genes and more complete coding sequences. SAPPHYRE’s ordered sets of constitutive exons and arrays of alternatives could serve as evidence for annotation pipelines, and any gene family with a reference protein panel can be analyzed in the same way. With assembled genomes now available for thousands of species, these architectures can be traced across the tree of life to ask how new modules arise, how arrays expand and contract, and how their loss reshapes the proteins they encode.

## Methods

### Sequence preparation and homology detection

SAPPHYRE accepts assembled genomes in FASTA format. Genomes are split at every upper-case N and tiled into overlapping 1,494 bp windows with 249 bp overlap, stored as coordinates on the parent scaffold rather than as sequence.

Homology detection proceeds in two stages. DIAMOND blastx^50^ screens inputs against the orthoset protein database. Reference taxa are ranked by their support among the strongest hits, counted as distinct genes, and the top-ranked taxa form the reference subset for each input taxon, with fallback to the full panel where the subset is too sparse; the multi-copy workflow keeps the full panel. A pool-score gate and overlap filters resolve competing targets. Candidates are then searched with BATH^51^, a translated, frameshift-aware profile search, against profiles built from FAMSA^52^ alignments of the reference subset; the search covers windows around qualifying DIAMOND loci, or for gene families the union of every gene’s DIAMOND-supported region. A DIAMOND hit without a BATH hit is kept when a BATH hit of the same gene lies nearby on the scaffold. The reporter resolves which gene each locus belongs to by walking hits along the profile within proximity clusters and cutting clusters where the favored family changes at a gene start; exons with a hit of the newly assigned gene are relabeled to it, and a run of exons without one keeps its label when one of its hits scores at least 50 bits. Hits are trimmed, translated, and placed into the reference MSA with BATH’s profile aligner, nucleotides are mapped codon by codon onto the amino-acid alignment, alignment edges with few reference residues and isolated terminal fragments are trimmed, and multi-exon records are split at internal introns. Full detail is in Supplementary Methods Section 2.

### Genome workflows

In the single-copy genome workflow, candidates pass FlexCull, which trims alignment edges against per-column reference statistics, with cluster rescue, and a BLOSUM62 outlier filter with a cluster-level correction, whose fence is calibrated per taxon by a Theil–Sen fit^53,54^ of candidate distance against reference-cloud distance across all of the taxon’s genes, with a Tukey fence as fallback; both are skipped in the multi-copy workflow. Copy resolution then assembles exon-level candidates into gene copies in two passes (Supplementary Methods Section 4.3). Pass 1 sweeps each strand in protein-reading order, joining candidates that extend the cluster along the protein model, breaking at walls formed by other genes’ hits, and detecting mutually exclusive modules inline as members that overlap the same alignment columns at distinct loci while sharing a splice edge; module slots are expanded into isoform rows. Pass 2 recovers alternatives lying too far from their constitutive exons to be swept up, by cutting the alignment at one column and joining a candidate to a host cluster as an alternative start or end, subject to fit, genomic order, wall, and reach constraints.

Exonfill (Supplementary Methods Section 4.4) then recovers missing exons and refines every exon boundary. Each coding path is placed on the genome as a chain of exons. Missing internal exons are sought by spliced alignment of the flanking exons across the gap, as in exonerate’s protein-to-genome model^16^, and the gaps and the sequence beyond the first and last exons are also scanned for open reading frames that match the gene’s profile, with a score threshold that rises with the length of sequence searched. Donor sites are scored with a fixed matrix^55^ and acceptor sites with a matrix learned from each genome’s own junctions, falling back to a pooled matrix we built from the junctions of twelve arthropod genomes. Exonfill also splits exons that the profile search had read through an intron, moves alternative N-terminal modules to a separate gene copy when it recovers that copy’s own downstream exons, searches introns for further mutually exclusive modules, and extends gene models to their start and stop codons. In the single-copy workflow a cluster-consensus filter then removes residual paralog clusters. Pseudogene detection (Supplementary Methods Section 4.5) reads the frameshifts, in-frame stops and non-canonical splice sites from exonfill’s junction alignments and calls each coding path of a copy pseudogenic when it carries a strict stop or frameshift, or two strict disablements, a strict disablement being one that no intron could explain; it also tags repeat copies, truncated alternatives and deletions that split a module, and records which paths are contained in another.

### Product reconstruction and iteration

Per-taxon reconstruction builds one consensus per gene copy, annotates the cluster table with pseudogene tags and module cardinality, and writes per-taxon products. Cross-taxon reconstruction (combine, merge and finalize, or the reconcile wrapper) assembles per-locus files across taxa, merges each genome’s paths into one overlap-based consensus in the single-copy workflow, and removes sequences that are at least half ambiguous and, in the multi-copy workflow, truncated, repeat-copy and contained paths; for the multi-copy analyses except Na^+^/K^+^-ATPase α, columns with data in fewer than 75% of sequences were also removed. Iterative refinement optionally reruns the pipeline against an orthoset augmented with gold and silver copies from the previous pass (Supplementary Methods Section 7).

### Accuracy benchmark

RefSeq annotations (GFF3) for the 84 benchmark genomes, every genome in our arthropod sampling with a chromosome-level assembly, a RefSeq annotation and an arthropoda_odb12 run, were downloaded from NCBI. For each SAPPHYRE base gene model, the RefSeq transcript on the same scaffold and strand sharing the most exactly matching coding exons was taken as its match. An exon was exact when both ends equaled a RefSeq CDS segment; internal and terminal exons were scored separately; a RefSeq internal exon lying within a model’s span and overlapped by none of its exons was counted as missed. Only conserved single-copy orthologs from OrthoDB were scored. Every base model was scored, including additional gene copies and models tagged pseudogenic; 938 models (0.6%) with no RefSeq transcript on the same scaffold and strand were excluded from analysis. Pseudogenic calls were compared with RefSeq in the 204 genomes run on their RefSeq assemblies: each copy (rows tagged repeat copy, truncated or low coverage set aside) was assigned, by overlap of its exons on the same strand and in this order, to a RefSeq pseudogene, to the coding sequence of a RefSeq model whose protein was modified relative to the genome (LOW QUALITY PROTEIN, or a translation discrepancy), to other RefSeq coding sequence, or to none. RefSeq’s corrections were located from the insertions and deletions in its cDNA_match alignments. A disabled module is an alternative coding path tagged with a frameshift or premature stop in a locus whose base path and at least one other path are intact.

### Comparison with Carbon-A

Carbon-A predictions (annotations, proteins and coding sequences) were downloaded from the Carbon Annotation Database^7^ on 22–27 October 2026 for *Folsomia candida* (GCA_002217175.1), 64 RefSeq benchmark genomes and 216 beetle genomes (post-processing revision 6ffa159; model GENERanno-eukaryote-1.2b-cds-annotator-preview). In the benchmark, RefSeq’s copy of each conserved single-copy ortholog from OrthoDB was identified by DIAMOND^50^, and SAPPHYRE and Carbon-A models overlapping it on the same strand were scored with the same code as precision, recall (a missed gene counting as missed exons) and F1. A gene was split when two or more models overlapped it and fused when its best model also overlapped another RefSeq gene’s coding sequence on the same strand. Carbon-A’s training snapshot excluded genomes added to RefSeq from 2026 onward^7^, so the three annotation sets first released in 2026 are independent of its training data. In the beetle receptor and P450 runs, a SAPPHYRE copy was found when a Carbon-A model overlapped its coding exons on the same strand, identical when both shared the same coding exons, and inside a chimera when that model also overlapped another SAPPHYRE copy. For Fig. 2b, a module comprised the exons of an alternative coding path that its base path lacks, and counted as recovered only when all its exons were exact in one Carbon-A model; rows tagged as repeat copy or truncated were excluded. Full detail, including the scoring of *Folsomia Dscam1*, is in Supplementary Methods Section 9.1.

### Na^+^/K^+^-ATPase α module analysis

Na^+^/K^+^-ATPase α gene models at coverage of at least 0.85 from 305 arthropod genomes (all but *Campodea plusiochaeta*) were aligned with hmmalign^56^ to a single profile built from one reference alignment, giving common profile coordinates. Positions are reported on mature pig α1 (RefSeq NM_214249.1), built from the pig genome and aligned to the same profile. These runs kept the BLOSUM62 filter, which the multi-copy workflow otherwise skips. Site A was taken as residues 123–160, between the introns before residues 123 and 161, and site B, the M6–M7 array, as residues 810–841; a genome carries alternative modules at a site when one gene copy has two or more modules there, in any row. Protura (*Sinentomon* sp., GCA_030068105.1, a contig-level assembly) was run separately; its gene models fall below the coverage floor, so its exons were read before merging. The main copy was the copy with the most non-truncated, non-repeat rows among copies of at least four exons. Alternatives were labeled A1 and A2 by genomic order in transcription direction. Intron positions were obtained by translating each exon of a genome’s main base model and aligning it to that model’s row of the profile alignment; the residue holding an exon’s first nucleotide gives the position of the intron before it. Diagnostic positions were those at which the A1 and A2 consensus residues differed with frequency of at least 0.5 in each; residue 149 of each genome’s main copy is reported per lineage. A maximum-likelihood tree of unique segments was inferred with IQ-TREE 2^57^ under LG+G4 with 1,000 ultrafast bootstraps. Gains and losses were placed on the cladogram by parsimony.

### Mutually exclusive coding architecture census

Loci with modules were counted from the merged cluster tables of each run. A locus with modules is a gene copy with at least one intact alternative coding path; paths tagged pseudogenic, truncated, repeat copy or low coverage are not intact. Its position class is the position of its modules in the protein (N-terminal, internal or C-terminal, or mixed), and it is asymmetric when its intact modules differ in exon number, counting as introns only gaps of at least 40 nt between exons (shorter gaps were merged; 50 nt in a sensitivity test) and only loci that SAPPHYRE’s own flag also marks. That flag, which also counts pseudogenic paths and does not test gap length, marks 29.3% of gustatory receptor, 18.1% of Dscam-family, 10.0% of arthropod and 14.3% of vertebrate conserved single-copy ortholog loci and 4.5% of Na^+^/K^+^-ATPase α loci. Requiring GT or GC…AG splice sites in addition was not used: most gaps that failed it were introns of 1–3 kb with one misplaced splice site. Of the 9,192 conserved single-copy ortholog copies whose only lesion was a frameshift, in the 204 genomes with RefSeq annotations, 5,776 (63%; 66% in arthropods, 62% in vertebrates) lay on RefSeq models whose protein RefSeq had modified within the copy to remove the lesion, and 1,208 (13%) on RefSeq pseudogenes. Leaving out these paths makes the asymmetric shares conservative. Rates are loci with modules over gene copies. Coding sequence outside one path was measured per copy as the bases on its intact coding paths (the base path and alternatives without pseudogene tags or tandem-artifact flags) that lie outside the base path, summed per genome over the union of copies so that overlapping copies were counted once. Shares are of the family’s total coding sequence, the union of the intact coding paths of all its copies, pooled over all genomes in the dataset. Dscam-family copies assigned to sDscam or mDscam outside chelicerates, where these gene types do not occur^21,30^, and copies whose closest match among Dscams and other immunoglobulin and fibronectin type III proteins was not a Dscam were excluded (1,147 copies; Supplementary Methods Section 9.2). An array of alternative N-terminal modules is a locus with at least two intact modules, all of them N-terminal. Two modules may share an exon when they differ in another. For Fig. 3c, modules of the arthropoda_odb12 runs were counted per gene family across 306 genomes in 13 lineages and placed on the orthoset protein alignment, positions overlapping by at least half of the shorter interval being joined across genomes; families were named from their best DIAMOND hit among *D. melanogaster* RefSeq proteins, or *A. mellifera* proteins for TMEM268. A module was annotated when at least 80% of each of its exons lay in coding sequence of the RefSeq gene carrying the copy’s constitutive exons, and a position was supported in a genome when at least two of its modules in one copy were annotated, in separate transcripts when each occurred in a transcript without the other. Genomes whose arthropoda_odb12 or vertebrata_odb12 copies were more than 20% pseudogenic were excluded from every analysis (two arthropod genomes). Counts are given in Supplementary Tables 2 and 3. Putative tandem-copy artifacts were removed: an alternative path whose module residues were at least 99% identical to those of another intact path over at least 80% of the module was not counted. The filter removed 3,507 alternative coding paths in the arthropod conserved single-copy orthologs (7,434 loci before, 5,639 after) and 1,455 in the vertebrate ones (6,567 and 5,656). Removing only paths with identical coding sequence instead gives 6,207 arthropod and 5,863 vertebrate loci, 9.4% and 13.9% of them asymmetric (9.8% and 14.1% with the filter). Under three stricter criteria applied together (Supplementary Methods Section 9.2), asymmetric loci are 10.0% of arthropod and 14.8% of vertebrate conserved single-copy ortholog loci with modules, 16.9% of beetle gustatory receptor loci (19.6% before) and 13.9% of Dscam-family loci (13.8%).

Genome sets. The arthropod analyses start from 308 genomes; the two whose arthropoda_odb12 copies were more than 20% pseudogenic (GCA_013387185.1 and GCA_027921565.2) were excluded everywhere, leaving 306. The two onychophoran outgroups run with arthropoda_odb12 are not arthropods and are not counted. *Tethysbaena scabra* (GCA_964277195.1), whose only Na^+^/K^+^-ATPase α copy is pseudogenic, has no ATPase rows in the module census (Fig. 3a; Supplementary Table 3), but its frameshifted copy is scored in the site analysis. Twenty-five beetle genomes belong to both the beetle and the arthropod sets, so the analyses cover 853 genomes (450 + 306 + 122 − 25). The Na^+^/K^+^-ATPase α site analysis scores 305 genomes, the 306 except *Campodea plusiochaeta*, whose copy falls below the coverage floor, and adds the proturan *Sinentomon* sp., which is not among the 306, assessed by hand on a fragmented assembly (306 in Fig. 5; Supplementary Table 5). The beetle gene families use 450 genomes (Supplementary Table 4), 216 of which have Carbon-A annotations; the vertebrate analyses use 122 genomes, 119 for the clustered protocadherins after excluding three cyclostomes; and the RefSeq benchmark uses 84 arthropod genomes with chromosome-level RefSeq annotations (80 excluded from parameter tuning, 64 also annotated by Carbon-A).

### Dscam1 and sDscam arrays

*Dscam1* loci were taken from the Dscam-family runs. Each module was assigned to one of the four variable positions by its profile columns; at exon 17 the modules are the distinct exons carrying a transmembrane helix (a 19-residue Kyte–Doolittle window averaging at least 1.6). A module was counted as split by an intron only when it owned all of its exons, none shared with another module or the constitutive exons, and every internal gap was at least 40 nt; shorter gaps were merged. Counted modules also had internal introns of at most 5 kb and a coding length 0.7–1.4 times the median of the array’s single-exon modules. Modules were compared with RefSeq in the 75 genomes with a RefSeq annotation of the locus, and were considered exact when both ends matched a RefSeq coding exon. An *sDscam* array is an *sDscam* gene copy with at least two intact alternative N-terminal modules; its modules are these and the base’s N-terminal module, and its constitutive exons those shared by all its intact coding paths. Public *Folsomia candida* RNA-seq (Supplementary Table 1) was mapped to the genome: Illumina runs from 13 BioProjects, including a 15-sample developmental series from egg to adult, with STAR^58^, supplied with the RefSeq and predicted junctions of the locus, and one Oxford Nanopore run with minimap2 in splice mode^59^. A module was supported when uniquely mapped short reads spanned each of its junctions, or when one long read carried all of them at the exact splice sites. Support was also scored under a stricter short-read rule, counting only reads from runs in which the junction had no multimapping reads and an anchor of at least 12 nt; five Illumina runs were also mapped without supplied junctions, and the Nanopore alignments used no supplied junctions. Under the stricter rule or a Nanopore full path, 43 of 44 modules and all eight multi-exon modules remain supported (Supplementary Table 1). For seven further springtail species, five decapods, nine insects and the barnacle *Capitulum mitella*, public RNA-seq and long-read data were aligned, without supplied junctions, to the *Dscam1* locus with 50–150 kb of flanking sequence (decapods, the *Dscam1* chromosome) with STAR^58^ and minimap2^59^, and reads across the internal introns of multi-exon modules were counted; uniquely mapped reads are unique within the aligned region, and a long read supported an intron when its splice junction lay within 3 nt (PacBio) or 6 nt (Nanopore) of the intron’s ends (Supplementary Table 1). The *C. mitella* exon 9 module split by a 46-nt gap was not counted as multi-exon: its reads carry the module as one continuous exon, with a short indel relative to the assembly. For beetle gustatory receptor arrays, 16 public RNA-seq runs of *T. castaneum* were aligned with STAR^58^, supplied with the module junctions, to the array with 150 kb of flanking sequence, and one PacBio run of *P. qingyu* with minimap2^59^ in splice mode; a module was supported by uniquely mapped reads (unique within the aligned region) joining it to the shared exons, and under the stricter rule by such reads from runs without multimapping reads on the junction and with an anchor of at least 12 nt.

### Clustered protocadherin analysis

Protocadherin loci were taken from the clustered protocadherin runs of 122 vertebrate genomes. A clustered region is a chain of loci on one scaffold separated by gaps of at most 200 kb that holds an α, γ, ν or μ array or at least five intact units; loci outside such regions were excluded. Subclusters are SAPPHYRE’s reference groups (α, β, γ, δ, ε, ν and μ). A unit is one module of an array, or a locus without modules; its variable exon is its longest exon. Lineage values are medians over genomes. The three cyclostome genomes, which lack the cluster^33^, were excluded, leaving 119 genomes. Analyses of conservation and constraint (δ-like motif and profile scores, conversion windows, the promoter element, recent duplicates and disabled exons) left out the genomes descended from a whole-cluster duplication (34 genomes: all teleosts, the sturgeon, the paddlefish and *Xenopus laevis*) and the γ exons of four frogs with two γ arrays, because duplicated copies may no longer be under the same constraint; the subcluster census, the exon tree and the orthology groups used all 119 genomes. With all genomes included, the results were the same (Supplementary Methods Section 9.3).

Variable exons were ranked by distance from the constitutive exons of their array. EC1–EC3 sequences of all variable exons, with labeled references and 16 non-clustered outgroups, were aligned with FAMSA, and a tree was inferred with VeryFastTree (LG+Γ)^60^; on a 1,113-sequence subset, IQ-TREE (LG+F+G4)^57^ gave the same conserved or non-conserved call for 784 of 798 exons. An exon was conserved when an ancestral clade with SH-like support of at least 0.95 held at most two exons per cluster copy and spanned at least three of five bony vertebrate lineages (mammals, birds, squamates, teleosts, bichirs) or all three cartilaginous lineages (chimaeras, sharks, rays); the rest were non-conserved. Exons whose EC1–EC3 region was shorter than 200 residues or that carried more than one stop codon were excluded. In 11 arrays from five species pairs (the teleost pair was left out with the duplicated-cluster genomes), exons with a reciprocal-best ortholog were compared in 30-column windows with neighboring paralogs and with paralogs at least five ranks away; a hit is a window in which the paralog is at least 0.10 more identical than the ortholog. Similarity to δ was measured as each exon’s best-scoring reference family and as EC1–EC3 identity to the δ exon. The δ form of the promoter block was called when the best match within 2 kb upstream of the exon to the 28 bp block of the *Scyliorhinus torazame* δ1 exon had at most eight mismatches and fewer than the best match to the array form of the block. The 13-bp motif was called when a window starting 27–30 bp before the block’s CGCT box was at most three mismatches from GTGCAGTTATTGG (0.06% of shuffled windows). An array exon was recently duplicated when its parent clade in the all-vertebrate tree held exons of its own genome only. Full detail is in Supplementary Methods Section 9.3.

### Array anchoring tests

Beetle odorant and gustatory receptor arrays were paired with orthologous arrays in related beetles (1,167 pairs from 28 beetle families; 573 arrays with 7,937 intact and 551 disabled modules). Module proteins were compared by global alignment with free end gaps (BLOSUM62, gap opening −10, extension −1), with identity taken over at least 30 aligned pairs. A module was a conserved ortholog when it and a module of the partner array were mutual best cross-species matches and closer to each other than either was to its best paralog in its own array. An array’s anchor was an end module, next to the constitutive exons or at the far end, that was a conserved ortholog of an end module of the partner array; the anchor end was the end supported by most of the array’s pairs, and arrays with tied ends were left out (291 anchored arrays, 79 ambiguous). Modules between the two end modules of an array are interior modules. Recent duplicates were mutual best paralogs within an array at least 80% identical; their adjacency was compared with that of random module pairs in the same arrays, and the share of anchors in such pairs with that of interior modules that were also conserved orthologs (one-sided Fisher’s exact test). Anchors and these interior modules meet the same orthology condition, so the comparison does not depend on the anchor definition. The adjacency of recent duplicates does not use the anchors, and the disabled-module test uses them only to locate the anchored end. Disabled modules (frameshift or premature stop codon) were counted beyond the anchor and beyond the opposite end, against 1/(n + 1) per end for an array of n intact modules. In clustered protocadherins, recent pairs were within-genome sister exons in the EC1–EC3 tree, disabled exons were taken from the arrays of Extended Data Fig. 2e with at least three intact exons (147 arrays in 83 genomes), and the anchor was placed at the constitutive-exon end in α and γ arrays and at the far end in ν arrays. To count array origins, one genome per beetle family (56 families) contributed all its intact gustatory receptor copies; their C-terminal 220 residues were aligned with FAMSA^52^, a tree was inferred with VeryFastTree^60^ (LG + Γ), and array presence was mapped onto the midpoint-rooted tree by Sankoff parsimony with a gain cost of one to three times the loss cost. *Dscam1* exon 4, 6 and 9 arrays and chelicerate sDscam 5′ arrays from the 306 arthropod genomes were tested in the same way, each *Dscam1* array paired with the three most similar arrays of its order and sDscam arrays paired within orders by their shared C-terminal protein. Controls and further sensitivity analyses are in Supplementary Methods Section 9.4.

### Software and reproducibility

SAPPHYRE is implemented in Python (3.10–3.14), with computationally intensive stages in the sapphyre_tools Rust library (0.13.28) exposed through PyO3. Intermediate data persist in compressed RocksDB stores. External tools are DIAMOND v2.2.9^50^, BATH v2.0^51^ and, for iterative refinement only, HMMER v3.4^56^, with FAMSA through pyfamsa^52^. Analyses reported here used SAPPHYRE 0.12.1 on an AMD Ryzen Threadripper 3990X (64 cores) with 256 GB RAM, using 32 processes per genome in the single-copy workflow and 8 in the multi-copy workflow.

### Use of large language models

Claude (Anthropic), through Claude Code, assisted the authors in writing and revising code and tests for SAPPHYRE and sapphyre_tools, writing analysis and figure scripts, running analyses specified by the authors and editing manuscript text; Gemini (Google) and ChatGPT (OpenAI) were used to review manuscript drafts. The authors designed the software and analyses, directed and reviewed all code, results and text, and take full responsibility for them.

## Code availability

SAPPHYRE is available under the GNU General Public License v3.0 or later at https://github.com/kevinmoran1988/SAPPHYRE and from PyPI (https://pypi.org/project/sapphyre/). Version 0.12.1, used here, is archived at Zenodo (https://doi.org/10.5281/zenodo.24793995).

## Data availability

Reference orthosets, per-genome SAPPHYRE outputs and the tables behind each figure are available at Zenodo (https://doi.org/10.5281/zenodo.24851464).

## Supporting information

RNA support for multi-exon Dscam1 modules, the Na+/K+-ATPase alpha site A pair and beetle gustatory receptor arrays

Candidate modules in 122 vertebrate genomes

Candidate modules in 306 arthropod genomes

Candidate modules in 450 beetle genomes

## Acknowledgments

This work was supported by Agriculture and Agri-Food Canada and a Natural Sciences and Engineering Research Council of Canada Discovery Grant to J.H.S., and by US National Science Foundation grants DEB-2110053 and MRI-2318210 to D.D.M. We thank Benjamin Buchfink, who maintains DIAMOND, and Genevieve Krause and Travis Wheeler, who maintain BATH. We thank Spandana Bharadwaj and Mathew Price for testing early versions of SAPPHYRE. We thank Chubak Bidpaa and GitHub user bicobus for early contributions to the SAPPHYRE code.

## Author contributions

K.M.M. conceived and designed the study, designed SAPPHYRE, directed its development and contributed to its code, assembled the genome datasets, performed the analyses and validation, developed the evolutionary hypotheses, and prepared the manuscript. A.J.P. led the coding of SAPPHYRE and contributed to sapphyre_tools. M.D.V. contributed to the coding of SAPPHYRE and led the coding of sapphyre_tools. R.F.M., C.M. and D.D.M. advised on the development of SAPPHYRE. C.M. contributed to the study design and the reference panel. D.D.M. contributed to the design of the study, proposed analyses and validation strategies, contributed to the interpretation of results and the development of evolutionary hypotheses, and substantially revised the manuscript. J.H.S. and D.D.M. supervised the project and acquired funding. All authors reviewed and edited the manuscript.

## Competing interests

The authors declare no competing interests.

## Additional information

Supplementary Information is available for this paper. Correspondence and requests for materials should be addressed to K.M.M.

## Extended Data figure legends

**Extended Data Fig. 1 | Carbon-A recovery of intact SAPPHYRE copies by beetle family.** Share of intact SAPPHYRE copies overlapped by a Carbon-A model, for beetle families with at least three genomes (184 of the 216 genomes; genomes per family in parentheses). **a**, Odorant receptors (blue) and gustatory receptors (red). **b**, Cytochrome P450s by clan (CYP2, CYP3, CYP4 and mitochondrial); the axis starts at 86%.

**Extended Data Fig. 2 | Pseudogenic copies. a**, Pseudogenic copies per genome by family in 306 arthropod, 450 beetle and 122 vertebrate genomes; bars, medians; diamonds, pooled rates with 95% confidence intervals for families with about one copy per genome; gray, conserved single-copy orthologs. **b**, Each genome’s family rate against its conserved single-copy ortholog rate; dashed line, equal rates. **c**, RefSeq annotation overlapping each SAPPHYRE copy in 204 genomes run on their RefSeq assemblies, by SAPPHYRE status and lesion type: RefSeq pseudogene or RefSeq model whose protein was modified relative to the genome (RefSeq also records a lesion), unpatched RefSeq coding model, or no RefSeq model. **d**, The same for pseudogenic copies by family. **e**, Arrays with at least one alternative module carrying a frameshift or premature stop beside intact modules. Protocadherin arrays exclude genomes descended from a cluster duplication (Methods). Arrays here are loci with at least two intact coding paths and an intact base path, without artifact rows or modules that encode the same protein as another, so the denominators differ slightly from the loci with modules of Fig. 3a. **f**,**g**, Intact and disabled modules along two arrays; in f, two of the 191 intact modules encode the same protein.

**Extended Data Fig. 3 | Accuracy against RefSeq in 84 arthropod genomes.** Share of predicted splice sites (a), internal exons (b), first and last exons (c) and complete coding sequences (d) that match RefSeq exactly, per genome. Dev., the four development genomes used for tuning; held-out genomes are grouped by whether the species (Species), only its genus (Genus) or neither (Neither) contributed proteins to the arthropoda_odb12 reference panel. Genomes in parentheses; bars, medians. Blue, Holometabola (48 genomes); orange, other arthropods (36). Every genome with at least 80% of first and last exons matching is holometabolan.

**Extended Data Fig. 4 | Lengths and positions of introns in multi-exon modules. a**, Length of each intron inside a two or three exon module that occupies the same array position as a single-exon module, by gene group and by the module’s position in the protein (N-terminal, internal or C-terminal) (dots; bars, median and interquartile range; numbers, introns); dashed line, 250 nt. *Dscam1* shows the 78 introns of the 66 modules counted in the text (Fig. 4a); other groups show introns of at least 40 nt. **b**, *Dscam1* exon 9 arrays of 12 springtails and four insects, modules in genomic order (5′ to 3′), showing where multi-exon modules lie in each array and where their introns fall. Each box is one module’s coding sequence, colored by its number of exons; the exons of multi-exon modules are drawn apart, each to scale with its coding length, and joined over each intron of at least 40 nt (introns not to scale), with the intron length (nt) above. Dots, multi-exon modules with RNA-seq reads spanning every internal intron. **c**, *Dscam1* exon 4 arrays of the three springtails with multi-exon modules at exon 4, drawn as in b.

**Extended Data Fig. 5 | sDscam genes in four chelicerates.** Each track is one sDscam gene, drawn 5′ to 3′ with exon widths to scale and introns not to scale (the exons of a module joined by a line; modules numbered in order; //, break before the constitutive exons; gene length and scaffold at right), two genes each from *Tachypleus tridentatus* (Xiphosura), *Euscorpius feti* (Scorpiones), *Parasteatoda tepidariorum* (Araneae) and *Amblyomma americanum* (Ixodida). Blue, alternative 5′ modules of one exon; green, of three exons; orange, of two exons; gray, constitutive exons shared by all isoforms. Headers give the sDscam genes per genome, by module type, and how many lie in tandem blocks. Published sDscam 5′ modules have two (α) or four (β) exons^30^; the reconstructed modules have one exon fewer because the short 5′ leader exon is not recovered by protein-profile alignment.

**Extended Data Fig. 6 | Paralog homogenization in protocadherin arrays.** Percentage of 30-column windows in which identity to a same-species paralog exceeds identity to the reciprocal-best ortholog by at least 0.10, by extracellular cadherin domain (EC1–EC6), in 11 protocadherin arrays from five species pairs without duplicated clusters; neighboring paralogs are one position apart, distant paralogs at least five. No window of a conserved exon exceeded the threshold.

**Extended Data Fig. 7 | The promoter element in protocadherin clusters. a**, The element by group, from 30 bp before the CGCT box to the upstream ATG. It comprises the 28-bp block of b (CGCT box to ATG), the 27-bp element of elephant shark ε and μ exons (from 10 bp before the CGCT box; 17 bp shared with the block) and a 13-bp motif 27–30 bp before the CGCT box. For each exon, the best match to the block at the element’s position (as in b, without the mismatch cutoff), extended 30 bp 5′, is shown as the consensus with lineages weighted equally; numbers, exons with a called start codon (lineages). Other γ exons are drawn for mammals and for bichirs, gars and coelacanth; those of birds, reptiles, amphibians and lungfish (161) are counted in the text but not drawn. Top, the array form (5′ of the block, the consensus of other ε and μ exons) and the δ form (the catshark δ1 sequence; 5′ of the block, one sequence, not a consensus). Gray, letters shared by both forms; black and blue, δ-form and array-form letters where the forms differ; pale, other letters; dots, no consensus; large letters, conserved; small, weakly conserved; bold, δ1, δ genes and δ-like conserved exons. **b**, Share of exons with the 28-bp block at its position, 100–450 bp before the coding start, scored on the 24 positions shared by the two forms (at most eight mismatches), and lean toward the δ form (matches to the δ minus the array form at the four differing positions, beyond the expectation from local base composition; mean over lineages with 95% bootstrap interval, for groups with copies in at least three lineages). Black and bold, δ1, δ genes and δ-like conserved exons; blue, other exons.

**Extended Data Fig. 8 | Arrays of alternative N-terminal modules. a**, Modules per array by gene family and dataset (arrays in parentheses): 2, 3–5, 6–20 and more than 20. **b**, Genomic span of each array’s modules; box, 25th–75th percentiles; whiskers, 10th–90th; bar and number, median. The 34 P450 arrays of the 25 beetle genomes that belong to both sets appear in both P450 rows, and the two Na^+^/K^+^-ATPase α arrays are not shown, so the rows sum to 9,586 rather than 9,554.

**Extended Data Fig. 9 | The 191-module gustatory receptor array of *Tachinus rufipes* (Coleoptera: Staphylinidae). a**, OZ010744.1 from 14.15 to 16.25 Mb: other Bitter3 copies (plus strand above, minus below; last exon of intact copies in sky blue), the array’s intact (dark blue) and pseudogenic (white) modules and its shared C-terminal exon, and six-frame scores for the gustatory receptor C-terminal motif (blue, hits scoring above 20; terminal exons scored 28–64; dashed line, highest score in shuffled sequence, −14.9). Two weak hits inside the array (−11.0 within a module’s exon; −9.3 in a frame with a stop codon) exceed the shuffled maximum but remain far below the scores of terminal exons. **b**, The 3′ end of the array (gray band in a): modules joined to the shared C-terminal exon.

**Extended Data Fig. 10 | Pairing substrate and anchor turnover in beetle chemoreceptor arrays. a**, Neighboring module pairs in 291 anchored beetle chemoreceptor arrays that share an identical stretch of at least 30 nt in their 300-bp flanks (same side) or of at least 50 nt in the modules, by pair class: the anchor and its neighbor; an interior module that is a conserved ortholog in at least one comparison and its neighbor; the module at the open end and its neighbor; other alternative modules. **b**, Orthologous beetle array pairs in which both arrays are anchored but at different ends, by the number of modules in the larger array (pairs in parentheses).

## Notes

https://doi.org/10.5281/zenodo.24851464

https://doi.org/10.5281/zenodo.24793995

### Competing Interest Statement

The authors have declared no competing interest.

