## Extended Data Figs 1-10 for "Evolutionary diversity of mutually exclusive coding architectures in animal genomes"

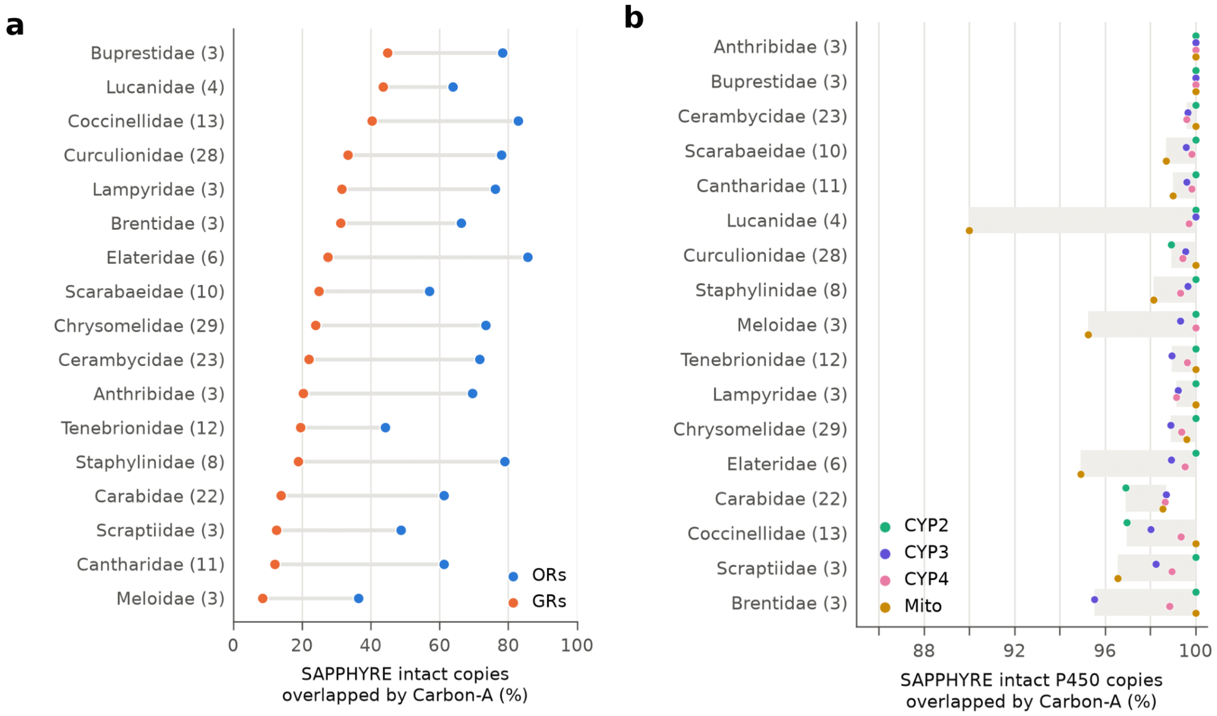


**Extended Data Fig. 1 | Carbon-A recovery of intact SAPPHYRE copies by beetle family.** Share of intact SAPPHYRE copies overlapped by a Carbon-A model, for beetle families with at least three genomes (184 of the 216 genomes; genomes per family in parentheses). **a**, Odorant receptors (blue) and gustatory receptors (red). **b**, Cytochrome P450s by clan (CYP2, CYP3, CYP4 and mitochondrial); the axis starts at 86%.

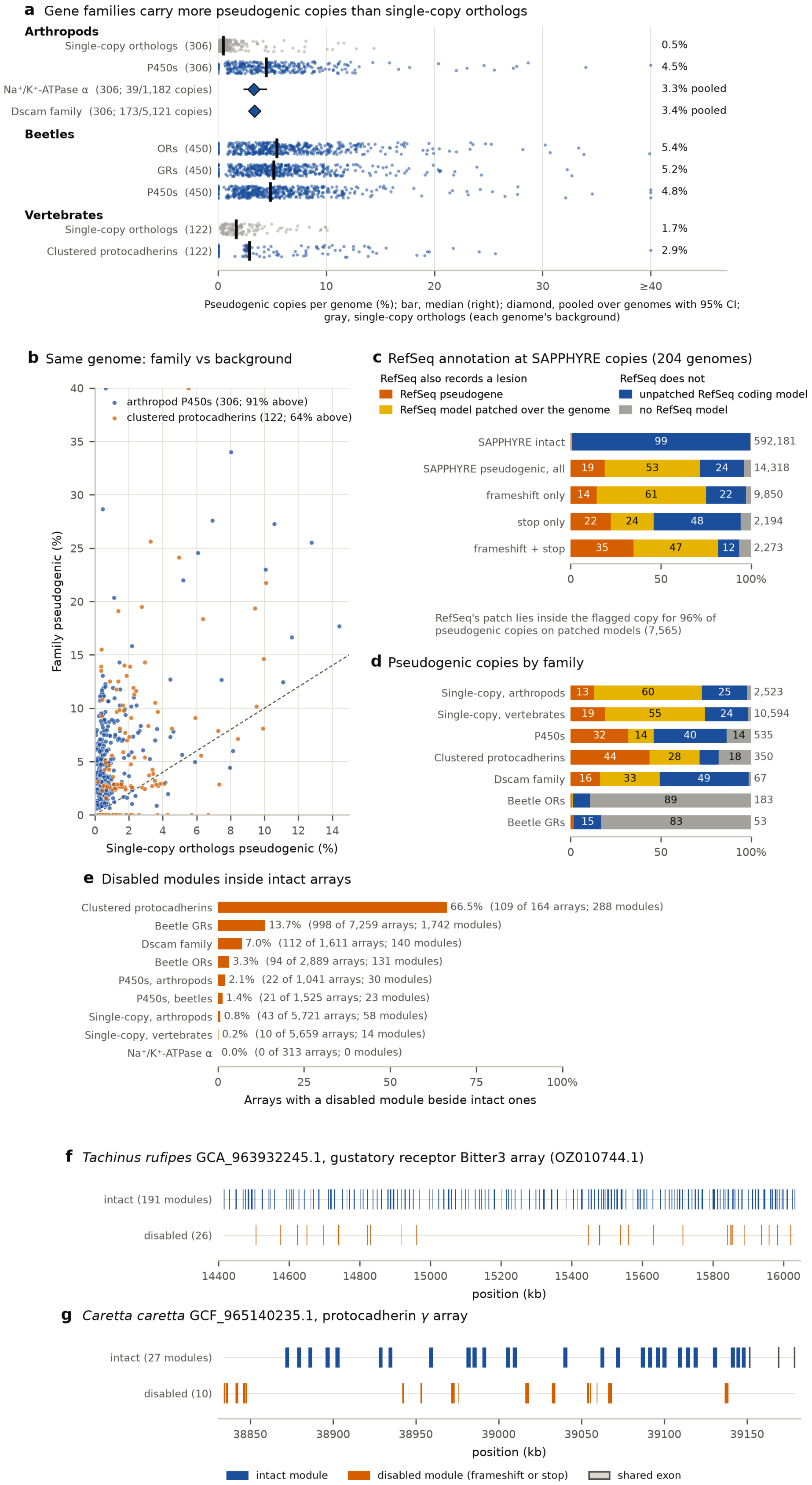

a Gene families carry more pseudogenic copies than single-copy orthologs
Arthropods
Single-copy orthologs (306) 0.5%
P450s (306) 4.5%
$Na^+/K^+$-ATPase α (306; 39/1,182 copies) 3.3% pooled
Dscam family (306; 173/5,121 copies) 3.4% pooled
Beetles
ORs (450) 5.4%
GRs (450) 5.2%
P450s (450) 4.8%
Vertebrates
Single-copy orthologs (122) 1.7%
Clustered protocadherins (122) 2.9%
0 10 20 30 ≥40
Pseudogenic copies per genome (%); bar, median (right); diamond, pooled over genomes with 95% CI; gray, single-copy orthologs (each genome's background)
b Same genome: family vs background
arthropod P450s (306; 91% above)
clustered protocadherins (122; 64% above)
Family pseudogenic (%)
0 5 10 15 20 25 30 35 40
Single-copy orthologs pseudogenic (%)
0 2 4 6 8 10 12 14
c RefSeq annotation at SAPPHYRE copies (204 genomes)
RefSeq also records a lesion
RefSeq pseudogene
RefSeq model patched over the genome
RefSeq does not
unpatched RefSeq coding model
no RefSeq model
SAPPHYRE intact 99 592,181
SAPPHYRE pseudogenic, all 19 53 24 14,318
frameshift only 14 61 22 9,850
stop only 22 24 48 2,194
frameshift + stop 35 47 12 2,273
0 50 100%
RefSeq's patch lies inside the flagged copy for 96% of pseudogenic copies on patched models (7,565)
d Pseudogenic copies by family
Single-copy, arthropods 13 60 25 2,523
Single-copy, vertebrates 19 55 24 10,594
P450s 32 14 40 14 535
Clustered protocadherins 44 28 18 350
Dscam family 16 33 49 67
Beetle ORs 89 183
Beetle GRs 15 83 53
0 50 100%
e Disabled modules inside intact arrays
Clustered protocadherins 66.5% (109 of 164 arrays; 288 modules)
Beetle GRs 13.7% (998 of 7,259 arrays; 1,742 modules)
Dscam family 7.0% (112 of 1,611 arrays; 140 modules)
Beetle ORs 3.3% (94 of 2,889 arrays; 131 modules)
P450s, arthropods 2.1% (22 of 1,041 arrays; 30 modules)
P450s, beetles 1.4% (21 of 1,525 arrays; 23 modules)
Single-copy, arthropods 0.8% (43 of 5,721 arrays; 58 modules)
Single-copy, vertebrates 0.2% (10 of 5,659 arrays; 14 modules)
$Na^+/K^+$-ATPase α 0.0% (0 of 313 arrays; 0 modules)
0 25 50 75 100%
Arrays with a disabled module beside intact ones
f *Tachinus rufipes* GCA_963932245.1, gustatory receptor Bitter3 array (OZ010744.1)
intact (191 modules)
disabled (26)
14400 14600 14800 15000 15200 15400 15600 15800 16000
position (kb)
g *Caretta caretta* GCF_965140235.1, protocadherin $\gamma$ array
intact (27 modules)
disabled (10)
38850 38900 38950 39000 39050 39100 39150
position (kb)
intact module
disabled module (frameshift or stop)
shared exon

**Extended Data Fig. 2 | Pseudogenic copies.** **a**, Pseudogenic copies per genome by family in 306 arthropod, 450 beetle and 122 vertebrate genomes; bars, medians; diamonds, pooled rates with 95% confidence intervals for families with about one copy per genome; gray, conserved single-copy orthologs. **b**, Each genome's family rate against its conserved single-copy ortholog rate; dashed line, equal rates. **c**, RefSeq annotation overlapping each SAPPHYRE copy in 204 genomes run on their RefSeq assemblies, by SAPPHYRE status and lesion type: RefSeq pseudogene or RefSeq model whose protein was modified relative to the genome (RefSeq also records a lesion), unpatched RefSeq coding model, or no RefSeq model. **d**, The same for pseudogenic copies by family. **e**, Arrays with at least one alternative module carrying a frameshift or premature stop beside intact modules. Protocadherin arrays exclude genomes descended from a cluster duplication (Methods). Arrays here are loci with at least two intact coding paths and an intact base path, without artifact rows or modules that encode the same protein as another, so the denominators differ slightly from the loci with modules of Fig. 3a. **f**,**g**, Intact and disabled modules along two arrays; in f, two of the 191 intact modules encode the same protein.

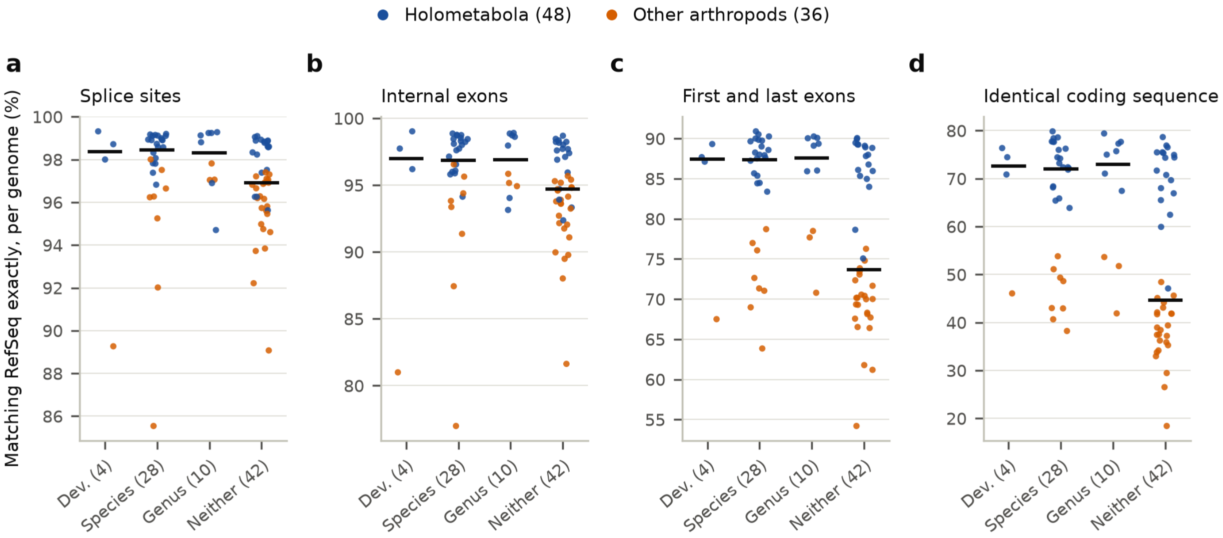


**Extended Data Fig. 3 | Accuracy against RefSeq in 84 arthropod genomes.** Share of predicted splice sites (a), internal exons (b), first and last exons (c) and complete coding sequences (d) that match RefSeq exactly, per genome. Dev., the four development genomes used for tuning; held-out genomes are grouped by whether the species (Species), only its genus (Genus) or neither (Neither) contributed proteins to the arthropoda_odb12 reference panel. Genomes in parentheses; bars, medians. Blue, Holometabola (48 genomes); orange, other arthropods (36). Every genome with at least 80% of first and last exons matching is holometabolan.

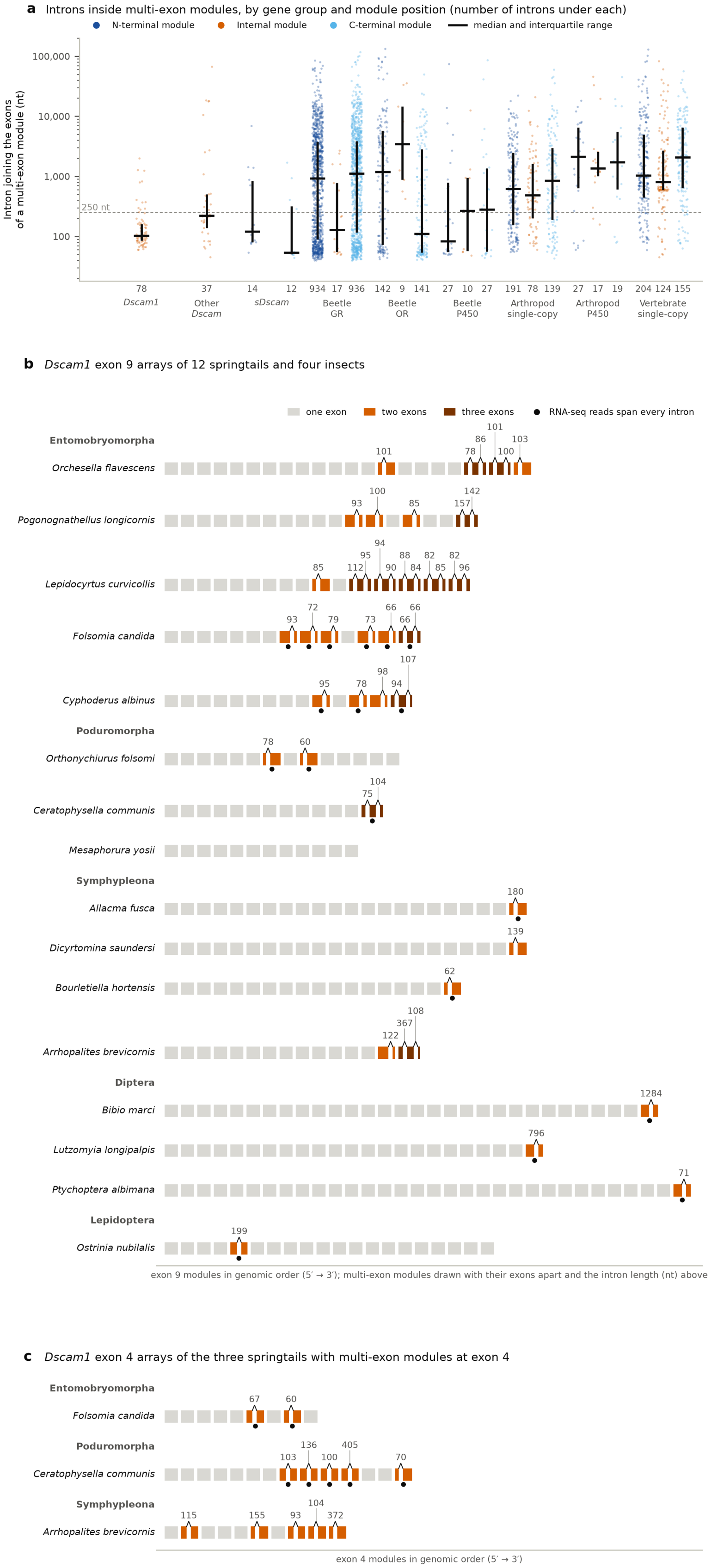

**a** Introns inside multi-exon modules, by gene group and module position (number of introns under each)
N-terminal module
Internal module
C-terminal module
median and interquartile range
Intron joining the exons of a multi-exon module (nt)
100,000
10,000
1,000
100
250 nt
78 *Dscam1*
37 Other *Dscam*
14 12 *sDscam*
934 17 936 Beetle GR
142 9 141 Beetle OR
27 10 27 Beetle P450
191 78 139 Arthropod single-copy
27 17 19 Arthropod P450
204 124 155 Vertebrate single-copy
**b** *Dscam1* exon 9 arrays of 12 springtails and four insects
one exon
two exons
three exons
RNA-seq reads span every intron
**Entomobryomorpha**
*Orchesella flavescens* 101 78 86 101 100 103
*Pogonognathellus longicornis* 93 100 85 157 142
*Lepidocyrtus curvicollis* 85 112 95 94 90 88 84 82 85 82 96
*Folsomia candida* 93 72 79 73 66 66 66
*Cyphoderus albinus* 95 78 98 94 107
**Poduromorpha**
*Orthonychiurus folsomi* 78 60
*Ceratophysella communis* 75 104
*Mesaphorura yosii*
**Symphypleona**
*Allacma fusca* 180
*Dicyrtomina saundersi* 139
*Bourletiella hortensis* 62
*Arrhopalites brevicornis* 122 367 108
**Diptera**
*Bibio marci* 1284
*Lutzomyia longipalpis* 796
*Ptychoptera albimana* 71
**Lepidoptera**
*Ostrinia nubilalis* 199
exon 9 modules in genomic order (5′ → 3′); multi-exon modules drawn with their exons apart and the intron length (nt) above
**c** *Dscam1* exon 4 arrays of the three springtails with multi-exon modules at exon 4
**Entomobryomorpha**
*Folsomia candida* 67 60
**Poduromorpha**
*Ceratophysella communis* 103 136 100 405 70
**Symphypleona**
*Arrhopalites brevicornis* 115 155 93 104 372
exon 4 modules in genomic order (5′ → 3′)

**Extended Data Fig. 4 | Lengths and positions of introns in multi-exon modules.** **a**, Length of each intron inside a two or three exon module that occupies the same array position as a single-exon module, by gene group and by the module's position in the protein (N-terminal, internal or C-terminal) (dots; bars, median and interquartile range; numbers, introns); dashed line, 250 nt. Dscam1 shows the 78 introns of the 66 modules counted in the text (Fig. 4a); other groups show introns of at least 40 nt. **b**, *Dscam1* exon 9 arrays of 12 springtails and four insects, modules in genomic order (5′ to 3′), showing where multi-exon modules lie in each array and where their introns fall. Each box is one module's coding sequence, colored by its number of exons; the exons of multi-exon modules are drawn apart, each to scale with its coding length, and joined over each intron of at least 40 nt (introns not to scale), with the intron length (nt) above. Dots, multi-exon modules with RNA-seq reads spanning every internal intron. **c**, *Dscam1* exon 4 arrays of the three springtails with multi-exon modules at exon 4, drawn as in b.

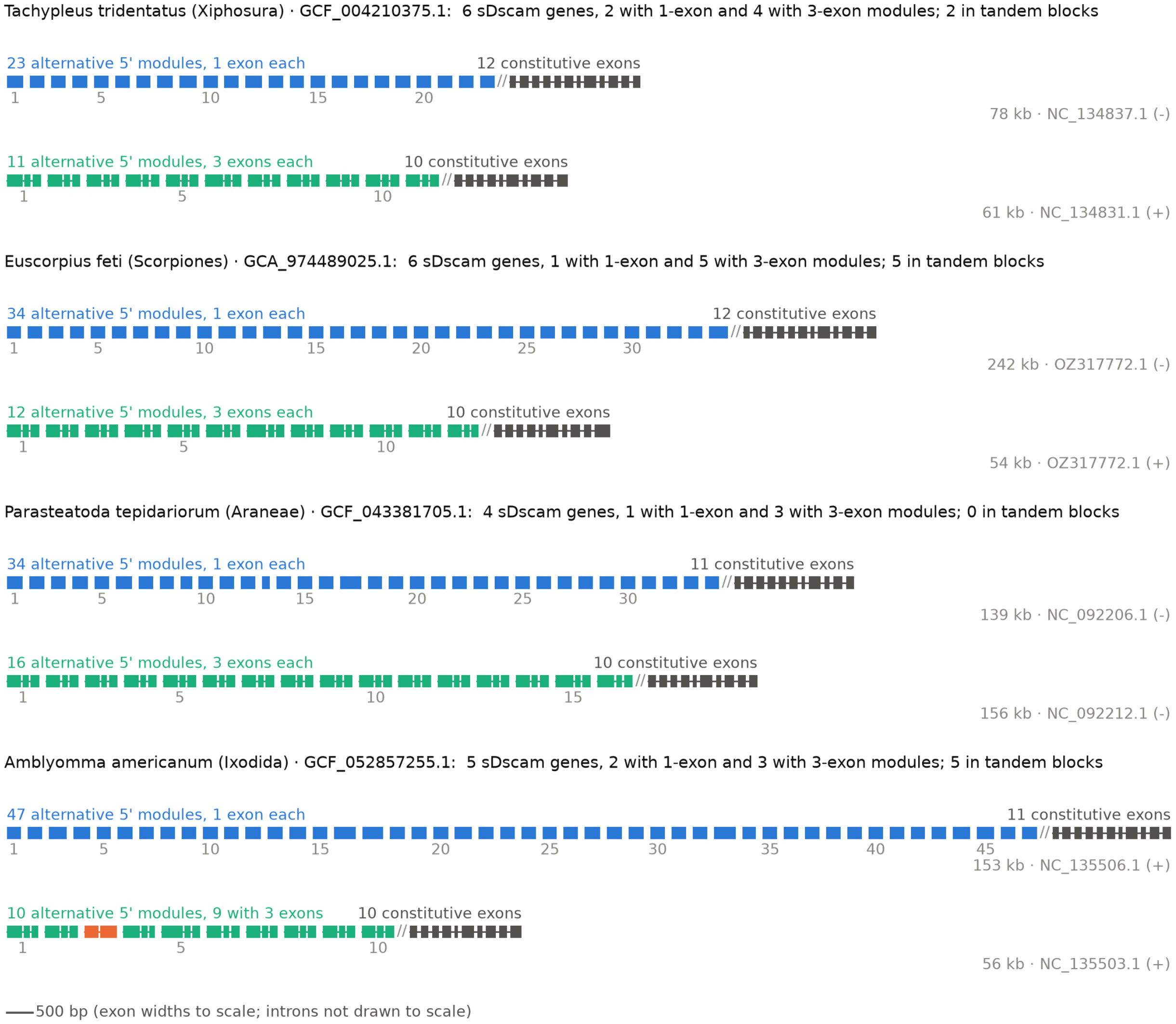


**Extended Data Fig. 5 | sDscam genes in four chelicerates.** Each track is one sDscam gene, drawn 5′ to 3′ with exon widths to scale and introns not to scale (the exons of a module joined by a line; modules numbered in order; //, break before the constitutive exons; gene length and scaffold at right), two genes each from *Tachypleus tridentatus* (Xiphosura), *Euscorpius feti* (Scorpiones), *Parasteatoda tepidariorum* (Araneae) and *Amblyomma americanum* (Ixodida). Blue, alternative 5′ modules of one exon; green, of three exons; orange, of two exons; gray, constitutive exons shared by all isoforms. Headers give the sDscam genes per genome, by module type, and how many lie in tandem blocks. Published sDscam 5′ modules have two (α) or four (β) exons[30]; the reconstructed modules have one exon fewer because the short 5′ leader exon is not recovered by protein-profile alignment.

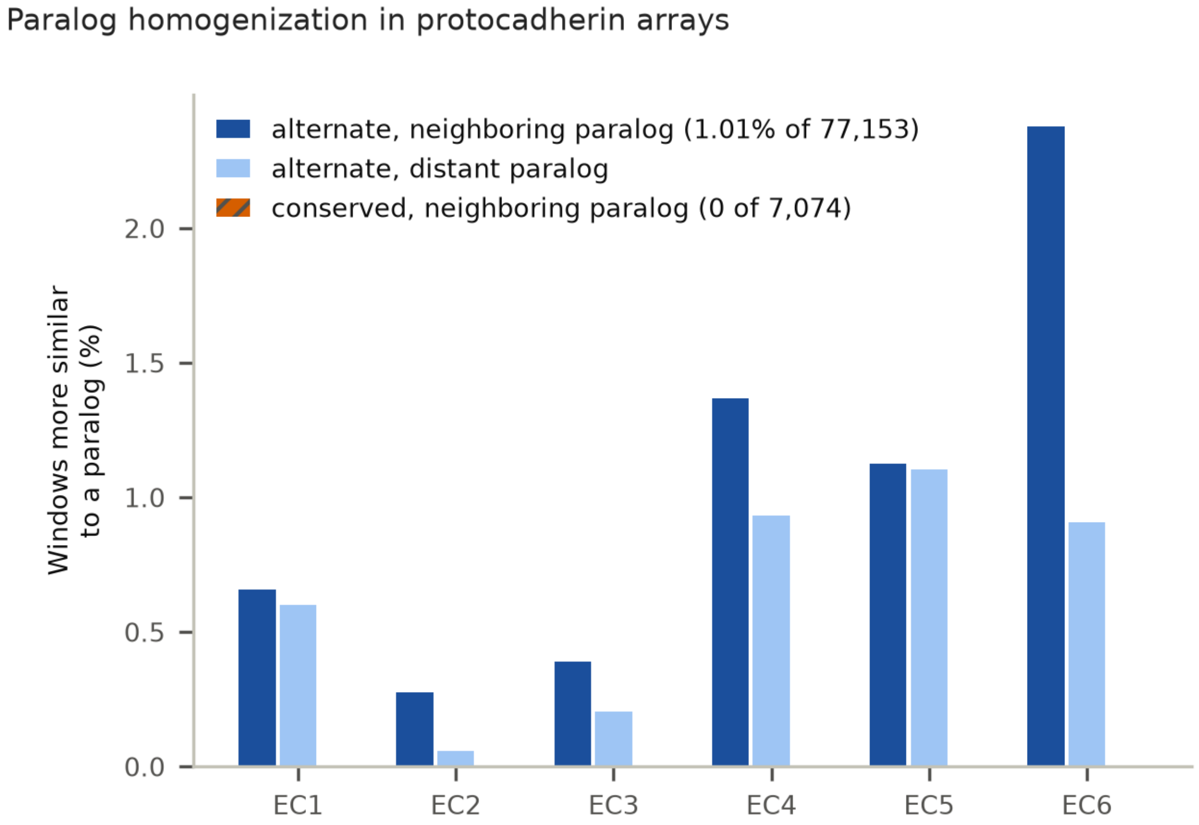


**Extended Data Fig. 6 | Paralog homogenization in protocadherin arrays.** Percentage of 30-column windows in which identity to a same-species paralog exceeds identity to the reciprocal-best ortholog by at least 0.10, by extracellular cadherin domain (EC1–EC6), in 11 protocadherin arrays from five species pairs without duplicated clusters; neighboring paralogs are one position apart, distant paralogs at least five. No window of a conserved exon exceeded the threshold.

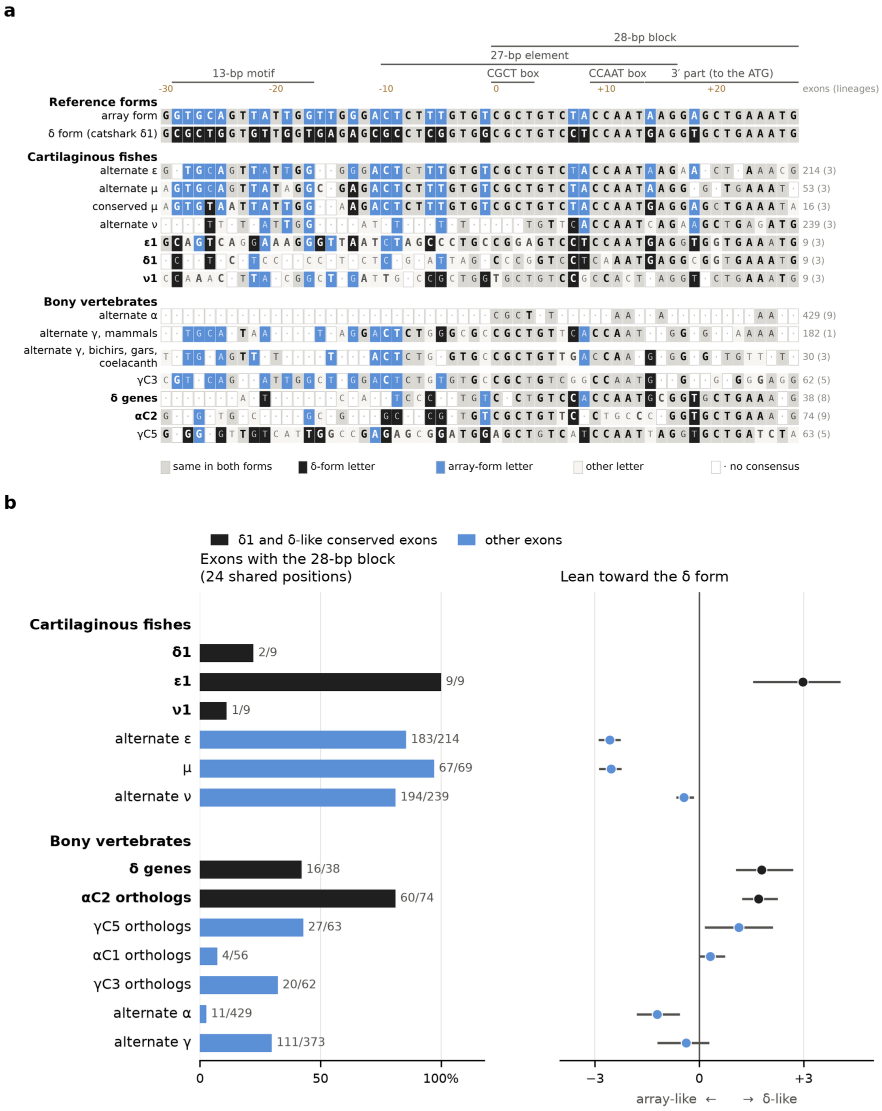



**Extended Data Fig. 7 | The promoter element in protocadherin clusters. a**, The element by group, from 30 bp before the CGCT box to the upstream ATG. It comprises the 28-bp block of b (CGCT box to ATG), the 27-bp element of elephant shark ε and μ exons (from 10 bp before the CGCT box; 17 bp shared with the block) and a 13-bp motif 27–30 bp before the CGCT box. For each exon, the best match to the block at the element's position (as in b, without the mismatch cutoff), extended 30 bp 5′, is shown as the consensus with lineages weighted equally; numbers, exons with a called start codon (lineages). Other γ exons are drawn for mammals and for bichirs, gars and coelacanth; those of birds, reptiles, amphibians and lungfish (161) are counted in the text but not drawn. Top, the array form (5′ of the block, the consensus of other ε and μ exons) and the δ form (the catshark δ1 sequence; 5′ of the block, one sequence, not a consensus). Gray, letters shared by both forms; black and blue, δ-form and array-form letters where the forms differ; pale, other letters; dots, no consensus; large letters, conserved; small, weakly conserved; bold, δ1, δ genes and δ-like conserved exons. **b**, Share of exons with the 28-bp block at its position, 100–450 bp before the coding start, scored on the 24 positions shared by the two forms (at most eight mismatches), and lean toward the δ form (matches to the δ minus the array form at the four differing positions, beyond the expectation from local base composition; mean over lineages with 95% bootstrap interval, for groups with copies in at least three lineages). Black and bold, δ1, δ genes and δ-like conserved exons; blue, other exons.

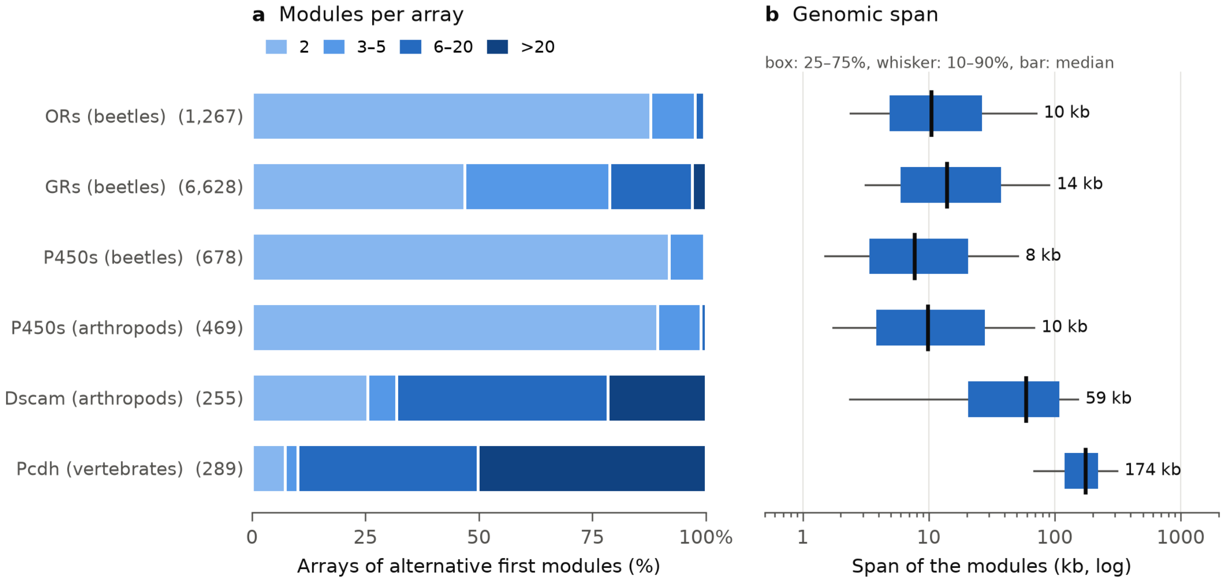


**Extended Data Fig. 8 | Arrays of alternative N-terminal modules. a**, Modules per array by gene family and dataset (arrays in parentheses): 2, 3–5, 6–20 and more than 20. **b**, Genomic span of each array's modules; box, 25th–75th percentiles; whiskers, 10th–90th; bar and number, median. The 34 P450 arrays of the 25 beetle genomes that belong to both sets appear in both P450 rows, and the two $Na+/K+$-ATPase α arrays are not shown, so the rows sum to 9,586 rather than 9,554.

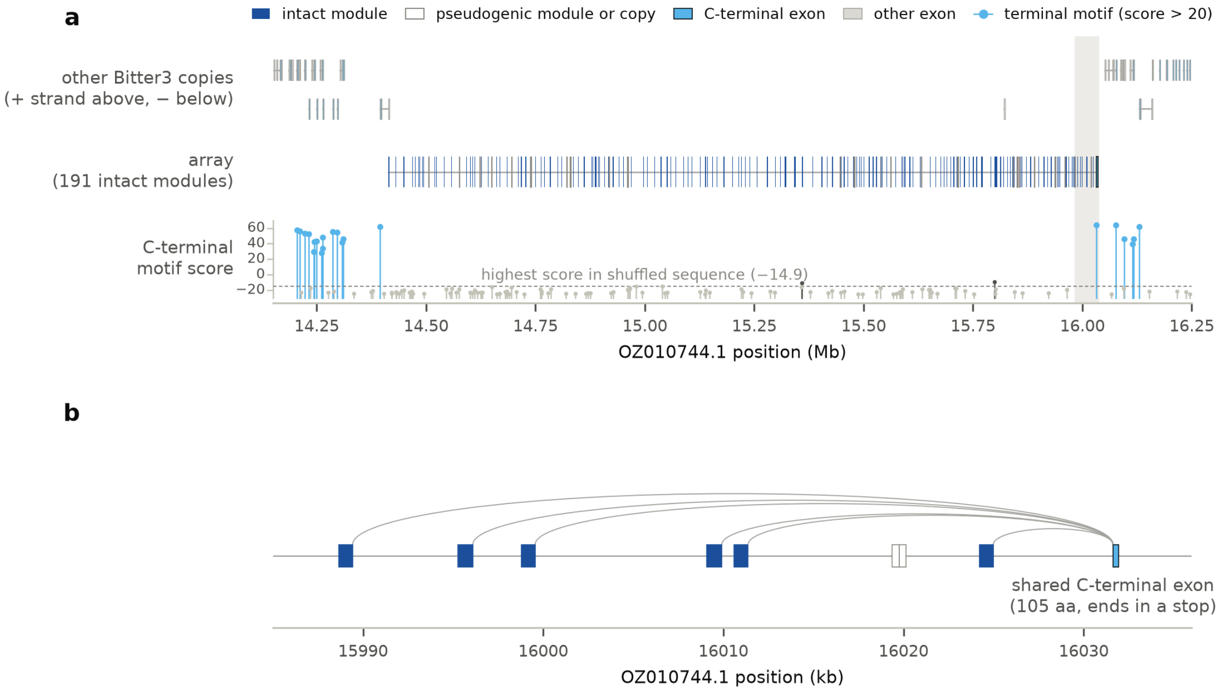


**Extended Data Fig. 9 | The 191-module gustatory receptor array of *Tachinus rufipes* (Coleoptera: Staphylinidae).** **a**, OZ010744.1 from 14.15 to 16.25 Mb: other Bitter3 copies (plus strand above, minus below; last exon of intact copies in sky blue), the array's intact (dark blue) and pseudogenic (white) modules and its shared C-terminal exon, and six-frame scores for the gustatory receptor C-terminal motif (blue, hits scoring above 20; terminal exons scored 28–64; dashed line, highest score in shuffled sequence, −14.9). Two weak hits inside the array (−11.0 within a module's exon; −9.3 in a frame with a stop codon) exceed the shuffled maximum but remain far below the scores of terminal exons. **b**, The 3′ end of the array (gray band in a): modules joined to the shared C-terminal exon.

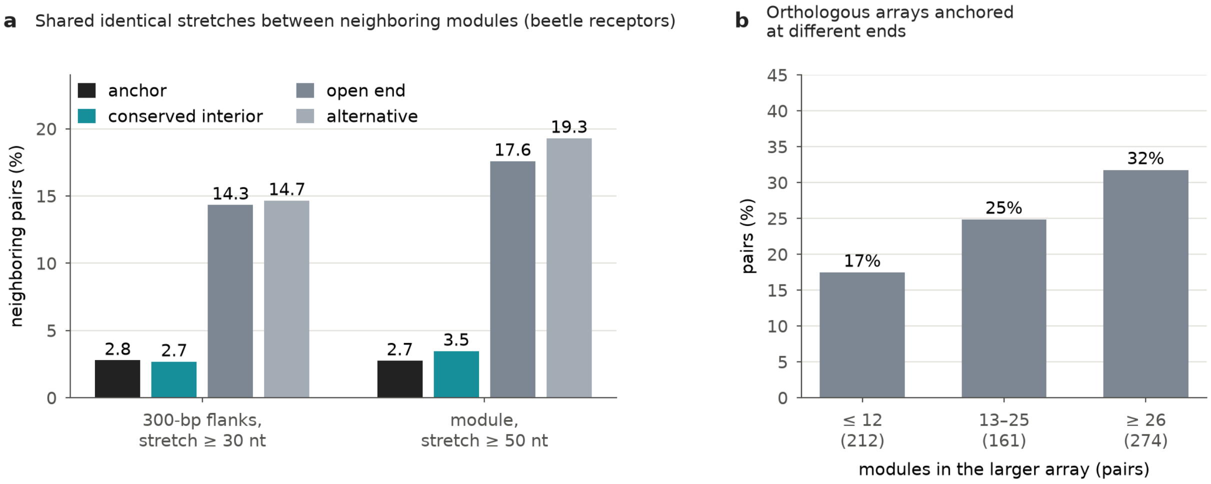


**Extended Data Fig. 10 | Pairing substrate and anchor turnover in beetle chemoreceptor arrays.** **a**, Neighboring module pairs in 291 anchored beetle chemoreceptor arrays that share an identical stretch of at least 30 nt in their 300-bp flanks (same side) or of at least 50 nt in the modules, by pair class: the anchor and its neighbor; an interior module that is a conserved ortholog in at least one comparison and its neighbor; the module at the open end and its neighbor; other alternative modules. **b**, Orthologous beetle array pairs in which both arrays are anchored but at different ends, by the number of modules in the larger array (pairs in parentheses).
