## Supplementary Methods, Supplementary Notes 1-6, Supplementary Table legends for "Evolutionary diversity of mutually exclusive coding architectures in animal genomes"


#### Contents



- Supplementary Methods
- Supplementary Note 1: Pseudogenic copies
- Supplementary Note 2: Accuracy at gene termini
- Supplementary Note 3: Conserved protocadherin exons and arrays not joined automatically
- Supplementary Note 4: Excess paralog similarity by lineage and domain
- Supplementary Note 5: Promoter element counts
- Supplementary Note 6: The *Tachinus rufipes* gustatory receptor array
- Supplementary Table 1 (separate file)
- Supplementary Table 2 (separate file)
- Supplementary Table 3 (separate file)
- Supplementary Table 4 (separate file)
- Supplementary Table 5: Genome sets of the $Na^+/K^+$-ATPase α analyses
- Supplementary References

### Supplementary Methods

These Supplementary Methods describe the SAPPHYRE genome workflows as implemented in SAPPHYRE 0.12.1 and the sapphyre_tools library 0.13.28, which produced the reported results. Sections 1–8 describe the software and Section 9 the analyses in full. Every parameter is given at its default value, with its command-line flag where one exists. Thresholds without a flag are fixed in the code. The short-read workflow of SAPPHYRE is not used in this study and is not described.

#### 1. Pipeline overview

##### 1.1 Stages

A genome run passes through eight per-genome stages in order: prepare, diamond, hmmsearch, reporter, align, FlexCull, outlier and merge (Supplementary Methods Table 1). The auto command runs the stages in order, each over all genomes of the input before the next begins, and can start at any stage (-s/--start). Each stage takes its parameters from its own command-line defaults unless a configuration file is given, in which case the stages the file lists are run with its parameters. Options given to the auto command override both. A genome whose stage fails is excluded from later stages, and a failure in prepare excludes every genome of its input folder. Cross-genome reconstruction (Section 6.2) is a separate command (reconcile, then finalize), run after all genomes have been processed, that assembles the per-genome products into per-gene files.

The outlier stage comprises four steps: the BLOSUM62 outlier filter (Section 4.2), copy resolution (Section 4.3), Exonfill (Section 4.4) and the cluster-consensus filter (Section 4.6). Pseudogene detection (Section 4.5) and module labelling (Section 5) run at the start of the merge stage.

##### 1.2 Workflows

SAPPHYRE has two genome workflows, selected with -gfm/--gene-finding-mode. A third mode, exonfinder, ends after alignment and is not used here. The single-copy workflow (normal, the default) is used with panels of single-copy orthologs, here arthropoda_odb12 and vertebrata_odb12 from OrthoDB v12[11]. The multi-copy workflow (multi) is used with gene-family panels, here Dscam, $Na^+/K^+$-ATPase α, cytochrome P450, beetle odorant and gustatory receptors, and the clustered protocadherins. The workflows share every stage except FlexCull, which the multi-copy workflow skips, and differ in how reference sequences are chosen (Section 2.2), in how BATH searches the genome (Section 2.3) and in which filters run (Supplementary Methods Table 1). The BLOSUM62 filter can be forced in the multi-copy workflow with --force-blosum, which was done for the $Na^+/K^+$-ATPase α runs.

Supplementary Methods Table 1 | Stages of the two genome workflows.

| Stage | Single-copy workflow | Multi-copy workflow |
| --- | --- | --- |
| prepare | yes | yes |
| diamond | reference subset of 10 taxa per gene; DIAMOND --top 20 | all references of the gene, in groups of at most 200; no --top (DIAMOND's default of 25 targets per query) |

| | | |
|---|---|---|
| hmmsearch (BATH) | every DIAMOND-hit window, plus 20-kb flanks of qualifying loci | union of all genes' DIAMOND-supported regions |
| reporter | yes | yes |
| align | yes | yes; groups placed through their best profile |
| FlexCull | yes | no |
| outlier: BLOSUM62 filter | yes | only with --force-blosum |
| outlier: copy resolution | yes | yes |
| outlier: Exonfill | yes | yes |
| outlier: cluster-consensus filter | yes | no |
| merge: pseudogene detection, labels | yes | yes |
| cross-genome merge (consensus) | yes | no |

##### 1.3 Data storage

Each genome has one sequence store, shared by all orthosets, in a RocksDB database compressed with zstd (--nt-compression). Each run of a genome against an orthoset has its own hit store, compressed with lz4 (--hits-compression), and writes per-gene FASTA files for each stage. Genome windows are stored as coordinates on their scaffold (Section 2.1), and sequence is read from the stored scaffold when needed.

#### 2. Shared foundations

##### 2.1 Genome preparation

Each genome is read as a single FASTA file, plain or gzip-compressed. Only IUPAC nucleotide codes are accepted, and duplicate scaffold names are an error. Each scaffold is stored once, in 65,536-bp chunks, packed at 2 bits per base with separate lists for non-ACGT bases and lower-case runs, so the stored sequence is lossless and keeps soft-masking. No masking, deduplication or trimming is applied to genomes.

Scaffolds are divided into stretches free of upper-case N. A single N ends a stretch. Lower-case n and the other ambiguity codes do not. Stretches shorter than 90 bp are discarded (-msl/--min-seq-length). Each stretch is tiled from its start with windows of 1,494 bp that overlap by 249 bp (-ol/--overlap-length), a step of 1,245 bp. Window starts advance by 1,245 bp to the end of the stretch, and windows reaching past its end are cut there, so the last one or two windows of a stretch are shorter. Windows shorter than 90 bp are dropped. For each window the store keeps a consecutive window number, the scaffold, the start and end and the enclosing stretch. Window numbers run consecutively along each scaffold, so a difference in window number measures distance along the scaffold: 200 windows correspond to about 249 kb of N-free sequence.

##### 2.2 DIAMOND screen and reference subsets

Every window is searched against the orthoset's protein database with DIAMOND blastx[1] in --more-sensitive mode (-s/--sensitivity), with an E-value cutoff of $10^{-4}$ (-de/--diamond-evalue), no masking (--masking 0), all HSPs per target (--max-hsps 0), a minimum ORF of 30 codons (-mo/--min-orf) and the genetic code given by -t/--table (default 1). In the single-copy workflow DIAMOND keeps targets within 20% of the best score per query (-top/--top 20). In the multi-copy workflow no --top limit is passed, and DIAMOND reports its default of 25 target sequences per query. The DIAMOND screen itself is not frameshift-aware. Frameshift tolerance comes from BATH (Section 2.3).

**Ranking reference taxa.** For each genome, the reference taxa of the orthoset are ranked by the number of distinct genes for which a sequence of that taxon received a DIAMOND hit. In the single-copy workflow only hits with a bitscore above 200 count. In the multi-copy workflow all hits count. One ranking is made per genome and applies to all genes.

**Reference subset per gene.** In the single-copy workflow, a reference subset is chosen for each gene. Where a reference taxon has several sequences for the gene, those without a DIAMOND hit in this genome are removed first. The gene's reference taxa are then taken in rank order, with all of their sequences, until 10 taxa are included (-tmax/--top-ref-max). If the subset holds fewer than 5 sequences (-tmin/--top-ref-min), all of the gene's references are used instead, unless the gene has 500 or more references, in which case it is not searched (-tlimit/--top-ref-limit). In the multi-copy workflow, all references of the gene are used. A gene family with more than 200 references is divided into groups of at most 200 similar references, cut from a reference order stored with the orthoset (Section 3), and each group is treated as a separate gene with its own alignment and profile until the groups are merged at the reporter stage (Section 2.4). References marked as exclusive in the orthoset (Section 7) are never part of a subset. The selected references are aligned with FAMSA[3] (pyfamsa, default parameters).

**Hit filters.** DIAMOND hits are filtered in order. (i) Hits with $E > 10^{-4}$ are removed (-he/--hit-evalue). In the multi-copy workflow this first cutoff is the DIAMOND one (-de/--diamond-evalue), and -he/--hit-evalue is applied after filter (vi). (ii) A hit counts only if its reference taxon is one of the taxa chosen for its own gene. (iii) Pool-score gate: within each window, the bitscores of all HSPs of a reference sequence are summed, and references whose summed score is below 90% of the window's best are removed. (iv) Within each window and frame, a hit of a gene other than that of the top hit is removed when it overlaps the top hit by at least 30% of the top hit's length and the top hit scores at least 1.1 times higher. (v) At most one hit per gene is kept per window and frame. (vi) Of two hits of the same gene in one window that overlap by at least 30% of their combined span, the lower-scoring is removed. In the multi-copy workflow, hits of a gene divided into reference groups are assigned to groups by locus: hits on one scaffold form a locus while each hit's window starts within 50 kb of the last window start in the locus, and each group receives every locus where one of its own references has a hit.

#### 2.3 BATH search

Candidate loci are searched with BATH[2], a translated, frameshift-aware profile search. For each gene (or reference group), a profile is built with bathbuild from the FAMSA alignment of its reference subset, after removing all-gap columns and replacing stop symbols with X. Each profile is searched against the selected genome sequence with bathsearch using the genetic code given by -t/--table and BATH's default reporting thresholds. Hits with $E > 1$ are discarded.

**Search space, single-copy workflow.** Every window with a DIAMOND hit for the gene is searched. DIAMOND hits on one scaffold are joined into loci when their windows start within 50 kb of each other (--max-intron-bp). Loci are ranked by summed DIAMOND bitscore. The top locus always qualifies, and other loci qualify if they hold more than two hits or one hit with $E < 10^{-20}$, up to five loci per gene (--max-loci-per-gene). Each qualifying locus is extended by 20 kb before its first and after its last window start (--flank-bp). Searched windows are merged into contiguous runs, which never cross an N.

**Search space, multi-copy workflow.** The search space is the union, over all genes of the family panel, of every window within 200 windows of a DIAMOND hit on the same scaffold (--cluster-max-distance, applied at the diamond stage), about ±249 kb. The profile of every gene with a DIAMOND hit in the genome is searched against the whole union, so a gene can be found where only a related gene had a DIAMOND hit.

**Attribution and rescue.** Each BATH hit is assigned to the window containing its lowest genomic coordinate (of overlapping windows, the one starting last). Where that window carries a DIAMOND hit of the gene on the same strand, the BATH hit takes that hit's reference. Otherwise it keeps the gene whose profile found it. In the single-copy workflow, a hit in a flank window takes as its reference the lowest-E DIAMOND hit of its locus, and is discarded when that locus has DIAMOND hits only on the other strand. A DIAMOND hit with no BATH hit on its window and strand is kept ("rescued") when its E-value passes the rescue gate ($\text{floor}(\log_{10} E) \leq -5$; -et/--evalue-threshold 5), when a window with a BATH hit for the same gene lies within 200 windows on the same scaffold, and when the gene's BATH hits do not already cover at least half of its span. Rescued hits carry no profile coordinates.

#### 2.4 Gene assignment

The reporter turns the BATH hits of all genes of a genome into candidate exons, each assigned to one gene. The nucleotide sequence of each hit is the span that BATH aligned (for a rescued DIAMOND hit, the DIAMOND hit span), translated with the genetic code given by -t/--table.

**Trimming and merging.** Hits shorter than 30 nt are removed (-bp/--min-bp). Simple repeats at the ends of a hit are trimmed in whole codons: motifs of 4 or 3 nt repeated over at least 12 bp, and motifs of 2 or 1 nt over at least 9 bp. Hits of the same gene on the same strand that overlap in adjacent windows and share a codon frame are merged.

**Clusters and loci.** Hits of all genes are sorted along each scaffold and strand and swept into proximity clusters: a hit joins the current cluster when it overlaps the previous hit, lies within 1.5 kb of it, or lies within 100 windows (about 125 kb) of a hit in the cluster, and, unless it overlaps the previous hit, when it continues the cluster's direction along the strand. Within a cluster, the hits of each window are taken together as one genomic extent, and successive extents join one locus while each overlaps the locus span by more than half of the shorter. A locus continues an earlier locus when, for some profile that hit both, the later hit starts no more than 100 profile positions before the earlier hit ends. A gene start is a point between consecutive loci, in the direction of transcription, where the next locus does not continue the last locus with profile coordinates.

**Cutting clusters at gene starts.** Clusters are cut in two ways, at gene starts where one exists. First, the hits of each profile are walked in transcription order. A cut is made where a profile's hits jump back by more than 100 profile positions, or start again within the first 15% of the profile after a hit has reached 90% of it. A backtrack is cut only where the family is top-scoring, at a locus scoring at least 30% of the cluster's best, on either side, and a restart only where the family leads every other family by more than 5% on either side. A copy is also ended after a clearly leading hit that reaches 90% of its profile, at a gene start before the next locus, or just before that locus when there is none. Second, each locus scoring at least 30% of the cluster's best votes for its top-scoring family, votes are smoothed over the three nearest voting loci on each side, and the cluster is cut where the favored family changes.

**Assigning each cluster to a gene.** Each cluster is assigned to the family with the highest summed score, counting one best hit per family, frame and locus. Where the top family leads the runner-up by less than 5% and either has fewer than two supporting entries or leads by 3% or less, the cluster polls the six nearest clearly assigned clusters on the same scaffold and strand within 250 kb. It takes one of its own near-tie families when at least two of those neighbors name such a family and one family holds a strict majority of those votes. Exons of the cluster that carry a hit of the winning family are relabeled to it. Consecutive exons without such a hit keep their own assignment, after a vote among their own hits, when one of them has a hit scoring at least 50 bits. Otherwise they are relabeled to the winning family. Clusters whose winning family has fewer than two supporting entries (counted per frame and locus) are not relabeled, unless the winner came from the neighboring clusters.

**Cross-gene filters.** Within each window and strand, the combination of genes with the highest summed score and no overlapping hits is kept (searched exhaustively for up to 20 conflicting genes, greedily beyond), and hits of the other genes in that window are removed. Fragments of the same gene, strand and frame separated by fewer than 30 bp are joined across the stop codon between them, unless their profile ranges overlap by more than half, in which case they are kept apart as possible alternatives. In the final coordinate table, the hits of each scaffold, whatever their gene or strand, are swept in order of start, and of a hit and the last kept hit overlapping by at least 40% of the shorter, the lower-scoring one is removed (--no-gff-overlap-filter turns this off). Hits of reference groups are merged back into their gene at this stage.

#### 2.5 Alignment

Candidate exons of each gene are placed into the alignment of the gene's reference subset with BATH's profile aligner (bathalign --mapali), reusing the profile built for the BATH search. Residues in insert states are kept as additional columns. In the multi-copy workflow, a gene divided into reference groups is aligned to a FAMSA alignment of up to 300 references drawn from all groups. Each candidate is aligned to every group's profile and placed through the group whose profile puts the most of its residues on match states.

The alignment is then trimmed. (i) Columns before the first and after the last column in which at least half of the references have a residue are removed. (ii) Over columns in which more than two-thirds of the references have a residue, a gap of at least 10 such columns separates a candidate's residues into blocks. Leading blocks are removed until one holds a contiguous run of at least 12 residues or more than 25 residues in total. If none does, the candidate is kept from its largest block. Trailing blocks of 25 residues or fewer are removed. (iii) After the intron and stop trimming described below, a candidate is removed if fewer than 10 of its residues remain in columns where any reference has a residue. (iv) All-gap columns are removed. No column is removed for low occupancy by candidates.

**Exons read through an intron.** A single hit can extend through an intron into the next exon. Such an intron appears as an insertion relative to the references: a block of residues in columns where at least 95% of references have a gap, after joining blocks separated by at most 8 residues, that holds at least 10 residues, at least half of them in such columns, covers at least 10 such columns, and contains an in-frame stop or begins with GT or GC and ends with AG over at least 30 nt. These blocks are removed, and the pieces on either side, if at least 10 residues long, become separate candidate exons. A stop codon within 40 residues of either end of a candidate is removed with the residues beyond it when, scored against a BLOSUM62[12] profile of the references (over columns where at least 30% of references have a residue), the shorter side scores below 0.5 of its maximum and the longer side above 0.6.

**Low-complexity candidates.** A candidate with at least four windows of 60 nt (step 15 nt, over its N-free stretches of at least 30 nt) is removed when at least half of its windows, covering at least 100 bp, have a dinucleotide entropy below 2.5 bits or a trinucleotide entropy below 3.75 bits.

**Codon mapping.** Nucleotides are mapped onto the aligned protein codon by codon, following the PAL2NAL approach[9]. Each codon must translate to its residue under the genetic code in use (codons containing N, and X residues, are exempt), and a mismatch causes the gene to be removed. Genomic coordinates are updated for every trim and split, and a candidate exon whose coordinates lie entirely within another candidate exon of the same gene, scaffold and strand is removed, and two candidate exons with identical coordinates are both removed.

#### 3. Reference orthoset construction

Orthosets are built with the makeref command from per-gene protein FASTA files. Each sequence is assigned to a gene and a reference taxon. Single-copy panels are built from OrthoDB[11] files, in which the taxon is the OrthoDB species and assembly identifier. Gene-family panels are built from curated sequence files in which each sequence is its own reference.

**Single-copy panels.** For each gene, references are aligned with FAMSA[3] and filtered in order. (i) Identical sequences from the same taxon are removed. (ii) Fragments from the same taxon are joined when their alignment spans overlap by at most half of the shorter span, or are separated by at most two empty columns, and when they are at least 95% identical over any overlap. Otherwise both are kept as variants. The shorter of two records from the same taxon is removed when at least 80% of its span lies within the longer and they are at least 95% identical over the overlap. Where more than two records of a taxon remain and at least two others overlap one record by at least 80% of both spans, only the record of the group with the lowest median distance to the others is kept. (iii) Records shorter than half the gene's median length are removed. (iv) Violation filter: each record's distance to the per-column majority consensus is computed over its span, and records above $\max(Q3 + 1.5 \times IQR, 0.2)$ are removed, with the quartiles taken over records with a nonzero distance. (v) Records with fewer than 10 residues are removed. (vi) Local check: each sequence is compared, in windows of 30 residues (step 5), with its ten most similar sequences from other species, after masking low-complexity residues with SEG[10]. The window score is the median

BLOSUM62 similarity to these relatives, and the expected score is the median similarity among the relatives themselves. A sequence is removed when its worst window falls short of expectation by at least 0.4 more than its median shortfall (-lcd/--local-check-drop), or when its median shortfall is at least 0.5 (-lcw/--local-check-whole-gap). Genes with three or fewer sequences are not checked. The filtered alignments, a DIAMOND database of their ungapped sequences and the reference table are stored.

**Gene-family panels.** Gene-family references are stored unaligned, with a DIAMOND database, and are aligned at run time (Section 2.2). For genes with more than 200 references, a reference order is stored: references are aligned with FAMSA, pairwise identity is computed over the 600 most occupied columns, and the order is the leaf order of an average-linkage tree. For genes with more than 1,200 references, the tree is built from the representatives of a DIAMOND clustering (40% identity, 70% member cover), and each member follows its representative in the order. This order is used to cut a family into reference groups of similar sequences (Section 2.2).

#### 4. Genome workflows

In the single-copy workflow, the steps run in this order: FlexCull (Section 4.1), the BLOSUM62 outlier filter (Section 4.2), copy resolution (Section 4.3), Exonfill (Section 4.4), the cluster-consensus filter (Section 4.6) and, at the start of the merge stage, pseudogene detection (Section 4.5). In the multi-copy workflow, copy resolution, Exonfill and pseudogene detection run, and the BLOSUM62 filter runs only when forced.

##### 4.1 FlexCull

FlexCull trims the ends of each candidate exon against the reference alignment. For each column, the allowed residues are those carried by the references at that column. Columns in which at least 85% of references are absent or gapped are not used to start a trim window. Scanning inward from each end, the candidate's new end is the first residue that is allowed at its column and opens a window of 6 residues (-m/--matches) with at most 2 residues not allowed at their columns (-mm/--mismatches). A mismatched stop codon fails the window, and so does a candidate gap at a column where it and the next column hold residues in at least half of the references spanning them (-gt/--gap-threshold 0.5). A candidate in which no window passes is removed. Residues outside the new ends are replaced with gaps. With the default strictness (-bs/--blosum-strictness exact), BLOSUM62 substitutes are not accepted as matches.

A trimmed candidate with fewer than 15 residues (-bp/--min-aa) is removed unless it lies among nearby hits. For this rescue, candidates of a gene, in window order, are grouped while each lies within 100 windows of the previous one on the same scaffold and their alignment columns advance in a consistent direction. A group of at least two candidates spares every candidate within its range of window numbers. A single candidate spares itself only if its untrimmed alignment covers more than half of the gene's conserved reference columns (columns where at least 33% of the references spanning them have a residue). FlexCull runs only in the single-copy workflow.

#### 4.2 BLOSUM62 outlier filter

The BLOSUM62 filter removes candidate exons that are more distant from the references than the references are from each other, with a threshold calibrated for each genome.

**Distances.** Candidates are grouped into windows of identical alignment span. Columns in which no more than 33% of references have a residue are excluded from the residue counts below, though not from the distances. A window is scored if its first candidate has at least 10 residues in the remaining columns. Its reference cloud is the set of references with residues in at least half of those columns, and must include at least max(2, 33% of the gene's reference taxa) distinct taxa and at least three pairs of references from different taxa, at least one of them scorable. The distance between a candidate and a reference is $1 - S/\max(S_c, S_r)$, where $S$ is the summed BLOSUM62[12] score over the columns in which the reference has a residue, $S_c$ and $S_r$ are the self-scores over the same columns, and a candidate gap or stop at such a column scores −11 both in $S$ and in the candidate's self-score. The candidate's distance is its median distance to the cloud. The cloud distance of the window is the median, over cloud references, of each reference's median distance to the cloud references of other taxa.

**Per-genome calibration.** Over all genes of the genome, each scored candidate contributes one point (cloud distance, candidate distance). A Theil–Sen line[7,8] is fitted to these points: the slope is the median of the slopes of 4,000 pairs of points drawn at random with a fixed seed, pairs with equal cloud distances being skipped, and the intercept is the median offset of the points from that slope. A candidate passes when its distance is at most the fitted value for its window's cloud distance plus a margin, the median residual plus 3 × 1.4826 × the median absolute deviation of the residuals (-ck/--calibration-k). The lower-quartile anchor that SAPPHYRE applies to junk-heavy read libraries is not used for genomes. A genome with fewer than 50 points, or with no two points at different cloud distances, uses instead, for each window, a fence of $Q3 + 2 \times \max(IQR, 0.02)$ over the distances between reference pairs, scored over the columns of the window that both references span, with gaps scored as stops (-thr/--threshold 200), a wider version of Tukey's fence[13]. Candidates in windows that cannot be scored fail.

**Cluster-level correction.** Candidates are then grouped into provisional gene copies with copy resolution (both passes, Section 4.3, without the overlap step, and without the splice-edge and read-through checks that need the reference consensus), and copies that share a candidate form one group. A group qualifies when the residues of its passing members cover more than 40% of the conserved reference columns, measured against the median reference length (-rpc/--rescue-passing-cluster). Failing candidates in a qualifying group are restored, passing candidates in a group that does not qualify are removed, and passing candidates in no group are kept.

In the single-copy runs reported here, every genome had at least 50 points and was calibrated with the Theil–Sen fence. In the $Na^+/K^+$-ATPase α runs, where the filter was forced on a single gene, 114 of the 308 genomes had fewer than 50 points and used the reference-pair fence.

##### 4.3 Copy resolution

Copy resolution assembles candidate exons into gene copies and recognizes mutually exclusive modules among them. It runs in two passes. The genomic position of every candidate comes from the coordinate table of the preceding step. A wall is the position of a hit of another gene on the same scaffold and strand that scored at least 20 bits. Hits of the gene itself are never walls.

**Pass 1: directional sweep.** Candidates are sorted by scaffold and genomic position in protein-reading order on each strand, and each gene copy is built from the N to the C terminus along the alignment. A copy is closed and a new one started when the next candidate (i) lies on another scaffold, (ii) lies beyond a wall, (iii) lies more than 200 windows from every member of the copy, (iv) covers again the alignment columns of the copy as a second copy would (as a paralog, sharing at least 40% of both its own columns and the columns of a member other than the frontier, or of the frontier itself when it covers at least 80% of the frontier and the frontier spans at least 10% of the median reference length; or as the next tandem copy, covering again at least 55% of its columns without advancing past the copy's last column or while starting again at the copy's first column), or (v) neither extends the copy nor fits it as an alternative or fragment. A candidate extends the copy when it continues along the alignment and adds new columns (at least 20% of its own columns, or at least 3% of the median reference length). A candidate that starts more than half the alignment width past the end of the copy's frontier (the last member that extended it or joined it as a module) still extends the copy when it lies downstream on the genome within max(10 kb, the largest step between the copy's exons). A candidate that overlaps a member on the genome and adds new columns also extends the copy.

Two candidates are recognized as mutually exclusive alternatives of one module when (i) both are shorter than 40% of the median reference length, (ii) they lie at least 15 bp apart on the same scaffold and strand, (iii) their alignment start columns or end columns lie within 5 columns of each other, so that they share a splice edge (directly or after the overlap split described below), (iv) within their common span each has at least 10 residues and at least 80% of the smaller candidate's columns are shared, (v) their spans overlap by at least 40% of the larger span and, within the common span, the smaller holds at least half as many columns as the larger, (vi) another member of the copy starts before both in the alignment, and (vii) each is in genomic order with the constitutive members wholly before and after it in the alignment. Condition (v) is waived when the smaller of the pair has at least 10 columns, starts within 5 columns of the larger one's start and ends no more than 5 columns past its end, so that a truncated alternative sharing the start edge is still recognized. The waiver does not apply when other members lying within the larger one's span already cover more than half of the columns the smaller one lacks. For a candidate joining an existing slot, (iii) and (v) are replaced by requiring the shared columns to make up at least half of the smaller one's columns (at least 80% of the candidate's when no splice edge is shared). A candidate is not taken as an alternative when the larger of the pair is an intron read-through into the smaller. Read-throughs are recognized from an in-frame donor and acceptor pair (intron at least 50 nt) explaining at least 80% of the shared columns (with at least 5 scored columns on each side and no other member lying between the two on the genome), with the exon read into matching the references better than the read-through over those columns (one-sided Mann–Whitney test[14], $P < 0.05$). Alternatives of one module share a module slot. A candidate also joins a slot without these tests when (a) its columns lie within a member's columns, at most 5 columns past either end, both are shorter than 40% of the median reference length, the smaller is at least half the size of the larger and a member upstream ends before it; (b) it is a near-equal alternative of the frontier (size ratio at least 0.5, overlap at least 80%, both shorter than 40% of the median reference length) and the next candidate extends past both; or (c) it is the first half of an intron-split alternative that the next candidate completes (overlap at least 90%). Every module candidate must also share at least 40% of its own columns or of the copy's columns with the copy. Pieces of one alternative split by introns are joined into one unit, so a multi-exon module is treated as one alternative.

When a copy is closed, a member lying genomically between the shorter and longer alternatives of a slot, with at least 80% of its columns inside the longer one's range, joins that slot. A member shorter than 40% of the median reference length with at least 80% of its columns inside a larger member at least 15 bp away is taken out of the copy, unless the two share a slot, the smaller lies in the larger one's retained intron, or the larger flanks it by at least 20 columns on both sides. It is dropped if it lies within the copy's genomic span, and otherwise starts a new copy. The copy's coverage is the number of its columns among the conserved reference columns (columns where at least 33% of the references spanning them have a residue), divided by the median reference length. A single-exon copy is kept only if its coverage exceeds 0.5, and otherwise becomes a candidate for Pass 2.

**Coding paths.** Each copy is written as rows of a cluster table, one row per coding path. Alternatives smaller than 75% of the size of the slot's largest are treated as fragments, sizes being counted over the columns that at least two alternatives share when the largest is at least 1.2 times the next. They are never chosen as the slot's representative, and a slot with only one larger alternative counts that one as constitutive. Every other alternative, fragment or not, gets a row of its own. The base row holds the copy's constitutive exons and one representative of each slot, the earliest alternative in reading order unless a longer one adds at least 10 columns of its own. Alternatives that overhang the neighboring exons by more than 40 columns are passed over. Each further row replaces one slot's representative with one other alternative, the other slots keeping their representatives unless another of their alternatives keeps the row in genomic order, so rows are not all combinations of alternatives. Where the alternatives of two or more slots fall into genomically separate lanes, as in tandem copies of a whole array, rows follow the lanes, the base row taking the most complete lane, so one row does not mix alternatives of different copies. Units are assigned to the lane of the nearest exon of the slot with the most alternatives; where that places two units of one slot in one lane, as when a whole-gene copy is longer than the gap to the next copy, each copy is instead followed exon to exon outward from that slot in reading order.

**Pass 2: distant alternative starts and ends.** Pass 2 joins copies that Pass 1 left separate to a host copy as an alternative first or last module, or as the missing end of the host. Hosts are Pass 1 copies with at least two exons and either at least three exons or coverage of at least 0.4, counting only extending members, and with at least two of them on the candidate's scaffold and strand. Candidates are all other Pass 1 copies except complete genes, plus the single-exon copies discarded in Pass 1. For an alternative start, the host's alignment is cut at the candidate's last column, and the host keeps its exons after the cut. For an alternative end, the cut is at the candidate's first column, and the host keeps its exons before it. A host exon is kept when more than max(5 columns, 30% of its columns) lie on the kept side. The join requires: (i) a node distance of at most 200 windows from the host or an alternative already attached to it; (ii) a genomic distance of at most 50 kb to the host or its attached alternatives, or up to 500 kb from the host's own exons when no wall lies between; (iii) a fit, with at least half of the candidate's columns that fall on host columns shared with the host exons it replaces and at least half of those exons' columns shared with the candidate; (iv) the candidate upstream of the first kept exon for a start, or downstream of the last kept exon for an end, in the direction of transcription; (v) no wall between the candidate and the nearest kept exon; (vi) no record of another copy, or of a discarded single-exon copy, lying between them and sharing with the kept exons at least half of its own columns or of the kept columns, whichever is fewer; (vii) when fewer than two host exons are kept, kept columns not covered by the candidate making up at least 20% of the host's columns; and (viii) a coverage of the joined path that exceeds the candidate's own coverage and is at least 70% of the host's (or at least 0.5 for an alternative inside the host's module array). An alternative end may not lie beyond the last exon of a host that already reaches the last tenth of the conserved reference columns, unless the host has its own alternative end, at the same columns, between them. A candidate that replaces nothing and adds at least half of its columns to the host extends the host's base row instead. After five alternatives have been attached to a host, a candidate within 200 windows of the host's own exons has no genomic distance limit, and for other candidates the limit becomes the larger of 50 kb and eight times the median spacing between the attached alternatives.

**Overlaps between exons.** Within a copy, a nucleotide consensus is computed over the constitutive members and one representative per slot, with a residue called where it holds more than 75% of the members spanning the column (-ec/--resolve-consensus). In copies whose consensus contains a run of at least 7 ambiguous positions within 18 nt of one another (--resolve-min-ambig), each pair of members whose alignment spans overlap, unless their residues are identical over the overlap or they lie at least 15 bp apart with a size ratio of at least 0.75 and an overlap of at least 80% of the smaller, is split at the column that maximizes the agreement of each side with the reference residues, scored as residue counts among the references. Members left with fewer than 10 residues are removed. Alternatives of a slot are trimmed to the column window of the slot's representative and the pieces that tile with it. A gene whose candidates cover less than 40% of the mean reference length is not written to the alignment output.

The clustering code and thresholds are the same in both workflows. They differ only in their inputs: the single-copy workflow resolves the candidates that passed FlexCull and the BLOSUM62 filter, with walls taken from every hit of the coordinate table, and the multi-copy workflow resolves the aligned candidates (those passing the BLOSUM62 filter when it is forced).

#### 4.4 Exonfill

Exonfill recovers missing exons, refines every exon boundary and searches for further alternatives. It has no command-line parameters of its own beyond the genetic code (-t/--table); the steps below are fixed in sapphyre_tools and were all used for the reported results. The same code runs in both workflows.

**Models and chains.** For each gene, a profile hidden Markov model is built with bathbuild from the reference rows of the copy-resolution alignment. Each coding path (row) is placed on the genome as a chain of exons, one chain for each scaffold and strand the path's exons lie on, each exon located by its genomic coordinates and by the profile positions of its first and last aligned columns. Rows of alternative first modules get no spliced alignment or ORF scan of their gaps. They take their own copies of exons their sibling rows have in those gaps (see Siblings) and copy the gap exons their sibling rows recover, and rows of internal alternatives are marked so that they receive no alternatives of their own. Candidate exons not placed in any copy are carried as single-exon chains. The genome sequence of each chain is read with 61 kb of margin on each side.

**Splice-site scores.** Donor sites are scored with a fixed 9-position matrix holding the primate frequencies of Senapathy et al.[6] as tabulated in exonerate 2.4.0[5]. Acceptor sites are scored with a matrix learned from each genome. Up to 300 junctions between adjacent input exons whose profile positions meet are sampled evenly across the genome and refined. Junctions with a GT donor and an AG acceptor provide the true sites, and every other AG within 60 nt provides the false sites. True-site frequencies are blended with the pooled matrix and false-site frequencies with equal base frequencies, each prior counting as 50 observations, and the matrix is shifted so the learned junctions keep their mean score under the pooled matrix. Where fewer than 50 usable junctions are found, the pooled matrix is used. The pooled matrix was built from junctions of twelve arthropod genomes.

**Splitting read-through exons.** An input exon of at least 90 nt holding at least 5 more residues than the profile positions it spans is tested for an intron that the BATH search read through. The best-scoring in-frame intron 30–250 nt long that begins with GT or GC, ends with AG and has a donor score of at least 2 is tested: its donor plus acceptor score must be at least 12, it must leave pieces of at least 30 nt on each side, and at least 80% of its residues must lie off the profile. The exon is then split.

**Alternative first modules with their own copy.** For a row of an alternative first module that continues into exons of a base row, Exonfill searches between the row's own exons and the gene's next exon for its own copies of those downstream exons (found as in the intron search below, with length ratio and profile overlap each at least 0.75). If at least two consecutive downstream exons are found, or the whole tail when it is shorter, the row takes them, becomes a separate gene copy and keeps the alternative first modules upstream that share the same tail as its own alternatives. Before that search, the row's own ending is also sought with the window search below (ORF scan, then gap filling), between its own exons and the gene's next exon. A clean ending that reaches within 15 profile positions of the profile end on a stop codon, reads with no frameshift or stop at its junctions and covers at least 80% of the profile positions of the tail it would replace becomes the row's own tail, for that row only; otherwise the copy search is used.

**Filling gaps.** Gaps of 10–999 missing profile positions between consecutive exons of a chain are filled by spliced alignment of the profile to the genome between the two flanking exons. The alignment is a Viterbi alignment of the profile positions from the first flanking exon to the second, using the profile's emission and transition scores, with costs taken from exonerate 2.4.0[5]: an intron open cost of −30 half-bits, a minimum intron of 30 nt and frameshifts of 1 or 2 nt at −28 half-bits. Non-canonical donors (not GT or GC) and acceptors (not AG) each cost a further −30, and a GC donor −9, in addition to the splice-site scores. An intron that skips profile positions must be at least 60 nt long and costs −20 once. Stop codons are effectively barred. There is no maximum intron length, but a junction is not aligned when the alignment matrix would exceed $4 \times 10^7$ cells, about 650 kb of genome when no positions are missing. In gaps of at least 20 kb, every stop-to-stop reading frame of at least 8 codons is first scored against the missing profile positions (±10) with the Forward algorithm, and stretches of at least 500 nt holding no frame that scores at least 3 bits, keeping 300 nt at each end of the gap and around each scoring frame, are aligned as intron only. The alignment is run twice: freely, and with no codon allowed to start in the gap beyond 45 nt of either flanking exon. New exons are accepted when the free alignment improves on the restricted one by at least $\log_2$(gap length in nt, less sequence masked as other rows' alternatives, × missing profile positions × 3) − 6.3 bits, so the evidence required rises with the size of the search space. Each new exon must be at least 30 nt long, or at least 24 nt when its length is not a multiple of 3 and the path has no frameshift or stop. Adjacent short exons are judged together.

**ORF scans.** Gaps, and the sequence beyond a first or last exon that stops 10–249 profile positions short of the references' median start or end, up to 15 kb and up to the nearest other exon, are also scanned for open reading frames that match the missing part of the profile. Every stop-to-stop ORF, and the open stretch at each end of the window, of at least 10 codons in the three frames of the gene's strand is aligned to the missing profile positions (±5) with the Forward algorithm and optimal-accuracy decoding. An ORF is kept when it scores at least 3 bits more than its reversed sequence, places at least 12 residues on the profile, and either scores at least 1 bit more than $\log_2$ of the number of ORFs scored in its window or lies within 100 nt of the row's exon. Further bits are required for pieces close to an exon (no room for an intron), far from one, inside a gap or shorter than 20 codons. Several pieces that do not pass alone can be accepted together beyond the first or last exon when they are consistently spaced and sum to at least 10 bits. Up to four rounds of filling and scanning are run, each round searching again only the chains that gained exons; a row that gained an exon at either end also has the gap between its old end and the new exon searched.

**Siblings.** Where a sibling row of the same copy has an exon in a gap of at least 10 profile positions, the row receives its own copy of that exon, found by local BLOSUM62 alignment in three frames (scoring at least 60 above its reversal and at least 0.8 per residue above it, length ratio at least 0.75).

**Gates after filling.** A recovered internal exon is removed when the chain scores higher with that exon's residues reversed. A short ORF piece (under 7 bits) joined to its neighbor only across a strict frameshift is removed, as is a final ORF piece that holds at most 10% of the row and joins it only across an in-frame stop. Recovered exons are split where their alignment holds a frameshift.

**Frame rescue.** A row that still reads with stop codons is repaired at a junction, in an intron of at least 60 nt, whose refined alignment passes through exons the row lacks or where gap filling found exons it did not keep. First tried are the gap fill's own exons for that row that were not kept (removed by the fill threshold or the gates), each alone and all of an intron's together, when the intron is no longer than a ceiling set by the exon's length: under 70 nt, 250 nt; 70–89 nt, 600; 90–99 nt, 1,000; 100–119 nt, 1,500; 120–149 nt, 5,000; 150–199 nt, 15,000; 200 nt or more, 20,000. For a row whose gene has no other intact row in the genome (no internal stop, at least 60% of the profile), the candidates also include the exons on the refined path, the exons other rows of the gene hold in that intron, and, in introns up to 3 kb, every exon of 30–600 nt bounded by AG and GT and at least 40 nt from either end of the intron. Exons on the refined path and the fill's exons may be 12 nt or longer, the others 30 nt. A set is added when the row then reads with no stop and its protein across the junction (10 residues on each side of the added part) scores at least 4 bits higher against the gene's profile (Forward algorithm, over the junction's profile positions ±40) than with the added residues reversed; a fill set that passes is preferred. An alternative never takes back the exon it replaces. Rescue runs after the filling rounds and again after the gates.

**Intron search for further modules.** The introns on both sides of every internal exon are translated in three frames, with stops read as X so that a degraded copy aligns as one piece, and aligned to the exon's profile positions (±5). A hit becomes a new alternative of that exon when the stretch scores at least 5 bits and the hit beats its reversed sequence by at least 9 bits at 0.2 bits per residue or 6 bits at 0.25 bits per residue, lies at least 30 nt from the exon, overlaps at least 80% of the smaller profile span, has a length ratio to the exon of at least 0.5, scores at least 0.3 times the exon's bits (when the exon scores at least 10 bits) and overlaps no other exon. Each new alternative becomes a row with that one exon replaced. After refinement, an alternative is removed if it contains an in-frame stop or does not match the replaced exon in length and profile overlap (each at least 0.75). First and last exons are not searched in this step.

**First exons from splice signals.** For a row whose first exon begins at an acceptor with no start codon, a first exon is sought whose GT or GC donor, scoring at least 4, lies up to 1 kb upstream, separated from the row by an intron of at least 40 nt: the exon starts at the farthest in-frame ATG before a stop within 600 nt upstream of the donor and matches in length (±2 codons) the profile positions the row lacks.

**Boundary refinement and gene ends.** Every junction between consecutive exons is finally aligned again, with stops allowed at a small cost so that disablements are reported, and with other rows' alternatives in the intron aligned as intron. A junction with no profile positions missing between its exons is aligned with the intron beyond 1,000 nt of each exon treated as intron only, and aligned again over the whole intron when that alignment moves either exon's end by more than 60 nt, finds no splice sites or passes through an exon the row does not hold. In introns of at least 5 kb with profile positions missing, stretches with no scoring reading frame are aligned as intron only as in gap filling (keeping 1,000 nt at each end of the intron); where that finds no splice sites, the junction is aligned whole. Where a stop-free alignment of the junction exists without extra frameshifts, its sites and disablements are used, unless the stop lies inside a search hit whose residues past it still match the profile. Each exon takes its acceptor from the junction before it and its donor from the junction after it. Where rows of one copy each hold the same single input exon with the same donor, they take the most common in-frame acceptor among them; rows tagged as repeat copy or truncated do not vote. A row is extended to a start codon when its first exon begins fewer than 30 profile positions after the profile start, the row covers at least 70% of the profile, and an in-frame ATG lies within 150 nt upstream before any stop. A row is extended to a stop codon found within 1,500 nt when its last exon ends within 20 profile positions of the profile end and the stop lies within 90 nt, or when its last exon ends within 100 positions and no donor scoring at least 6 lies before the stop. Otherwise the search coordinates are kept. Adjacent exons whose junction holds no intron and no disablement are merged.

**Outputs. Before writing, an exon out of genomic order in a row is aligned again to the references within the gap between its in-order neighbors and moved there when the gap holds no other exon of the row, has room for at least 60% of its residues and gives an alignment scoring at least 0.8 of its current one (rows less than 70% in order or below merge's coverage floor are left), rows split apart by such an exon are joined again, and rows that differ from another row of the copy only because a recovered exon re-reads an input exon, or whose exons all lie in another row, are removed.** Exonfill writes each row as an aligned coding path, together with a table of its junctions, the disablements found on them and per-exon scores, which pseudogene detection reads (Section 4.5).

#### 4.5 Pseudogene detection

Pseudogene detection runs at the start of the merge stage, after the cluster-consensus filter in the single-copy workflow, on the cluster table of coding paths. Each row (the base path or one alternative of a copy) is assessed separately, so an alternative can be called pseudogenic beside intact alternatives of the same copy.

**Disablements.** Frameshifts, in-frame stop codons and non-canonical splice sites (other than GT or GC donors and AG acceptors) are read from Exonfill's junction alignments, and in-frame stops inside exons from Exonfill's exon scores. A stop is reported when no stop-free alignment of the junction exists without additional frameshifts, or when it lies inside a search hit whose residues past it, toward the junction (at least 3), still match the profile (at least 80%). A disablement is strict when no intron could explain it: when it lies inside one of the two exons of a junction, or in a gap between them shorter than 30 nt. Stops inside exons and non-canonical splice sites are always strict. A frameshift is also strict when the gap between the exons is shorter than 50 nt, or when it lies inside a search hit, or between two search hits less than 50 nt apart, unless the gap between the two exons is itself at least 50 nt long and begins with GT or GC and ends with AG.

**Call.** A coding path is called pseudogenic when it carries at least one strict stop or strict frameshift, or at least two strict disablements. Its tag records the counts of strict frameshifts, stops and non-canonical sites.

**Other tags.** (i) Repeat copy: an alternative whose added exon matches an exon of the base path at least 90% identity over at least 90% of its length, where the exon is a partial copy (length ratio at most 0.8) or at least four full-length copies (length ratio above 0.8 and at most 1.2) of the same base exon exist among the alternatives. Exons shorter than 30 nt are not compared. Once a locus has a repeat copy, alternatives copying the same base exon at 85% identity, and partial copies at 80% identity, are tagged with it. (ii) Truncated: an internal or last-module alternative that lacks a run of at least 10 consecutive reference columns (columns with residues in at least 33% of the references spanning them, no more than 3 alignment columns apart) covered by the best path of its copy. A last-module alternative that reaches its own stop codon is judged only up to its last reference column. (iii) Deletion: two consecutive exons with no intron between them, separated by at least 10 missing profile positions over a genomic gap of at most 3 nt per missing position plus 60 nt, where another path of the copy covers the missing positions in one exon, so that a deletion has split a module. (iv) Low coverage: a path below the coverage floor (Section 6.1) kept beside a path that passes it. Tags take precedence in the order repeat copy, truncated, disablements, deletion, low coverage. A path that adds no residue to another path of the same copy is recorded as contained in that path, in a separate column; containment is not a pseudogene tag. A last-module alternative is removed when its base path has an exon recovered by Exonfill's end search beyond the exons the alternative replaces and the alternative has none beyond its own, together with internal-module paths built on its exons.

##### 4.6 Cluster-consensus filter

In the single-copy workflow, a filter removes residual paralog copies after Exonfill. Copies are compared by the span of alignment columns they cover, and rows of the same copy are never compared with each other. (i) A row of another copy overlapping the gene's highest-coverage row by at least half of the smaller span is removed if its coverage is more than 0.1 lower (-cor/--cluster-overlap-requirement 0.5). (ii) Among the remaining rows, a row of another copy overlapping the row that best matches the reference residues by at least half of the smaller span is removed if its match is more than 0.1 lower. (iii) Of two rows of different copies that overlap by at least half of the smaller span and share residues at fewer than 95% of their common columns, the one with the poorer match to the references is removed, repeatedly until nothing more is removed. (iv) An alternative row whose coverage is below 80% of the best row of its copy is removed. A copy that keeps any row keeps its base row.

#### 5. Module labels

The cluster table labels each coding path by the position of the module it carries. A copy with one coding path has no label. A copy with several has a base path (BASE) and alternatives labeled N-terminal (an alternative first module), C-terminal (an alternative last module) or IMX (an internal module). A module is labeled N-terminal when no constitutive exon precedes it in the alignment, C-terminal when none follows it, and IMX otherwise. Copy resolution assigns labels in Pass 1 from the alignment and in Pass 2 from the end at which the alternative joined. Paths that Pass 2 extends or moves are relabeled by the genomic order of their exons relative to the base path. Exonfill labels an alternative it adds N-terminal or C-terminal when its exon is the first or last exon of the path in genomic order, and IMX otherwise, and a path that both replaces a terminal module and swaps an internal exon is kept, together with two added paths carrying each change on its own.

Module cardinality is recorded separately. Exons of the base path that some alternative path lacks are grouped into slots, two exons sharing a slot only when one path lacks both. A path carrying a module of two or more exons is flagged as multi-exon. A copy is flagged as asymmetric when its paths, among those above the coverage floor and not tagged as repeat copies or truncated, differ in their total number of exons. For each path, the residue ranges of its module exons in the output protein are recorded. Labels appear in the cluster table only. In the GFF3 output each path is identified by its copy and path index.

### 6. Product reconstruction

#### 6.1 Per-genome reconstruction

The merge stage produces one sequence for each coding path. For paths written by Exonfill, its aligned path and its exact protein and coding sequence, with codons split across introns, are used directly. A path is skipped when ambiguous residues and stops exceed 15% of its residues. For other paths, a consensus of the path's exons is built: a column is a gap where gaps make up more than half of it, and otherwise takes the most common residue if it holds more than 75% (-ct/--consensus-threshold), or the only residue present, or X. A path whose consensus is more than 15% X is dropped. Paths with coverage below 0.5 (-cmc/--cluster-min-coverage) are not written, except below-floor paths kept beside a passing path (Section 4.5). Where a copy's base path falls below the floor and an alternative passes, the best passing alternative becomes the base path.

Outputs per genome are aligned protein and nucleotide files per gene, the exact proteins and coding sequences of Exonfill paths, the cluster table with one row per path (with pseudogene tags, labels, cardinality, asymmetry, module positions, containment and splice flags) and a GFF3 file with one feature per exon of each path, typed as gene or pseudogene. A path whose exons lie on more than one scaffold is removed. A path without pseudogene tags whose exons still read with stops is noted in its splice flags with the kind of break: frame breaks (junctions where the next exon cannot continue the reading frame, with the profile positions skipped at each), stops inside an exon, exons out of profile order, or introns under 30 nt. Where the protein restarts on an exon's own frame at such a break, the GFF3 also gives the path's CDS features, trimmed to whole codons, with their phases. Candidate exons not placed in any copy are written as pseudogenic_exon features.

#### 6.2 Cross-genome reconstruction

Cross-genome reconstruction combines the per-genome outputs into per-gene files across genomes, realigns the references with FAMSA and places the candidates with bathalign. In the multi-copy workflow, a second profile built from the first alignment is used to align the candidates again.

In the single-copy workflow, all coding paths and copies of one genome for a gene are then merged into one sequence. Where paths overlap, they are joined at the column that maximizes the frequency of each side's residues among the references, and a merged residue is replaced by the column majority where at least 4 paths cover it and the majority reaches 75% (-m/--majority, -mc/--majority-count). In the multi-copy workflow, no consensus is made and every coding path is kept as its own sequence.

A final step removes the reference sequences (-kr/--keep-references keeps them) and, in the multi-copy workflow, paths tagged as truncated or repeat copies and paths contained in another path (-kt/--keep-truncated keeps them). Further column, taxon and coverage filters, and a collapse of each gene copy to its best coding path (--collapse-isoforms), are available but off by default; after a column filter, sequences with fewer than 30 residues are removed (-mb/--min-aa). Last, sequences that are at least 50% ambiguous (-ka/--kick-ambiguities) and all-gap columns are removed. For the multi-copy analyses here, columns with data in fewer than 75% of sequences were removed (-lc 75), except for $Na^+/K^+$-ATPase α. Because single-copy paths are merged into one sequence per genome before this step, the removal of tagged and contained paths applies only to the multi-copy workflow.

#### 7. Iterative refinement

SAPPHYRE can rerun a multi-copy analysis against an orthoset augmented with copies recovered in the previous pass. Iteration is off by default and was not used for the results reported here. Coding paths without any pseudogene tag, stop codon or tandem repeat (a period of 4–40 residues sustained over at least 60 residues) are ranked. Gold paths have coverage of at least 0.70 and an ambiguous fraction of at most 0.025. Silver paths have coverage of at least 0.33 and an ambiguous fraction of at most 0.05. Each path is scored against the reference profile of its own gene with HMMER[4] and reassigned to another gene only if that gene's profile scores more than 10% higher, or if its own gene's profile does not find it. Paths are clustered with DIAMOND (30% identity, 70% member cover), and a gene's paths are divided into $\lceil n/200 \rceil$ groups of whole DIAMOND clusters, balanced in size. A new orthoset is built with makeref, unaligned and without the single-copy filters of Section 3. Gold paths become ordinary references, joined in each gene by up to half as many of the genome's top references, spread over the gene's groups, and groups of at most 10 paths are added to the gene's base file instead of forming genes of their own. Silver paths enter only the DIAMOND database, marked as exclusive: they compete for DIAMOND hits, but their hits are not kept and they never enter the reference alignments or BATH profiles. The pipeline is then run again from the DIAMOND stage.

#### 8. Implementation and parameters

SAPPHYRE is written in Python (3.10 or later; the runs reported here used Python 3.14.4), with computationally intensive steps in the sapphyre_tools Rust library, exposed through PyO3. Intermediate data are kept in RocksDB stores. External programs are DIAMOND v2.2.9[1], BATH v2.0[2] (bathbuild, bathsearch and bathalign) and, for iteration only, HMMER v3.4[4]. FAMSA[3] is used through pyfamsa. SAPPHYRE checks that these programs, HMMER included, are installed but does not check their versions. The per-genome single-copy runs used 32 processes and the multi-copy runs 8. Cross-genome reconstruction used 32 and the final filtering step 8 for all panels. Supplementary Methods Table 2 lists the main parameters.

Supplementary Methods Table 2 | Main parameters of the SAPPHYRE genome workflows and their defaults.

| Stage | Flag | Default | Meaning |
|---|---|---|---|
| global | -gfm/--gene-finding-mode | normal | single-copy (normal) or multi-copy (multi) workflow; exonfinder ends after alignment |
| global | -t/--table | 1 | genetic code |
| global | -ol/--overlap-length | 249 | window overlap in bp (window length 1,494 bp, fixed) |
| global | -cd/--cluster-max-distance | 200 | search space and rescue distance, in windows |
| global | --no-alt-splice | off | turns off Pass 2 of copy |

| | | | |
|---|---|---|---|
| | | | resolution, also in the grouping of the BLOSUM62 filter |
| prepare | -msl/--min-seq-length | 90 | minimum N-free stretch and window length (bp) |
| diamond | -s/--sensitivity | more | DIAMOND sensitivity (--more-sensitive) |
| diamond | -de, -he | 4, 4 | DIAMOND and hit E-value cutoffs ($10^{-4}$) |
| diamond | -top/--top | 20 | keep targets within 20% of the best score (single-copy only) |
| diamond | -tmax, -tmin, -tlimit | 10, 5, 500 | reference taxa per gene; fallback to all references below 5 sequences, or the gene is skipped if that fallback reaches 500 references (single-copy only) |
| diamond | -mo/--min-orf | 30 | minimum ORF (codons) |
| hmmsearch | --max-intron-bp, --flank-bp, --max-loci-per-gene | 50,000, 20,000, 5 | locus joining distance, flank and loci per gene (single-copy) |
| hmmsearch | -et/--evalue-threshold | 5 | E-value gate for rescued DIAMOND hits |
| reporter | -bp/--min-bp | 30 | minimum hit length (nt) |
| FlexCull | -m, -mm, -bp | 6, 2, 15 | trim window, mismatches allowed, minimum residues |
| outlier | -ck/--calibration-k | 3.0 | margin of the Theil–Sen fence, in robust standard deviations |
| outlier | -thr/--threshold | 200 | fallback fence when no calibration is available: Q3 + 2 × max(IQR, 0.02) of reference-pair distances |
| outlier | -rpc/--rescue-passing-cluster | 0.4 | coverage at which a group restores its failing members |
| outlier | -fb/--force-blosum | off | runs the BLOSUM62 filter in the multi-copy workflow |
| outlier | -ec/--resolve-consensus | 0.75 | consensus threshold for overlap resolution |
| outlier | -cor/--cluster-overlap-requirement | 0.5 | overlap for the cluster-consensus filter |
| merge | -cmc/--cluster-min-coverage | 0.5 | coverage floor for coding paths |
| merge | -ct/--consensus-threshold | 0.75 | consensus majority |
| reconcile | -m, -mc | 0.75, 4 | majority rule in the single-copy cross-genome merge |
| finalize | -ka/--kick-ambiguities | 0.5 | remove sequences at least 50% ambiguous |
| finalize | -kt/--keep-truncated | off | keep truncated, repeat-copy and contained paths |
| auto | -iter/--iterate | 0 | number of pipeline |

| | | | |
|---|---|---|---|
| | | | passes, each after the first preceded by an iteration step; 0 or 1 runs a single pass (multi-copy only) |

#### 9. Analysis methods

This section gives in full the analysis methods summarized in the Methods of the main text.

##### 9.1 Comparison with Carbon-A

Carbon-A predictions (annotations, proteins and coding sequences) were downloaded from the Carbon Annotation Database[15] on 22–27 October 2026 for *Folsomia candida* (GCA_002217175.1), 64 RefSeq benchmark genomes and 216 beetle genomes; the metadata record post-processing revision 6ffa159 and the probability model GENERanno-eukaryote-1.2b-cds-annotator-preview. Benchmark: Carbon-A contig names were mapped to RefSeq scaffold names by unique sequence length, and in each of 64 genomes RefSeq's copy of each OrthoDB single-copy ortholog was identified by DIAMOND[1] against the arthropoda_odb12 proteins. SAPPHYRE and Carbon-A models overlapping it on the same strand were scored with the same code, as precision (exact exons or splice sites over those predicted), recall (over RefSeq, a missed gene counting as missed exons) and F1. A gene was split when two or more models overlapped it, and it was fused when its best model also overlapped another RefSeq gene's coding sequence on the same strand. Genomes were grouped by the first release year of their RefSeq annotations: three were first released in 2026 and 61 earlier. Carbon-A's training snapshot excluded genomes added to RefSeq from 2026 onward[15], so the three sets first released in 2026 are independent of its training data. For each SAPPHYRE gene copy of the beetle odorant and gustatory receptor and P450 runs, we identified Carbon-A models overlapping its coding exons on the same strand. A copy was found when a Carbon-A model overlapped it, and designated as identical when both shared the same coding exons, or inside a chimera when that model also overlapped another SAPPHYRE copy; a module was present when every one of its exons was a Carbon-A coding exon. For Fig. 2b, a module comprised the exons of an alternative coding path that its base coding path lacks, and a locus with modules contained at least two mutually exclusive modules. Exons whose ends differed by at most 3 nt were counted as the same exon when modules were defined. Rows tagged as repeat copy or truncated were excluded from both denominators. Module recovery was calculated over modules, with a module counting as present only when all its exons are exact in one Carbon-A model, and the joining of mutually exclusive modules into one Carbon-A model over loci with modules, separately for each family. Carbon-A models overlapping no SAPPHYRE copy were classed by DIAMOND blastp against the reference panels. For *Folsomia Dscam1*, modules were defined by the base-path exons they replace and scored as present when every exon of the module matched a Carbon-A coding segment exactly at both ends, or in part when every exon overlapped one by at least half its length.

##### 9.2 Mutually exclusive coding architecture census

Loci with modules were counted from the merged cluster tables of each run. A locus with modules is a gene copy with at least one intact alternative coding path; paths tagged pseudogenic, truncated, repeat copy, or low coverage are not intact and were not counted.

Its position class is the isoform type of its modules (first, internal or last module), mixed when they fall in more than one position class, and it is asymmetric when its intact modules differ in exon number, counting as introns only gaps of at least 40 nt between exons (shorter gaps were merged; 50 nt in a sensitivity test) and only loci that SAPPHYRE's own flag also marks. That flag, which also counts pseudogenic paths and does not test gap length, marks 29.3% of gustatory receptor, 18.1% of Dscam-family, 10.0% of arthropod and 14.3% of vertebrate conserved single-copy ortholog loci and 4.5% of $Na^+/K^+$-ATPase α loci. Requiring GT or GC…AG splice sites in addition was not used: most gaps that failed it were introns of 1–3 kb with one misplaced splice site. Of the 9,192 conserved single-copy ortholog copies whose only lesion was a frameshift, in the 204 genomes with RefSeq annotations, 5,776 (63%; 66% in arthropods, 62% in vertebrates) lay on RefSeq models whose protein RefSeq had modified within the copy to remove the lesion, and 1,208 (13%) on RefSeq pseudogenes. Leaving out these paths makes the asymmetric shares conservative. Rates are loci with modules over gene copies. Dscam-family copies were compared with DIAMOND[1] blastp (--more-sensitive) against the *D. melanogaster* Dscam1–4 proteins, the chelicerate LDscam, mDscam and sDscam reference proteins, and 23 other *D. melanogaster* immunoglobulin and fibronectin type III proteins (RefSeq, longest isoform). Copies whose best match was not a Dscam (632) and copies assigned to sDscam or mDscam outside chelicerates (a further 515) were excluded, 1,147 copies in all. Two myriapod copies assigned to mDscam were kept as Dscams because both are at least 1,000 amino acids long and match a Dscam best at 30% identity or more (*Scolopendra cretica*, 1,149 amino acids; *Choneiulus palmatus*, 1,070 amino acids). None of the 632 carries any of the three Dscam-specific Pfam[16] domains (Ig_Dscam_N, FN3_DSCAM-DSCAML_C and Dscam_C; HMMER[4] hmmscan with gathering thresholds), against 286 of 400 randomly chosen retained copies. An array of alternative first modules is a locus with at least two intact modules, all of them first modules; its modules are the distinct exon sets outside the exons shared by all intact coding paths, and its span runs from the first to the last module. For the 191-module *Tachinus rufipes* array, the array and 200 kb on either side were scanned in six frames with a profile of the 40 C-terminal residues, including the TY.....Q motif, from 259 reference gustatory receptors, and hits were compared with the highest score in shuffled sequence (Extended Data Fig. 9). For Fig. 3c, modules of the arthropoda_odb12 runs were counted per gene family across 306 genomes, and genomes were grouped into 13 lineages. Families were named from their best DIAMOND hit among *D. melanogaster* RefSeq proteins, or among *A. mellifera* proteins for the one family without a *D. melanogaster* member (TMEM268). Modules were placed on the orthoset protein alignment through each run's reference sequences; modules of a gene copy overlapping by at least half of the shorter interval occupy one position, and positions overlapping by the same measure were joined transitively across genomes. Each family's largest joined position is shown, with a further row for any other position in at least 10 genomes. A module was counted as annotated when at least 80% of each of its exons lay in coding sequence of the RefSeq gene carrying the copy's shared exons, so that exon ends differing by a few nucleotides (14% of annotated module exons) did not count against it; a position was supported in a RefSeq-annotated genome when at least two of its modules in one gene copy were annotated, and these were in separate transcripts when each occurred in a RefSeq transcript without the other. Genomes whose arthropoda_odb12 or vertebrata_odb12 copies were more than 20% pseudogenic were excluded from every analysis (two arthropod genomes). Counts by gene set, lineage, genome and locus, and the

Fig. 3c positions, are given in Supplementary Table 3 (arthropods) and Supplementary Table 2 (vertebrates).

Putative tandem-copy artifacts were removed: an alternative coding path whose module residues were at least 99% identical to those of another intact path at the same alignment positions, over at least 80% of the module, was not counted, and a locus needed at least two intact paths after this removal. The filter removed 3,507 alternatives in the arthropod single-copy orthologs (7,434 loci before, 5,639 after) and 1,455 in the vertebrate ones (6,567 and 5,656). Most removed paths (79% across all gene sets) are ones SAPPHYRE itself marks as redundant because they add no residue to another path of the locus; SAPPHYRE drops these from its final alignments but keeps them, marked, in the per-genome tables used for this census. Where all exons of a removed path and of its partner were exact RefSeq coding exons (287 paths), 76 lay in separate RefSeq genes and 38 were used together in one RefSeq transcript, so were not alternatives; 4 lay in the same RefSeq gene without being used exclusively; 169 were mutually exclusive in RefSeq, 71 of them with identical coding sequence that reads cannot separate and 98 with differing coding sequence, the likely false positives of the filter. Removing only paths whose coding sequence is identical instead gives 6,207 arthropod and 5,863 vertebrate loci with modules, 9.4% and 13.9% of them asymmetric (9.8% and 14.1% with the filter), so the filter errs toward undercounting.

To test whether neighboring paralogs inflate the asymmetry frequencies, loci were recounted under three stricter criteria: the tandem-copy filter at 95% instead of 99% identity; exclusion of any locus from which the filter had removed a coding path; and exclusion of loci spanning more than three times the median span of the same gene's copies without modules. With all three applied, asymmetric loci are 10.0% of arthropod single-copy ortholog loci with modules (283 of 2,842; 9.8% before), 14.8% of vertebrate ones (679 of 4,584; 14.1%), 16.9% of beetle gustatory receptor loci (656 of 3,886; 19.6%) and 13.9% of Dscam-family loci (151 of 1,087; 13.8%).

#### 9.3 Clustered protocadherin analysis

Protocadherin loci were taken from the clustered protocadherin runs of 122 vertebrate genomes. A clustered region is a chain of loci on one scaffold separated by gaps of at most 200 kb that holds an α, γ, ν or μ array or at least five intact units; loci outside such regions were excluded. Subclusters are SAPPHYRE's reference groups (α, β, γ, δ, ε, ν and μ). A unit is one module of an array, or a locus without modules; its variable exon is its longest exon. Lineage values are medians over genomes. The three cyclostome genomes, which lack the cluster[17], were excluded, leaving 119 genomes. Analyses of conservation and constraint (δ-like motif and profile scores, conversion windows, the promoter element, recent duplicates and disabled exons) left out the genomes descended from a whole-cluster duplication (34 genomes: all teleosts, the sturgeon, the paddlefish and *Xenopus laevis*) and the γ exons of four frogs with two γ arrays, because duplicated copies may no longer be under the same constraint; the subcluster census, the exon tree and the orthology groups used all 119 genomes. With all genomes included, the results were the same: αC2 carried the motif in 141 of 141 exons and scored best against δ in 134; it carried the promoter block more often than other α exons (19 of 141 against 8 of 722), and its weaker copies were more δ-like than those of other γ exons in the same genomes (44 genomes, $P = 5 \times 10^{-8}$); no conserved-exon window exceeded the threshold (0 of 7,336, against 2.15% of windows in other variable exons); no disabled exon lay beyond the anchor (0 of 471, against 22 expected); recent pairs were neighbors in 41% of cases, against 6%; and 59% of arrays carried a disabled module beside intact ones.

Variable exons were ranked by distance from the constant exons of their array. EC1–EC3 sequences of all variable exons from the 119 genomes, with labeled references and 16 non-clustered outgroups (PCDH8, PCDH10, PCDH17, PCDH18 and PCDH19 of human, chicken and elephant shark, and a zebra finch PCDH10), were aligned with FAMSA, and a tree was inferred with VeryFastTree (LG+Γ)[18]. A 1,113-sequence subset (all exons of the 13 arrays in six species pairs: the 11 window-test arrays and the two teleost arrays, with the complete clusters of these species (adding their β and δ genes) and of the coelacanth, the earliest-branching lineage with β genes; the elephant shark and sawfish clusters, labeled references and outgroups) was also analyzed with IQ-TREE (LG+F+G4, 1,000 ultrafast bootstraps)[19]; on that alignment VeryFastTree gave the same conserved or non-conserved call for 784 of 798 exons, and the remaining 14 fell in groups that both trees recovered but that VeryFastTree supported below the cutoff. An exon was classed as conserved when an ancestral clade with SH-like support of at least 0.95 held at most two exons per cluster copy and spanned at least three of five bony vertebrate lineages (mammals, birds, squamates, teleosts, bichirs) or all three cartilaginous lineages (chimaeras, sharks, rays); the rest were non-conserved. Counting per cluster copy keeps whole-cluster duplications (teleosts, sturgeon, paddlefish, salmon, *Xenopus laevis*) from disqualifying an exon, and the calls were unchanged when the tree was rooted on single outgroup genes. Exons whose EC1–EC3 region was shorter than 200 residues or that carried more than one stop codon were excluded.

All variable exons of 11 arrays in five species pairs (the teleost pair was left out with the duplicated-cluster genomes) were aligned with FAMSA, and exons with a reciprocal-best ortholog were compared in 30-column windows with paralogs one rank away (neighboring) and with paralogs at least five ranks away; a hit is a window in which the paralog is at least 0.10 more identical than the ortholog. The same windows compared clustered exons with the non-clustered δ-protocadherins (PCDH1, 7, 8, 9, 10, 11, 17, 18, 19 and 20) of the same species pairs, taken from their RefSeq annotations (longest isoform), with the other species' genes as a control. Similarity to δ was measured as the best-scoring reference family of each exon and, in genomes that retain δ, as EC1–EC3 identity to the δ exon compared with identity to the other exons of the same array.

The δ form of the promoter block was called when the best match, in the 2 kb upstream of the exon, to the 28 bp block of the *Scyliorhinus torazame* δ1 exon had at most eight mismatches and fewer than the best match to the array form of the block; no shuffled upstream sequence came within eight mismatches of either form. The 13-bp motif was called when a window starting 27–30 bp before the block's CGCT box was at most three mismatches from GTGCAGTTATTGG (0.06% of shuffled windows); an exon carried the motif when any of its equally best windows did. Weaker copies were taken as the best match 100–450 bp upstream of the coding start, and αC2 was compared with the other variable exons of the same genome by a Wilcoxon signed-rank test. The coding start was the first ATG after the nearest in-frame stop codon upstream of the exon; exons with no such ATG (10 other α exons) were left out of this comparison. αC2 orthologs were all genome exons in the clade of the αC2 reference proteins (SH-like support 100), including exons of α arrays that SAPPHYRE had not joined to their constant exons; αC1, γC5 and γC3 were identified by their orthology groups in each lineage rather than by a fixed position.

The cytoplasmic motif Y[CY]Y[KR] was searched in the last 90 residues of each variable exon's translation and in eight full-length δ reference proteins, where its position was measured from the end of the transmembrane segment (the best 19-residue Kyte–Doolittle window). In the all-vertebrate tree, an array exon was counted as recently duplicated when its parent clade held exons of its own genome only. Upstream regions of 2 kb were searched for shared k-mers against shuffled sequence; the consensus letters of Extended Data Fig. 7a were taken from each exon's best match at the element's position, extended 30 bp 5′, with lineages weighted equally. The CGCT-box core shared by the cartilaginous and bony elements (GTGTCGCTG or GTCGCTGT, either strand) was counted in the 600 bp upstream of each variable exon, and the CGCT box alone as TCGCTG in the orientation of the promoter.

##### 9.4 Array anchoring tests

Beetle odorant and gustatory receptor arrays were paired with orthologous arrays in related beetles (1,167 pairs from 28 beetle families; 573 arrays with 7,937 intact and 551 degraded modules). Module proteins were compared by global alignment with free end gaps (BLOSUM62, gap opening −10, extension −1). Identity was the share of identical residues among at least 30 aligned pairs. A module was a conserved ortholog when it and a module of the partner array were mutual best cross-species matches and closer to each other than either was to its best paralog in its own array. An array's anchor was an end module, next to the shared exons or at the far end, that was a conserved ortholog of an end module of the partner array. The anchor end was the end supported by most of the array's pairs. Arrays with tied ends were left out (291 anchored arrays, 79 ambiguous). Recent duplicates were mutual best paralogs within an array at least 80% identical. Their adjacency was compared with that of random pairs of modules in the same arrays. The share of anchors in such pairs was compared with that of interior modules that were also conserved orthologs, which pass the same orthology test (one-sided Fisher's exact test). Degraded modules (frameshift or premature stop codon) were counted beyond the anchor, between it and its end of the array, and beyond the opposite end, against $1/(n + 1)$ per end for an array of $n$ intact modules.

In clustered protocadherins, recent pairs were within-genome sister exons in the same array in the EC1–EC3 tree. Degraded exons were the frameshift and premature-stop calls in the arrays of Extended Data Fig. 2e with at least three intact exons (147 arrays in 83 genomes). The anchor was placed at the constant-exon end in α and γ arrays and at the far end in ν arrays. Same-end matches were also counted per array, because an array enters several pairs. In anchored arrays, the module at the other end was a conserved ortholog less often than the array's interior modules in 177 of 274 arrays. When each array's anchored end was taken from all its comparisons, the two arrays of an orthologous pair were anchored at different ends in 164 of the 647 pairs in which both were anchored. These pairs were syntenic as often as the rest (BLAST of 50 kb beyond each array end: 80–88%, against 81%), none had an assembly gap at an array end, and their share rose with the size of the larger array, from 17% (up to 12 modules) to 32% (26 or more).

Pairing substrate between neighboring modules was measured as the longest identical stretch shared by the two module spans and by their 300-bp flanks, in genomic regions retrieved from NCBI. In triplets of orthologous arrays, with the two most similar as sisters and the third as outgroup, modules beyond a conserved end module in one sister but absent from the other sister and the outgroup were mostly older than the sisters' split; at most 4 array ends gained a younger module, against 8 that lost all modules beyond the conserved end. The expected number of degraded modules beyond the anchor was also computed with each interval between intact modules weighted by its length (13.8–15.1, against 16.4 by position); in the 150 arrays whose anchor call was unanimous and that were in no discordant pair, 3 degraded modules lay beyond the anchor, against 8.0 expected ($P = 0.069$). In clustered protocadherins, each exon with paralog windows was scored for the share of its windows above the threshold and for whether the tree placed it as a recent duplicate.

To count array origins, one genome per beetle family (the genome with the most intact gustatory receptor copies; 56 families) contributed all its intact gustatory receptor copies. The C-terminal 220 residues of each copy were aligned with FAMSA[3], columns with at least 98% gaps were removed, and a tree was inferred with VeryFastTree[18] (LG + $\Gamma$). Array presence (at least two alternative first modules) was mapped onto the midpoint-rooted tree by Sankoff parsimony with a single-gene root and a gain cost of one to three times the loss cost.

*Dscam1* exon 4, 6 and 9 arrays and chelicerate sDscam 5′ arrays were taken from the *Dscam-family runs of the 306 arthropod genomes*. *Dscam1* module proteins were translated from the genome in the reading frame of their coding path. Each *Dscam1* array was paired with the arrays of the three genomes of the same order whose modules matched it most closely (median best module identity), and sDscam arrays were paired within orders by reciprocal best match of their shared C-terminal protein (at least 70% identity). The tests were those used for beetle arrays, with at least 20 aligned residues for *Dscam1* identities. For the edge control, the module at the unanchored end of each array anchored at one end was compared with the array's interior modules, counting per array whether it was a conserved ortholog more or less often than they were (sign test).

### Supplementary Notes

#### Supplementary Note 1 | Pseudogenic copies

Gene families carried more pseudogenic copies than the single-copy orthologs of the same genome in 91% of arthropod genomes for P450s and in 64% of vertebrate genomes for clustered protocadherins (Extended Data Fig. 2a,b). Where RefSeq had modified a protein relative to the genome to remove a frameshift or premature stop codon, the corrected site lay within the exons of the corresponding SAPPHYRE pseudogenic copy in 96% of cases (Extended Data Fig. 2c).

#### Supplementary Note 2 | Accuracy at gene termini

In the 80 arthropod genomes excluded from parameter tuning, most mismatched terminal exons arose because the terminal exon was not recovered, so the model ended at an internal exon (66% of mismatched first and 62% of mismatched last exons). This reflects the loss of sensitivity of profile alignment, in which genome sequence is aligned to a statistical model of the protein family, near the ends of the model. Terminal exons are also shorter and more variable in length than internal exons (median 136 versus 167 bp; coefficient of variation 1.45 versus 1.16). Where the splice-site end of a terminal exon matched RefSeq but the other end did not, fewer than 0.5% of these ends (22 of 10,516) corresponded to the start or stop of another RefSeq transcript.

#### Supplementary Note 3 | Conserved protocadherin exons and arrays not joined automatically

All 14 exons classified differently by the IQ-TREE analysis were conserved in that analysis and non-conserved in VeryFastTree.

In the exon tree, 845 of the 846 β exons formed one group (SH-like support 0.97) nested among γ exons (0.98); in the IQ-TREE analysis, all 93 β exons, including the coelacanth's, formed one group (ultrafast bootstrap 99) nested among γ exons (100). The ε exons other than ε1 formed one group in both trees, beside different exons in each, so their position was not resolved.

Three of the 141 αC2 orthologs lay in α arrays that SAPPHYRE had not joined to their constant exons (axolotl, gecko and one paddlefish cluster copy) and were identified through the tree. In the other two bony vertebrate genomes the exon was not in the tree: the lungfish α array was not joined to its constant exons, although its exon at this position is closer to αC2 than to δ (65% versus at most 57% identity), and the swift exon is truncated.

#### Supplementary Note 4 | Excess paralog similarity by lineage and domain

In the white shark, excess paralog similarity in non-conserved exons reached 1.7% of windows in the ε array and 1.8% in the ν array, although no gene conversion was detected in the elephant shark cluster[20]. In bony vertebrates, excess paralog similarity was highest in the fourth to sixth extracellular cadherin (EC) repeats (1.1–2.4% of windows, against at most 0.7% in EC1–EC3), in line with the concentration of gene conversion in the later cadherin repeats[21]. In the shark arrays it was spread across EC3–EC6 (1.4–2.4%). Extended Data Fig. 6 pools the eight bony and three shark arrays. No such similarity linked clustered exons with the non-clustered δ-protocadherins (PCDH1, 7–11 and 17–20) of the same genomes, in either direction (Supplementary Methods Section 9.3). Both the window test and the tree classification indicate that conserved exons lack the homogenization among paralogs that is seen among non-conserved exons and is compatible with gene conversion.

#### Supplementary Note 5 | Promoter element counts

The CGCT box was searched for as the sequence the two forms of the element share (GTGTCGCTG or GTCGCTGT, on either strand), in the 600 bp upstream of each exon used in the main text and, for comparison, in the 400 bp upstream. As in the main text, genomes descended from a whole-cluster duplication were left out. In bony vertebrates the box lay within 400 bp upstream of 10 of 74 αC2 orthologs. In the nine cartilaginous fishes, 35 of the 244 ν exons other than ν1 (14%) carried it in either window. In mammals, the box preceded 4 of 35 αC2 orthologs within 600 bp but none within 400 bp, 1 of 35 γC3 orthologs, and none of the 28 αC1 and 35 γC5 orthologs. The shorter motif TCGCTG, read in the orientation of the promoter, preceded 15 of 28 αC1 but none of the 35 αC2 orthologs within 400 bp (16 and 14 within 600 bp), and 3 of 35 γC3 and 1 of 35 γC5 orthologs in either window. The 13-bp motif preceded 116 of 214 other ε, 48 of 53 μ, 17 of 17 conserved μ and 30 of 239 other ν exons, 58 of 373 other γ and 55 of 62 γC3 exons (birds 17 of 18, mammals 35 of 35), and none of the δ1, ε1 and ν1 exons (9 each), 38 δ-gene, 74 αC2, 56 αC1, 63 γC5 and 429 other α exons. Conserved μ exons were scanned at each exon's best block in the 2 kb upstream, because one of the 17 has no called start codon and the window of another misses its element. No γC3 exon came within eight mismatches of either form over all 28 bp (0 of 63); 20 of the 62 with a called start codon came within eight on the 24 shared positions, all with letters matching neither form at positions 8 and 9 of the block. The 10 bp before the CGCT box (at most two mismatches from CTCTTTGTGT) preceded 155 of 214 other ε and 52 of 53 other μ exons. Along the ν arrays, among exons with a called start codon, the whole 28-bp block lay 100–450 bp before the coding start of 39 of 43 of the first five ν exons in each cluster, 35 of 44 of the sixth to tenth, 66 of 81 of the eleventh to twentieth and 54 of 71 beyond, and the 10 bp before the CGCT box preceded 25, 8, 2 and 0 of them. In each of the nine genomes the block preceded ε, μ and ν exons, including ν exons beyond the tenth: 18 of 24 to 15 of 15 ε exons, 4 of 5 to 10 of 10 μ exons, 6 of 15 ν exons in Callorhinchus and 18 of 27 to 32 of 34 in the others, and 2 of 5 (Callorhinchus) to 20 of 21 (Pristis) ν exons beyond the tenth.

Blocks recognizable before αC2 and γC5 orthologs occurred mostly in reptiles, amphibians and birds (13 of 17 and 7 of 7). The two forms are defined from cartilaginous sequences. Scored instead against each genome's own δ-gene block (18 genomes with a recognizable block), αC2 promoters were no closer than shuffled sequence (3 of 18 within eight mismatches), as expected when two independently diverged sequences are compared; a majority consensus of bony δ blocks matched GC-rich sequence unrelated to the element in mammals. The δ form also occurred before 3 of 9 δ1 exons of cartilaginous fishes and before only one of nine ν1 exons. The cytoplasmic motif Y[CY]Y[KR] lies about 65 residues after the transmembrane segment, in the region encoded by the variable exon.

#### Supplementary Note 6 | The *Tachinus rufipes* gustatory receptor array

In the 191-module gustatory receptor array of *Tachinus rufipes*, all 191 modules end at a splice donor and join the same C-terminal exon; a six-frame search for the gustatory receptor C-terminal motif found no hit within the array approaching the scores of terminal exons (two weak hits, −11.0 and −9.3, against 28–64 for terminal exons and a shuffled maximum of −14.9), but found a terminal exon for each of the separate gustatory receptor genes on either side (Extended Data Fig. 9).

### Supplementary Tables

**Supplementary Table 1 |** RNA support for multi-exon *Dscam1* modules, for the $Na^+/K^+$-ATPase α site A pair and for beetle gustatory receptor arrays. Sheets: Multi-exon modules, the 66 multi-exon modules counted in the text (Fig. 4a), with the runs examined, uniquely mapped and multimapping short reads on each internal intron, long reads on each internal intron, uniquely mapped reads at the module's entry and exit, and the support call, followed by three examined modules that were excluded (one false split and two copies of constant exons); Runs (other species), the RNA-seq and long-read runs used outside *Folsomia candida*; Criteria; Site A (RefSeq), the RefSeq $Na^+/K^+$-ATPase α protein isoforms of the 12 RefSeq-annotated genomes with the site A pair (10 with a RefSeq model of the gene; none was found for *Macrobrachium nipponense* or *Penaeus chinensis*), the module each isoform carries, and the RNA-seq samples and long reads that RefSeq cites as support; Folsomia modules, the 44 modules at the four variable positions of *Folsomia candida*, with their coding exons, whether every exon is in a RefSeq transcript, unique and strict short-read counts at the entry, internal and exit junctions, runs with reads on every junction, Nanopore reads carrying the full path, and the support call; Folsomia junctions, every splice junction of these modules with intron coordinates, motif, unique and multimapping reads, anchor lengths and Nanopore reads; Folsomia runs, the 37 sequencing runs with BioProject, platform, sample and mapping statistics; Folsomia criteria, genome, locus, aligners and the support rules; Beetle GR modules, every module of the *Tribolium castaneum* TcasGr214 and *Pygoluciola qingyu* gustatory receptor arrays, with its coding exons, the intron to the first shared exon, uniquely mapped and multimapping short reads joining it to the shared exons, full-length long reads and the support call, also under the stricter short-read rule used for *Folsomia candida*; Beetle GR runs, the runs examined (the support rules are in Criteria). File: SAPPHYRE_Supplementary_Table_1_RNA_support_2026-12-03_draft80.xlsx.

**Supplementary Table 2 |** Candidate modules in 122 vertebrate genomes (vertebrata_odb12 single-copy orthologs). Sheets: Summary, the gene sets compared (with the arthropod rows for reference); Lineages; Genomes, with each genome's use in the clustered protocadherin analyses and its assembly and specimen data (NCBI); Loci, the 5,656 loci with candidate modules, with position class, asymmetry, modules, and exons and residues per module; Recurrent families, ortholog groups with modules in at least 30 genomes, placed against RefSeq; Criteria, data, definitions and filters. File: SAPPHYRE_Supplementary_Table_2_Vertebrates_2026-12-03_draft82.xlsx.

**Supplementary Table 3 |** Candidate modules in 306 arthropod genomes. Sheets: Summary, the arthropod gene sets of Fig. 3a (P450s, Dscam family, $Na^+/K^+$-ATPase α and arthropoda_odb12 single-copy orthologs; the beetle gene sets are in Supplementary Table 4); Lineages, the lineages of Fig. 3c; Genomes, with each genome's use in the *Dscam1*, $Na^+/K^+$-ATPase α and RefSeq benchmark analyses and its assembly and specimen data (NCBI); Other genomes, the two genomes excluded for pseudogenic copies and *Sinentomon* sp. (Fig. 5 only); Loci, the 5,639 single-copy ortholog loci with candidate modules, with position class, asymmetry and modules; Conserved families, the families of Fig. 3c with their dominant protein position and RefSeq support; Criteria. File: SAPPHYRE_Supplementary_Table_3_Arthropods_2026-12-03_draft82.xlsx.

**Supplementary Table 4 |** Candidate modules in 450 beetle genomes. Sheets: Summary, the beetle gene sets of Fig. 3a (odorant receptors, gustatory receptors and P450s); Families, the beetle families; Genomes, per-genome counts with each genome's Carbon-A annotation, use in the gustatory receptor origin tree and the RefSeq benchmark, and assembly and specimen data (NCBI); Loci, the 11,954 loci with candidate modules, with position class, asymmetry and modules; Criteria. File: SAPPHYRE_Supplementary_Table_4_Beetles_2026-12-03_draft82.xlsx.

**Supplementary Table 5 |** Genome sets of the $Na^+/K^+$-ATPase α analyses.

| | **Module census (Fig. 3a; Supplementary Table 3)** | **Site analysis (Figs 1c and 5)** |
| --- | --- | --- |
| Arthropod genomes sampled | 308 | 308 |
| Excluded for pseudogenic arthropoda_odb12 copies (GCA_013387185.1, GCA_027921565.2) | −2 | −2 |
| Arthropod set | 306 | 306 |
| *Campodea plusiochaeta* (GCA_034698565.1) | Counted (one copy) | Not scored: no gene model at coverage of at least 0.85 |
| *Tethysbaena scabra* (GCA_964277195.1) | No ATPase rows: only copy pseudogenic | Scored (copy frameshifted outside the site B exons) |
| *Sinentomon* sp. (GCA_030068105.1; not among the 308) | Not included | Added, assessed by hand |
| **Genomes with $Na^+/K^+$-ATPase α data** | **305** | **305 scored (282 with the site B array); 306 in Fig. 5** |
